# Comparative transcriptomics in *Aeschynomene* legumes suggests a distinct rhizobial infection underlying Nod-independent symbiosis

**DOI:** 10.64898/2026.12.03.771091

**Authors:** Natasha Horta Araújo, Martin Racoupeau, Hanae Chouali, Colin Pellerin-Lefebvre, David Landry, Matheus E. Bianconi, Marjorie Pervent, Nico Nouwen, Nathalie Vialaneix, Lisa Frances, Laura Agert, Alexandre Ganne, Johan Quilbé, Mickaël Bourge, Maëlle Rios, Céline Lopez-Roques, Carole Iampietro, Sophie Valière, Faustin F. Manantsoa, Karine Madiona, Julie Cullimore, Frédéric Gressent, Claire Hoede, Jean Keller, Fernanda de Carvalho-Niebel, Benoit Lefebvre, Christophe Klopp, Jean-François Arrighi

## Abstract

Among legumes, *Aeschynomene* species are original in their ability to develop a nitrogen fixing symbiosis independently or not of rhizobial Nod factors and infection threads. These species are infected by rhizobia at lateral root bases enriched in bulbous or long and thin axillary root hairs. However, the modalities and specificities of these rhizobial infection modes remain elusive. Here, we present a *de novo* chromosome-scale genome assembly for *Aeschynomene patula*, which exhibits Nod-dependent symbiosis, and a genome re-assembly of *A. evenia*, which uses a Nod-independent symbiosis. Through comparative transcriptomics, we provide evidence that several symbiotic genes display higher constitutive expression in the root of *A. evenia* than in those of *A. patula*. In *A. evenia*, it is likely that these genes are part of a regulatory network linking their expression to the presence of bulbous axillary root hairs and the transcription factors NSP2 and NIN. Among them, we identify two receptor genes, *RINRK2* and *SYMRKL2*, which contribute to rhizobial infection and are highly expressed in bulbous axillary root hairs of *A. evenia*, but not in the long and thin ones of *A. patula*. Together, our data suggest the existence of a distinct infection mechanism in *A. evenia* and provide a foundation to uncover a potentially new rhizobial infection pathway in legumes.

**One-sentence summary:** The comparative analysis of two *Aeschymonene* species endowed with contrasted symbiotic properties sheds light on how rhizobial infection may have adapted to facilitate the Nod-independent symbiosis

## Introduction

The interaction between soil-borne rhizobia and legumes leads to the formation of a symbiotic root organ, the nodule, in which bacteria are accommodated inside to fix nitrogen. This symbiosis is initiated in many legume species by the recognition of rhizobial lipo-chito-oligosaccharides, called Nod factors, by the host plants. In the legumes *Medicago truncatula* and *Lotus japonicus*, rhizobia induce the formation of transcellular infection threads at the root hair level, guiding the bacteria inside towards the nodule primordium that forms in the root inner tissues (de Carvalho Niebel et al., 2024; Gao et al. 2024). Genetic studies in these model legumes have led to the identification of a Nod signalling pathway extending from the cell surface Nod factor receptors, MtNFP/LjNFR5 and MtLYK3/LjNFR1, to a nuclear regulatory and transcriptional network involving MtDMI1/LjPOLLUX, LjCASTOR, MtDMI3/LjCCaMK, MtIPD3/LjCYCLOPS, ERN1, ERN2, NSP1, NSP2, and NIN (Roy et al. 2020; Yang et al. 2022; Chakraborty et al., 2022). The latter network has been shown to control the expression of several genes involved in root nodule symbiosis (Cerri et al. 2012; Liu et al. 2019; Li et al. 2022; Guillory et al. 2024; Gao et al. 2026).

Several species of the legume genus *Aeschynomene* deviate from this schema in that they are nodulated by photosynthetic *Bradyrhizobium* strains that lack the canonical *nod* genes (nodulation genes) necessary for Nod factor synthesis (Giraud et al. 2007). While the nature of the putative non-Nod signals produced by photosynthetic bradyrhizobia remains elusive, a forward genetic approach conducted on *Aeschynomene evenia* has resulted in the identification of several components of the Nod signalling pathway that act downstream of the Nod factor receptors in legumes, such as AePOLLUX, AeCCaMK, AeCYCLOPS, AeNSP2 and AeNIN (Quilbé et al. 2021a; Quilbé et al. 2022a). The absence of nodulation mutants for the Nod factor receptors has led to the hypothesis that the Nod-independent pathway could rely on other types of receptor proteins. The mutant-based identification of AeCRK and AeRLCK2, a cysteine-rich receptor-like kinase and a receptor-like cytoplasmic kinase, respectively, as key for *A. evenia* symbiosis are in line with this hypothesis (Quilbé et al. 2021a; Quilbé et al. 2022a; Horta Araújo et al. 2025). AeCRK and AeRLCK2 have been shown to interact with each other, and they have no direct counterparts in model legumes

In *A. evenia*, the symbiotic process does not involve any infection thread formation. Instead, in this species, rhizobial infection is exclusively initiated at the lateral root base (LRB) from which nodules subsequently emerge (Arrighi et al. 2012). This process is known as LRB nodulation, the standard mechanism for symbiotic engagement in Dalbergioid legumes, which includes peanut (*Arachis hypogaea*) and *Aeschynomene* species (Quilbé et al. 2022b; Horta Araújo et al. 2024). LRBs are frequently surrounded by crowns of axillary root hairs. These axillary root hairs are distinct from root hairs and intimately linked to LRB nodulation but their ontogeny and role in symbiosis are not yet well understood. The absence of both axillary root hairs and nodules under high nitrogen conditions but also in *nsp2* mutants indicated a potential link between axillary root hairs and symbiosis in *A. evenia* (Quilbé et al. 2022a). This finding is consistent with the identification of natural sequence variations that compromise *NSP2* functions in peanut lines, resulting in defects in both nodulation and axillary root hair formation (Peng et al. 2018; Peng et al. 2021).

Investigation of *AhNIN* and *AhNGH* (Nodule enhanced Glycosyl Hydrolase) expression patterns in peanut revealed that these two genes are expressed in the LRB cortex but not in axillary root hairs, questioning the role of these structures in nodulation (Bhattacharjee et al. 2022). Interestingly, peanut axillary root hairs are morphologically very similar to those of *Aeschynomene afraspera*. In this species, which establishes a Nod-dependent symbiosis, these axillary root hairs are elongated and thin, and do not attract bradyrhizobia (Bonaldi et al. 2011). In contrast, the axillary root hairs of *A. indica*, which uses a Nod-independent symbiosis process, are bulbous in shape and their surface is covered by a thick mucilage that is heavily colonised by bradyrhizobia prior to root infection (Bonaldi et al. 2011). Due to its genetic tractability, *Aeschynomene patula* has been proposed for comparative studies of Nod-dependent and Nod-independent symbioses alongside *A. evenia* (Arrighi et al. 2012; Brottier et al. 2018). As with *A. indica* and *A. afraspera*, these two species exhibit contrasting axillary root hair features. These findings suggest a link between morphological axillary root hair types and Nod factor-dependent or -independent modes of *Bradyrhizobium* infection. A crucial open question is how *A. evenia* facilitates bradyrhizobial infection in the absence of Nod factors and what role bulbous axillary root hairs play in the infection process, compared to the thin, elongated ones found on *A. patula*.

To address this question, we generated a high-quality *de novo* genome assembly for *A. patula* and an improved version for *A. evenia*, inventoring their symbiotic gene content. Next, we compared their nodulation kinetics using microscopy and transcriptomics, correlating specific symbiotic features with distinctive transcriptomic responses. To clarify the roles of NSP2 and NIN in axillary root hair formation and rhizobial infection in *A. evenia*, we also transcriptionally profiled *nsp2* and *nin* mutants. This resulted in a model of the gene regulatory network that governs these processes. We evidenced the symbiotic role for two receptor genes predicted in this network, *RINRK2* and *SYMRKL2*, in *A. evenia*, and compared their expression patterns with those in *A. patula*. Finally, we propose a model where an infection pathway, involving *RINRK2* and *SYMRKL2*, occurs specifically in *A. evenia* axillary root hairs, enabling inception of the Nod-independent symbiosis.

## Results

### A comparison of the Nod-independent *A. evenia* and Nod-dependent *A. patula* symbiotic systems

*A. evenia* (2n = 2*x* = 20, 400 Mb) is a genetic model for studying the Nod-independent symbiosis (Quilbé et al. 2021a). Widespread in America and Africa, this species inhabits various wetlands where it develops nodules on both stems and roots (Supplementary Fig. S1) (Chaintreuil et al. 2018). In contrast, *A. patula* is nearly endemic to Madagascar, growing on wetland margins or in drier environments and forming only root nodules (Supplementary Fig. S1) (Manantsoa et al. 2024). *A. patula* was identified as suitable for comparative genetics with *A. evenia* based on its nodulation by Nod factor-producing bradyrhizobia, its small and diploid genome (2n = 2*x* = 20, 270 Mb) and its ideal position in the *Aeschynomene* phylogeny as the closest lineage to the Nod-independent clade containing *A. evenia* (Brottier et al. 2018). Therefore, studying *A. patula* is expected to help uncover the minimal changes necessary to switch from a Nod-dependent to a Nod-independent symbiosis.

We assessed nodulation of the inbred lines *A. patula* CPI 052332 and *A. evenia* CIAT 38822, by inoculating plants with the *nod* gene-lacking photosynthetic *Bradyrhizobium* strain ORS278 and the *nod* gene-containing non-photosynthetic *Bradyrhizobium* strain DOA9 (Supplementary Table S1). Twenty-one days after inoculation, we evaluated plant fitness, nodule formation and nitrogenase enzyme activity via acetylene reduction assays (ARA) (Supplementary Fig. S2). *A. evenia* was nodulated efficiently by the strain ORS278 but not with the strain DOA9. Conversely, *A. patula* failed to interact symbiotically with the strain ORS278 but was perfectly nodulated by the strain DOA9. These results validate comparing the Nod-independent and Nod-dependent processes in the dual *A. evenia*-ORS278 */ A. patula*-DOA9 symbiotic systems (Fig. 1A).

**Figure 1.**
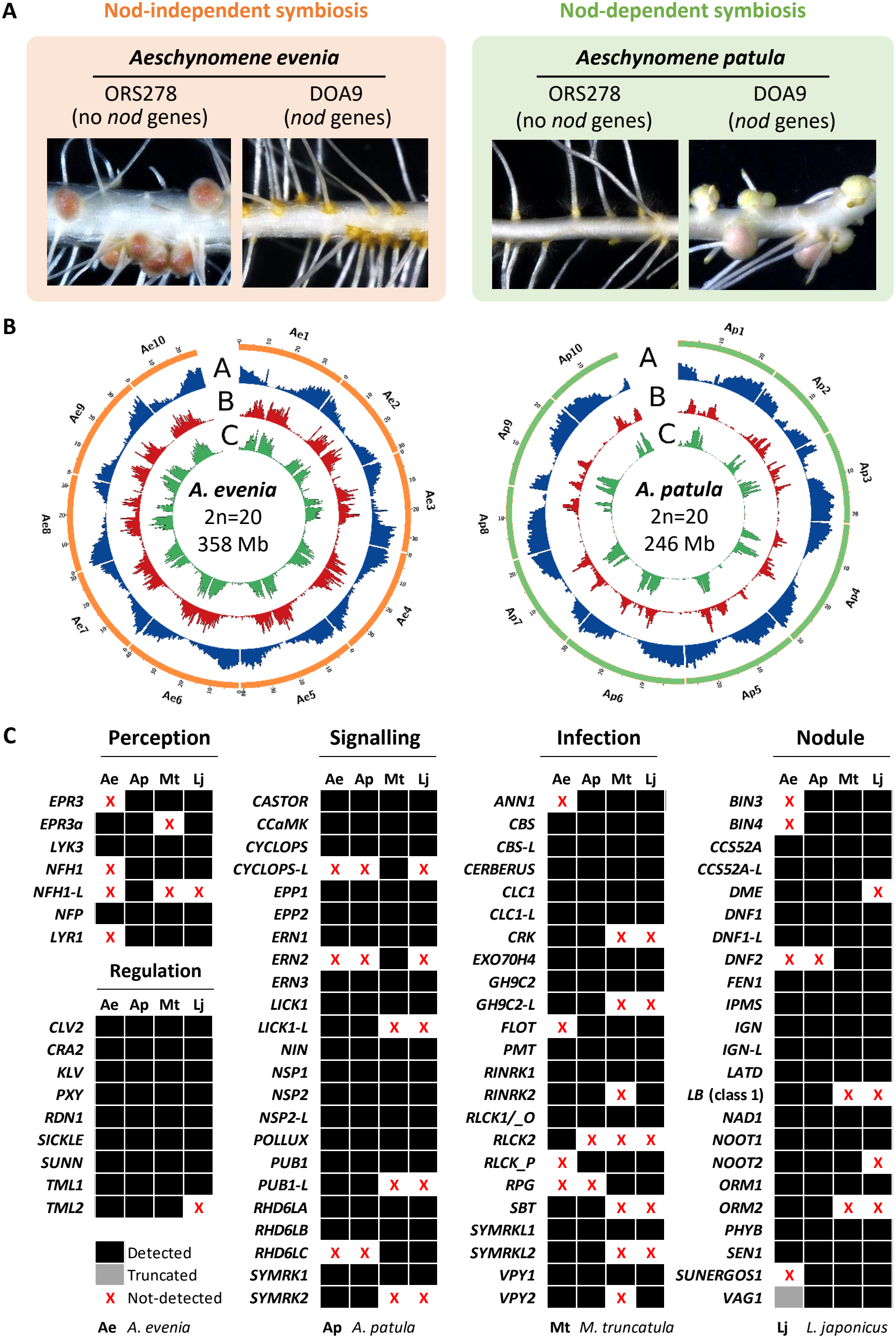
The comparative symbiotic system *Aeschynomene evenia* / *A. patula*. **A**) Contrasting nodulation properties of *A. evenia* that nodulates with the *nod* gene-lacking *Bradyrhizobium* strain ORS278 and *A. patula* that nodulates with the *nod* gene-containing *Bradyrhizobium* strain DOA9 (and not vice versa). **B**) Genome assemblies of *A. evenia* and *A. patula* showing the distribution of genomic features along their chromosomes. The outer ring represents their 10 chromosomes. Inner rings correspond to gene density (A), the density of LTR/Copia transposable elements (B), and the density of LTR/Gypsy transposable elements (C). Densities are represented in 0.5 Mb bins. **C**) Symbiotic gene content of *A. evenia* and *A. patula*. Data are based on published literature for *A. evenia*, *M. truncatula* and *L. japonicus*. A full list of symbiotic genes, along with their names and correspondences between the four species, can be found in Supplementary Data 1.

### Chromosome-scale assembly and annotation of the new and resequenced *Aeschynomene* genomes

To enable comparative analysis, we sequenced the *A. patula* CPI 052332 genome using PacBio high-fidelity (Hi-Fi) sequencing. A total of 37.6 Gb of high-quality reads were obtained and assembled into 130 contigs with a total length of 246 Mb (N50 of 23 Mb) (Supplementary Fig. S3 and Supplementary Tables S2 and S3). Scaffolding into pseudo-chromosomes was carried out using Dovetail Omni-C technology allowing the subsequent anchoring of 237 Mb scaffold sequences (i.e., 96.5%) onto 10 pseudomolecules (Supplementary Fig. S4 and Supplementary Tables S2-4). To optimise comparative analyses, we resequenced the *A. evenia* line CIAT38822 by producing 11.58 Gb of PacBio HiFi sequences (Supplementary Fig. S3 and Supplementary Table S2). We generated the assembly of the *A. evenia* genome into 27 scaffolds (total: 358 Mb, with N50 of 36 Mb), and into 10 pseudomolecules when using chromosome conformation capture (Omni-C) sequences (total: 352 Mb or 98.3% of the scaffolded sequences) (Supplementary Fig. S5 and Supplementary Tables S3 and S4). The newly reassembled *A. evenia* genome is a significant improvement on the original, with refined gene-rich chromosome arms and captured centromeric regions (Supplementary S6). Using Benchmarking Universal Single Copy Orthologs (BUSCO), estimates of 99.4% and 99.2% gene completeness were predicted for *A. patula* and *A. evenia*, respectively (Supplementary Fig. S7). These data indicate nearly complete genomes assemblies for both *A. evenia* and *A. patula*.

General genome annotations included the seven-base telomeric repeats identified at the ends of the 10 pseudomolecules, noncoding RNA genes and repetitive elements, including Long Terminal Repeats (LTRs) with LTR-Gypsy elements which are typically found in centromeric regions, and LTR-Copia elements which occupy a more intermediate position on the pseudomolecules (Fig. 1B, Fig.Supplementary Figs. S8 and S9, Supplementary Tables S7 and S8). Genomes were annotated for genes by combining *ab initio* and homolog-based methods with evidence from *A. evenia* and *A. patula* RNAseq data. Additionally, we generated a master list of genes characterized as being important for the rhizobium-legume symbiosis in the models *M. truncatula*, *L. japonicus* and *A. evenia*, and we manually corrected their annotation when necessary (Supplementary Data Set S1). A total of 31 065 gene models were predicted with high confidence for *A. evenia* and 28 703 gene models for *A. patula* (Fig. 1B and Supplementary Table S5). Using SwissProt, Interpro, Gene Ontology (GO), and KEGG, functionnal annotations were assigned to 93% of *A. evenia* genes and 91% of *A. patula* genes (Supplementary Table S6). BUSCO analysis showed that 98% of *A. evenia* genes and 99% of *A. patula* genes were complete, indicating the high accuracy of gene predictions (Supplementary Fig. S10).

### Genome scanning of symbiotic genes in *A. evenia* and *A. patula*

We incorporated both *Aeschynomene* species into a genome-based phylogeny containing 16 additional species belonging to different legume clades (Supplementary Table S9). A multispecies coalescent analysis based on 1324 informative markers from the BUSCO genes set was performed to reconstruct a high-confidence phylogenetic tree (Supplementary Fig. S11). The resulting tree accurately reflected the known legume phylogeny and revealed that, among Dalbergioid species, *A. evenia* and *A. patula* are more closely related to *Dalbergia odorifera* than to *Arachis* species. The latter species were initially used to investigate the specificity of variation present in a number of symbiotic genes in *A. evenia* (Quilbé et al. 2021a). The *A. patula* genome now enables a closer comparative analysis with *A. evenia* than was previously possible.

Next, an OrthoFinder analysis was performed to cluster protein sequences of the 18 legume species used for the phylogenetic tree reconstruction, yielding a total of 40 612 ortholog groups (OG) (Supplementary Table S10 and Supplementary Data Set S2). We observed numerous variations in symbiotic genes, including the paralogs *SYMRK2*, *SYMRKL2*, and *RINRK2*, which are present in *Aeschynomene* species and may thus contribute to the diversification of symbiotic processes (Fig. 1C and Supplementary Data Set S1) (Stracke et al., 2002; Li et al. 2019; Frank et al. 2023). Consistent with previous observations based on *A. evenia de novo* transcriptomes and first genome sequence, other symbiotic genes were found to be absent in both *Aeschynomene* genomes (Fig. 1C and Supplementary Data Set S1) (Quilbé et al., 2021a; Chaintreuil et al., 2016). This was particularly the case for *RPG*, which codes for a key component of the rhizobial infection complex called infectosome (Lace et al., 2023). This points towards differences in the infection process in *Aeschynomene* compared to model legumes. At the *Aeschynomene* level, we observed that several genes involved in symbiont perception (e.g. *EPR3* and *LYR1* coding for symbiotic LysM-RLKs, and *NFH1* and *NFH1-L* which encode Nod factor hydrolases), infection (e.g. *ANN1* and *FLOT* that are that are important for infection bridge and symbiotic nanodomains, respectively) and nodule development (namely, *BIN3*, *BIN4*, *SUNERGOS1* and *VAG1*, which code for different subunits of the Topoisomerase IV that is involved in nodule cell endoreplication) are missing or truncated in *A. evenia* while present in *A. patula*. In contrast, the *RLCK1*/*RLCK2* gene duplication reported in *A. evenia* was not present in *A. patula* (Fig. 1C and Supplementary Data Set S1) (Horta Araújo et al., 2025). These gene gains and losses observed in *A. evenia* suggest distinct symbiotic mechanisms compared to *A. patula*.

### Co-expression analysis of symbiotic genes during nodulation in *A. evenia* and *A. patula*

To substantiate the differences in symbiosis between *A. evenia* and *A. patula*, we examined their nodulation kinetics, using Green Fluorescent Protein (GFP)-tagged versions of *Bradyrhizobium* strains ORS278 and DOA9. Ten day-old plants were inoculated and observed for symbiotic developmental changes occurring in their roots at 0, 2, 3, 4, 5, 7 and 14 days post inoculation (dpi) (Supplementary Figs. S12 and S13). In both species, bradyrhizobial infection at LRBs was initiated during 0-2 dpi, leading to the formation of bumps that develop into young nodules in the 2-5 dpi period; whereafter in the 5-7 dpi period the nodule matures with bacteria differentiating into either spherical bacteroids (*A. evenia*) or elongated bacteroids (*A. patula*) (Fig. 2A). However, the two species differed at the early time points (0-2 dpi), in terms of axillary root hair morphology (bulbous for *A. evenia*, long and thin for *A. patula*) and colonisation by bradyrhizobia (intense for *A. evenia*, scarce for *A. patula*) (Fig. 2A). Additionally, flow cytometry analysis of late time points revealed that nodule maturation was associated with high endoreplication levels in ORS278 bacteroids (superior to 14C) and *A. evenia* nodule cells (up to 16C), while the DOA9-*A. patula* couple showed no symbiosis-related endoreplication events (Supplementary Figs. S14 and S15).

**Figure 2.**
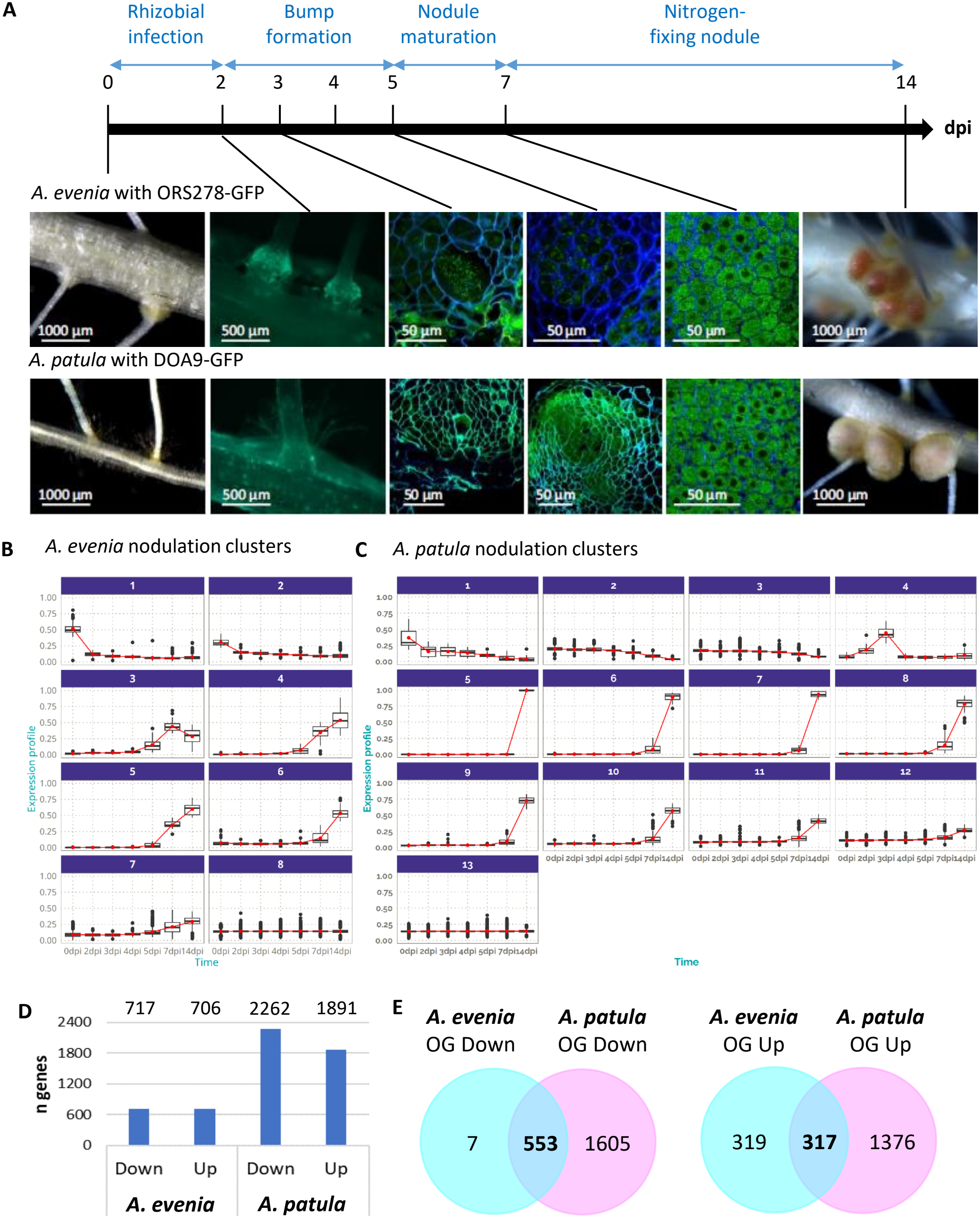
Comparative nodulation kinetics between *A. evenia* and *A. patula*. **A)** Nodulation time course in *A. evenia* inoculated with the *Bradyrhizobium* strain ORS278-GFP, and in *A. patula* inoculated with the *Bradyrhizobium* strain DOA9-GFP over a period of 14 days. The timeline above highlights the main events occuring during symbiosis establishment in both *Aeschynomene* species. The photographs below illustrate the morphological features associated with rhizobial infection and nodulation organogenesis that were observed. From left to right: 0 dpi - crowns of axillary root hairs at the base of lateral roots; 2 dpi – bradyrhizobia at the root surface; 3 dpi – bradyrhizobia penetrating the root cortex; 5 dpi –infected cells in young nodules; 7 dpi – infected cells in mature nodules; and 14 dpi – pink nitrogen-fixing nodules. dpi: days post inoculation. Scale bars: 50 to 1000 µm. **B**) Identification of 8 coexpression groups during nodulation in *A. evenia*. The line graphs show the average relative expression value of all genes in each cluster, and the boxes show the standard deviation. The expression values of any given gene were normalized by the total count value of that particular gene over the different time points. **C**) Identification of 13 coexpression groups during nodulation in *A. patula*. The same methodology was used for *A. evenia* in **B**. **D**) Summary of up- and down-regulated genes during nodulation in *A. evenia* and *A. patula*, as deduced from the clustering analysis. **E**) Venn diagrams showing the intersection of up- and down-regulated genes during nodulation in *A. evenia* and *A. patula*. Common orthogroups were used as a proxy to facilitate interspecific comparisons.

To gain insight into the gene expression at the different stages of symbiosis, root and nodule tissues were sampled at the seven time points used for the microscopy analysis and subjected to RNA-sequencing in both *A. evenia* and *A. patula* (Supplementary Fig. S16 and Supplementary Table S11). Then, the main patterns of gene expression were identified by gene clustering analysis, identifying eight co-expression groups in *A. evenia* and 13 in *A. patula* (Fig. 2B and C, Supplementary Figs. S17 and S18, Supplementary Table S12, and Supplementary Data Set S3 and S4). In both species, bradyrhizobial inoculation significantly impacted transcriptional responses, as indicated by the distinct patterns of genes being either down- or up-regulated during nodulation. However, *A. evenia* had fewer differentially regulated genes (717 down and 706 up) than *A. patula* (2262 down and 1891 up) (Fig. 2D). Cross-species comparison of nodulation-related genes using orthologous groups (OGs) revealed that most down-regulated genes in *A. evenia* behave similarly in *A. patula*, while only half of up-regulated genes show conserved responses (Fig. 2E).

We examined well known symbiosis-related genes (Supplementary Data Set S5 and S6). First, we focused on those that are differentially present or suspected to be differentially involved in symbiosis between *A. evenia* and *A. patula* such as *Nod factor receptors* and *RLCK* genes. When present in *A. evenia*, these genes showed minimal changes in expression during nodulation, while a number of them were induced during nodulation in *A. patula* (Fig. 3A). Next, we analysed symbiosis-related genes that are present in both species by conducting a cross-species comparison of their expression levels (Fig. 3B). Genes that were upregulated during nodulation in *A. evenia* were also induced in *A. patula*, such as the *NIN* gene and several of signalling/infection genes. Conversely, genes like *NSP2* were down-regulated during nodulation in *A. evenia*, a trend that was not always mirrored in *A. patula*. Both species showed clear transcriptomic responses to inoculation at 2 dpi, suggesting comparable responsiveness to bradyrhizobia. However, for a number of genes, including *NSP2* and *NIN*, the constitutive expression in the root (i.e. at 0 dpi) and the subsequent change in the expression level at early time points (2 to 5 dpi) appeared to be higher in *A. evenia* than in *A. patula*. We cannot rule out the possibility that some of the differences in expression levels are actually due to the distinct physiology and growth of the two species. Nevertheless, clear differences in expression behaviour were observed during nodulation kinetics. This supports the idea that bradyrhizobial infection may be prepared differently in *A. evenia* and *A. patula*.

**Figure 3.**
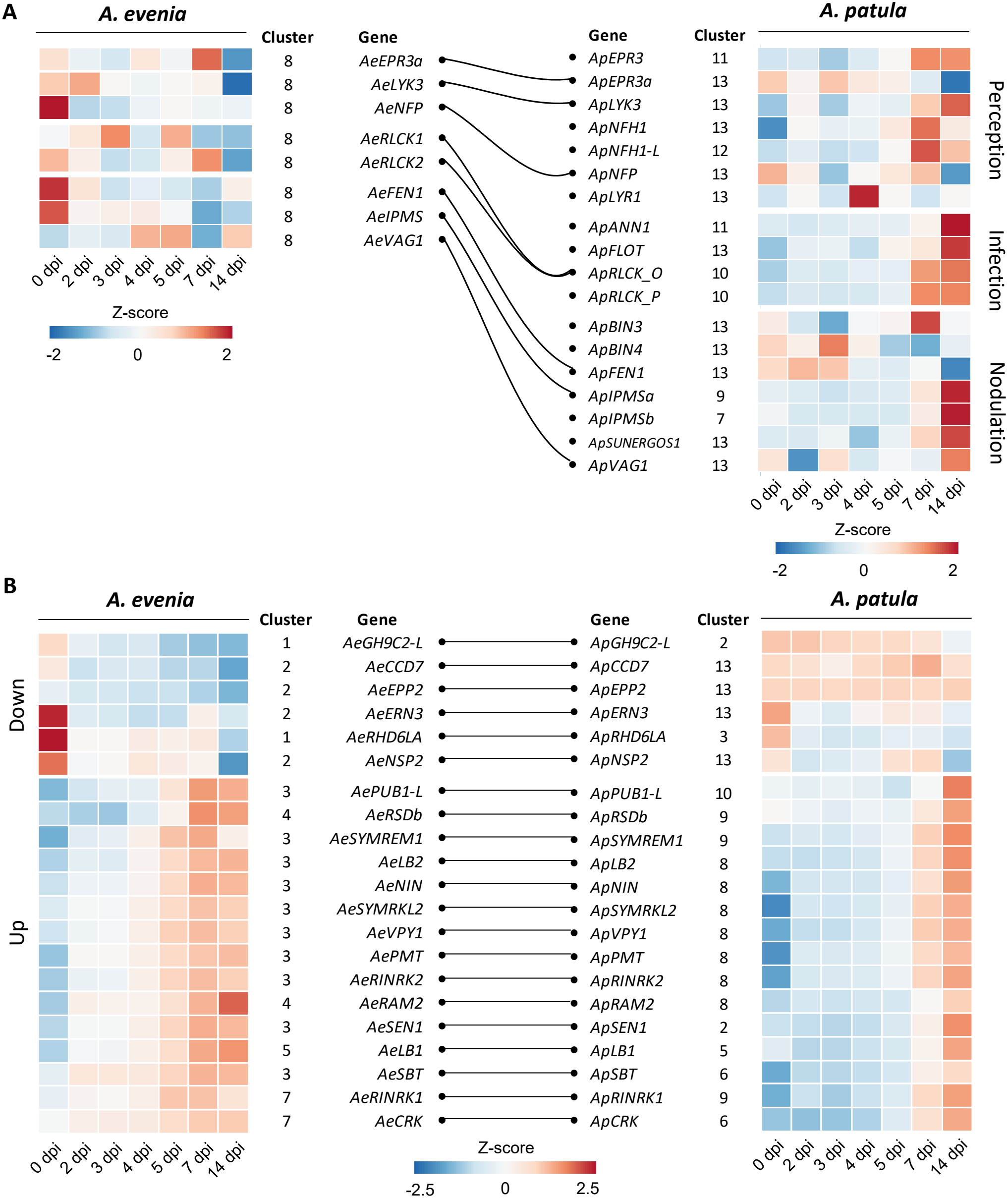
Comparative analysis of heatmaps for genes involved in rhizobial symbiosis in *A. evenia* and *A. patula.* **A**) Heatmaps of a subset of symbiotic genes involved in rhizobial perception, infection and nodulation, showing the differences between *A. evenia* and *A. patula*. Some of these genes are differentially present in the two species. **B**) Heatmaps of a subset of genes that are up- or down-regulated during nodulation in *A. evenia*, compared with the corresponding genes in *A. patula*. Expression levels are indicated by color intensity, with the Z-score representing normalized, scaled counts. Lines show gene correspondences between *A. evenia* and *A. patula*.

### *NSP2* regulates the formation of axillary root hairs and the expression of genes involved in the Nod-independent symbiosis

In *A. evenia*, axillary root hairs at LRBs serve as the initial bradyrhizobial infection sites. To study their role in Nod-independent symbiosis, we used an *A. evenia nsp2* mutant that lacks axillary root hairs (Quilbé et al. 2022a). We performed a transcriptional profiling of 10 day-old non-inoculated wild-type (WT) and *nsp2-3* mutant roots, under low nitrate conditions (0.5 mM KNO_3_), displaying well-developped or no tufts of axillary root hairs, respectively (Fig. 4A, Supplementary Tables S13 and S14, and Supplementary Fig. S19). We detected a limited number of differentially expressed genes (127 DEGs) by comparing the *nsp2-3* mutant with the WT line (with log2(Fold Change) > 2 and False Rate Discovery (FDR) < 0.01) (Supplementary Data Sets S7 and S8). Notably, 123 genes were downregulated and only 4 genes were upregulated in the *nsp2-3* mutant, suggesting that NSP2 acts as a positive regulator in *A. evenia* (Fig. 4C). In the “*NSP2*-dependent gene list”, at least 18 genes have symbiosis-related functions (Fig. 4D). These include genes that encode receptors or kinases (*AeLYK3*, *AeLICK1-L*, *AeSYMRKL2*, *AeRINRK1*, *AeRINRK2*), signalling actors including transcription factors (*AePUB1*, *AeEPP2*, *AeNSP2*, *AeERN1*, *AeERN3*, *AeNIN*), and other genes involved in rhizobial infection (*AeVPY1*), or in nodule formation and functioning (*AeCBS*, *AeLBD16b*, *AePMT*). Also identified were: *AeSBT*, a subtilase gene previously identified in *A. evenia* transcriptomic studies (Gully et al. 2018), *AeRHD6LA*, which codes for a bHLH transcription factor and was initially referred to as *AeRSL2* (Quilbé et al. 2022a), and *AeRAM2*, an AM-specific gene. Many genes in the “*NSP2* symbiotic gene list” are nearly silent in the *nsp2-3* mutant. To explain this deregulation, we hypothesize that these genes may be directly regulated by AeNSP2 or that they are specifically expressed in axillary root hairs which are absent in *nsp2* mutants. These two possibilities are not mutually exclusive.

**Figure 4.**
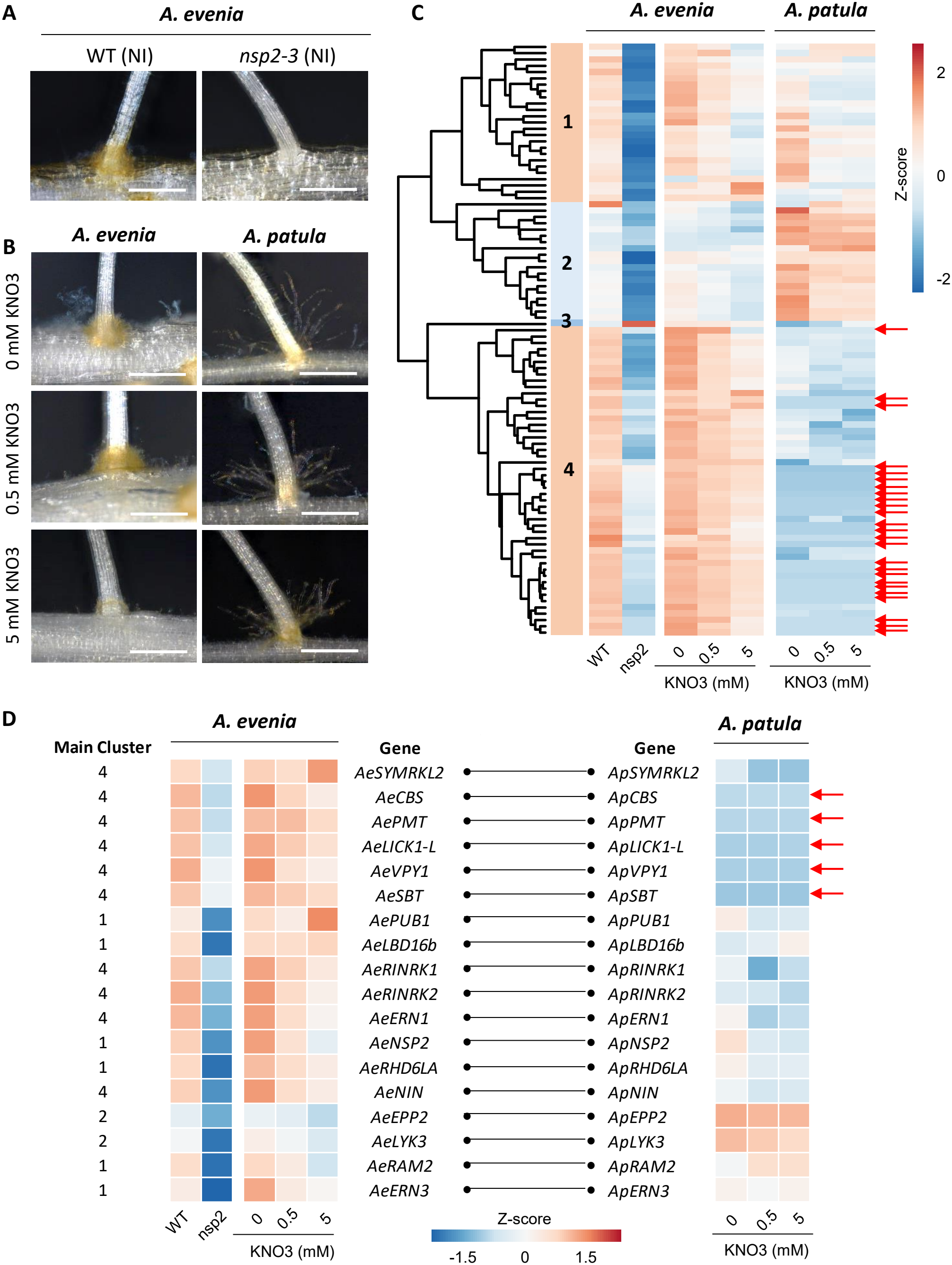
Impact of *NSP2* and nitrate on axillary root hair development and gene expression in *A. evenia* and *A. patula.* **A**) Root phenotype of the WT and the *nsp2-3* mutant at 10 days post germination, showing the presence and absence of axillary root hairs at the base of *A. evenia* lateral roots, respectively. NI, non-inoculated. Scale bar: 500 µm. **B**) Root phenotype of *A. evenia* and *A. patula* plants treated with 0, 0.5 and 5 mM KNO3 at 10 days post germination. Note the different effect of KNO_3_ treatment on the axillary root hair development between the two species. Scale bar: 500 µm. **C**) Hierarchical clustering of the NSP2-dependent genes in different experiments: ‘non-inoculated roots of ‘*nsp2-3* mutant vs WT’ and ‘nitrate concentrations’ for *A. evenia*; comparison with the corresponding genes in *A. patula*. The colored bars on the left of the heatmap depict the main clusters (based on the dendrogram). The arrows on the right indicate genes with no expression detected in *A. patula* roots. Z-scores represent scaled normalized counts. **D**) Z-scores of a subset of genes from (**c**) that were previously reported to be functionnally required for symbiosis. Lines show gene correspondences between *A. evenia* and *A. patula*. Arrows on the right indicate genes with no expression detected in *A. patula* roots.

Because we lacked *nsp2* mutants for *A. patula*, we used the inhibitory action of nitrate on both axillary root hair formation and the expression of *NSP2*-dependent genes in *A. evenia* as a proxy (Quilbé et al. 2022a). As previously observed, tufts of axillary root hairs are well developed in the roots of *A. evenia* plants grown in either no or low nitrate conditions (0 and 0.5 mM KNO_3_, respectively), but these were almost suppressed in high nitrate conditions (5 mM KNO_3_) (Fig. 4B). Unexpectedly, *A. patula* axillary root hairs remained unaffected, even at high nitrate conditions (Fig. 4B). We investigated the transcriptional effect of nitrate in both species by RNAseq analysis (Supplementary Table S15 and Supplementary Fig. S20). To enable joint gene expression analysis, we used orthogroups to identify 94 genes with a clear ortholog in *A. patula* among the 123 genes of the *A. evenia* “*NSP2*-dependent gene list” (Supplementary Data Sets S9 and S10). A nitrate concentration-dependent negative effect was revealed in *A. evenia*, though this nitrate effect was weaker than the mutation in *AeNSP2* (Fig. 4C). In contrast, almost 50% of genes that are expressed in *A. evenia* roots appear to be either less or not expressed in *A. patula* roots, regardless of the nitrate treatment (Fig. 4C). This is also evident for genes present in the “*NSP2* symbiotic gene list” (Fig. 4D). These results reinforce the idea that *NSP2* regulates axillary root hair formation and, either directly or indirectly, gene expression for the Nod-independent symbiosis in *A. evenia* but they also suggest that these processes may operate differently in *A. patula*.

### *NIN* controls the expression of *NSP2*-dependent genes during Nod-independent rhizobial infection

To gain insights into the symbiotic behaviour of *NSP2*-dependent genes in *A. evenia*, we compared the 123 genes of the “*NSP2*-dependent gene list” to nodulation co-expression groups. This revealed that 36 genes showed lower expression in the nodules than in non-inoculated roots (including *AeEPP2*, *AeERN3*, *AeNSP2* and *AeRDH6LA*), 63 genes were globally invariant (among which are *AeCBS*, *AeERN1*, *AeLBD16b* and *AeLYK3*) and 24 genes were upregulated during nodulation (with *AeLICK1-L*, *AeNIN*, *AePMT*, *AePUB1*, *AeRAM2*, *AeRINRK1* and *2*, *AeSBT*, *AeSYMRKL2* and *AeVPY1*) (Fig. 5A). While *AeNSP2* was strongly constitutively expressed in non-inoculated conditions, *AeNIN* showed a strikingly different expression pattern, with progressive induction as nodule emerges, suggesting a potentially complex interplay during symbiosis.

**Figure 5.**
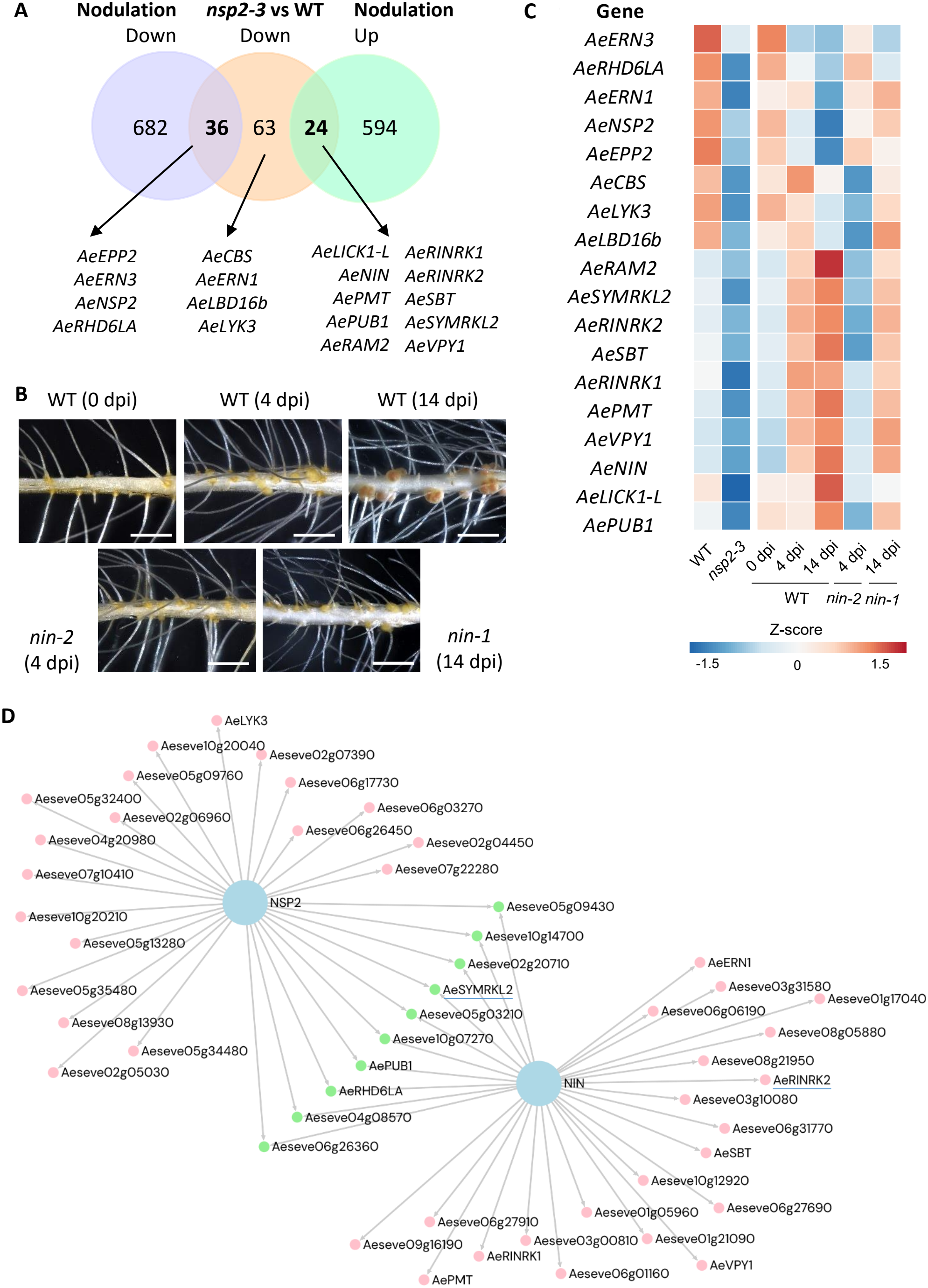
The impact of *NIN* on *NSP2*-dependent gene expression during nodulation in *A. evenia.* **A**) Venn diagram showing the overlap of differentially expressed genes (DEGs) with reduced transcript accumulation in the non-inoculated roots of the ‘*nsp2-3* mutant vs WT’, and the gene clusters identified as being up- or dow-nregulated during nodulation. The symbiosis genes present in the intersections are indicated. **B**) Symbiotic phenotype of the WT and *nin* mutants inoculated with the *Bradyrhizobium* strain ORS278 at 0, 4 and 14 days post infection (dpi). Scale bar: 2,5 mm. **C**) Z-scores of a subset of symbiotic genes extracted from the Hierarchical clustering of *NSP2*-dependent genes from the *nsp2* mutant vs WT in non-inoculated conditions and *nin* mutants vs WT in inoculated conditions with the *Bradyrhizobium* strain ORS278 (detailed in Supplemental Fig. S26). **D**) Gene regulatory network for rhizobial infection in *A. evenia. NSP2*-dependent genes were analysed in different *A. evenia* datasets: WT ‘nodulation kinetics’ and ‘nitrate effect’ as well as non-inoculated ‘*nsp2-3* mutant vs WT’ and inoculated ‘*nin* mutants vs WT’. Target genes were chosen as those for which NIN or NSP2 were among the 25% highest scoring genes. Finally, the NSP2 and NIN networks were merged. Arrows denote the direction of regulation. Green denotes genes regulated by both NSP2 and NIN. Other genes are shown in pink. Known nodulation genes are referred to by their symbiotic name, while other genes are refered by their locus ID. Genes selected for further investigation are underlined.

To evaluate this possibility, we used two *nin* mutants shown to be blocked at different stages of symbiosis in *A. evenia* (Quilbé et al. 2022a). The *nin-2* mutant exhibits an early block in infection at the stage of bradyrhizobial colonisation of the axillary root hairs, whereas the *nin-1* mutant exhibits a later symbiotic phenotype developing nodules unable to fix nitrogen because it is impaired in initiating both nodule cell and bacterial endoreplication (Supplementary Figs. S21 and S22, and Supplementary Table S13). The roots of the *nin-2* and *nin-1* mutants were transcriptionally profiled at 4 and 14 dpi with the strain ORS278, respectively, alongside with the WT line at 0, 4 and 14 dpi (Fig. 5B, Supplementary Table S14, and Supplementary Fig. S20). The transcriptomic behaviour of the 127 genes of the “*NSP2*-dependent gene list” in the *nin* mutants was compared to that of the WT line. This showed that some of the genes that are normally upregulated during nodulation exhibited attenuated induction in the *nin* mutant backgrounds (Supplementary Fig. 23 and Supplementary Data Set S11). Conversely, genes that are normally downregulated during nodulation exhibited a reduced response in the *nin* mutants, most notably in the *nin-2* mutant, consistent with its more severe infection phenotype (Supplementary Fig. 23). Transcriptomic alterations were seen for all the genes of the « *NSP2* symbiotic gene list » (Fig. 5C). These results suggest that *NIN* either directly or indirectly impact the expression of *NSP2*-dependent genes.

To further investigate the relationships between *NSP2* and *NIN*, we performed a gene regulatory network analysis in *A. evenia*. We focused on the 127 genes from the “*NSP2*-dependent gene list” and combined data from nodulation kinetics, nitrate effect, and *nsp2* and *nin* mutants, to identify the top 25% of genes scoring for *NSP2* and *NIN*, respectively (Supplementary Data Set S12). This network analysis revealed that a set of 19 genes show strong *NSP2*-dependent expression, including *AeLYK3*. Another group of 21 genes exhibits strong *NIN*-dependent expression, and include *AeERN1*, *AePMT*, *AeRINRK1* and *2*, *AeSBT* and *AeVPY1* (Fig. 5D). A third set of 10 genes shows both *NSP2*- and *NIN*-dependent expression, including the known symbiotic genes *AePUB1*, *AeSYMRKL2* and *AeRHD6LA* (Fig. 5D). This network contains genes that are potential transcriptional targets of NSP2 and/or NIN, though it remains possible that these regulatory inferences result from the indirect effect of mutations in *AeNSP2* and *AeNIN* on the expression of these genes.

### SYMRKL2 and RINRK2 receptors are required for root nodule symbiosis in *A. evenia*

To examine the *NSP2* and *NIN* gene regulatory network in more details, we selected *AeSYMRKL2* and *AeRINRK2* because they are predicted to code for membrane receptors, and therefore they are good candidates for primary interaction with bradyrhizobia in *A. evenia*. Several additional observations and information reinforced our choice for those two genes. First, both genes have paralogous relationships with two rhizobia-induced receptor genes that are essential for infection in *Lotus japonicus*: *SYMRKL1* and *RINRK1* (Supplementary Fig. S24) (Li et al. 2019; Frank et al. 2023). While both *A. evenia* and *A. patula* possess these genes, RNAseq data indicate that *SYMRKL2* and *RINRK2* are more strongly induced by bradyrhizobia in these species than *SYMRKL1* and *RINRK1* (Supplementary Fig. S25). Supporting their symbiotic involvement, two ethyl methanesulfonate (EMS)-mutants with mutations in these genes were independently isolated using an unbiased Mapping-by-Sequencing approach (Supplementary Fig. S26). These mutants exhibited a reduced plant growth and limited nitrogenase enzyme activity in symbiotic conditions (Fig. 6A-B). Although these mutants developed normally axillary root hair crowns that were well colonised by bradyrhizobia following inoculation, they developed a significantly lower number of pink nodules than the WT (Fig. 6A-D and Supplementary Figure S27). In both cases, non-sense mutations were identified: *AeSYMRKL2* (G239 to A) and *AeRINRK2* (G1167 to A), respectively (Fig. 6E-F and Supplementary Table S13). The causality of these mutations was validated by complementing the nodulation phenotypes of the *symrkl2* and *rinrk2* mutants via the *Agrobacterium rhizogenes*-mediated root transformation of constructs expressing the *AeSYMRKL2* and *AeRINRK2* genes under their respective endogenous promoters (p*AeSYMRKL2*: ∼2 kb of genomic sequence and p*AeRINRK2*: ∼1.2 kb, including 118 bp of the upstream gene) (Supplementary Fig. S28).

**Figure 6.**
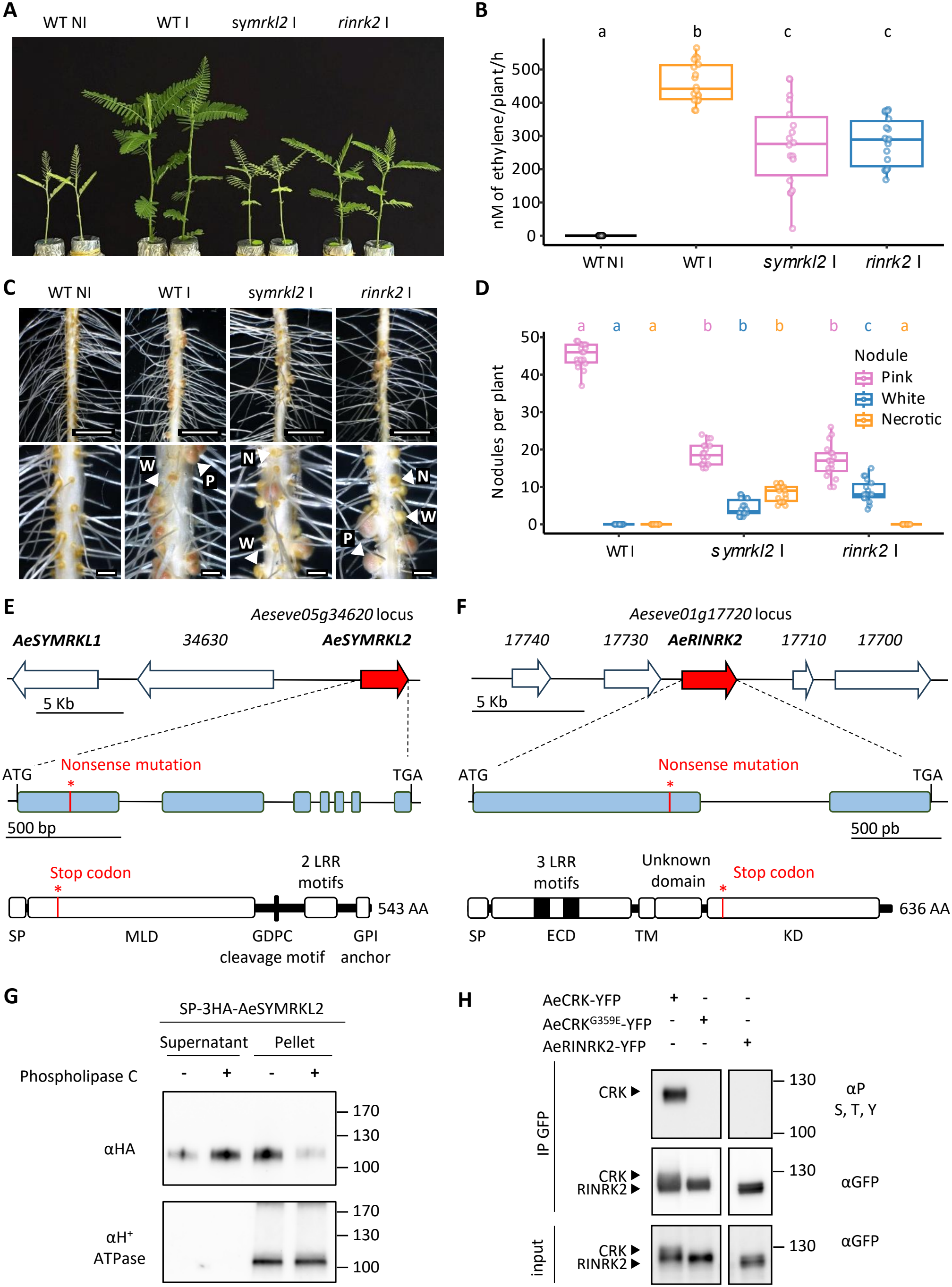
Mutant-based identification of *AeSYMRKL2* and *AeRINRK2* as important for nodulation in *A. evenia*. **A**) Aerial phenotype of *A. evenia* WT, *symrkl2,* and *rinrk2* mutant plants, either non-inoculated (NI) or inoculated (I) with *Bradyrhizobium* ORS278, observed at 21 days post-inoculation. **B**) Nitrogenase enzyme activity (as measured by acetylene reduction assay) expressed as the amount of ethylene (nmol) produced per plant per hour. **C**) Microscopic anlaysis of the root phenotype. P, Pink: mature nodules. W, White: nodule primordia. N, Necrotic: nodule with defence-like reactions. Scale bar: (top) 5000 µm and (bottom) 1000 µm. **D**) Amount of nodules per plant at 21 dpi. **B**, **D** Box plots show the distribution of values obtained from individual plants (n = 18 per sample), with the median (bold segment), the interquartile range (the box from Q1 to Q3), the minimum and maximum (the whiskers). Observations were performed across three biological replicates. Different letters indicate significant differences between conditions, as determined by analysis of variance (Kruskal-Wallis) and post-hoc analysis (Dunn’s test), p<0,05. **E**) *AeSYMRKL2* and **F**) *AeRINRK2* gene and protein structures. The upper panels show the genomic regions containing **E** *Aeseve05g34620* and **F** *Aeseve01g17720* locus. The red arrows indicate their respective genes, **E** *AeSYMRKL2* and **F** *AeRINRK2*. Middle panels: Gene structure. The blue boxes represent exons and the red lines indicate the positions of the EMS mutations. The bottom panels show the domain structure of the predicted proteins. White boxes indicate the positions of the predicted domains. SP: signal peptide, MLD: malectin-like domain, LRR: leucine-rich repeats, GPI: glycosylphosphatidylinositol, ECD: extracellular domain, TM: transmembrane domain, and KD: kinase domain. **G**) AeSYMRKL2 glycophosphatidylinositol (GPI)-mediated anchoring to the plasma membrane. Membrane fractions from *N. benthamiana* cells expressing SP-3HA-AeSYMRKL2 (SP: signal peptide) were treated with phospholipase C (PLC) and centrifuged to separate membrane proteins (pellets) from soluble proteins (supernatants). After SDS-PAGE, 3HA-AeSYMRKL2 was detected using anti-HA antibodies. Antibodies against plasma membrane H^+^ATPases were used as a control for absence of membrane proteins in the supernatants. Note that the observed molecular weight for 3HA-AeSYMRKL2 (∼120 kDa vs the theorical ∼ 60kDa), may be due to post-traductional events including N-glycosylation. **H)** *In planta* phosphorylation assay. Full-length YFP-tagged AeCRK, engineered AeCRK^G359E^ dead kinase, and AeRINRK2 were expressed in *N. benthamiana*, solubilised and immunopurified using αGFP magnetic agarose beads. Phosphorylation status was assessed via SDS-PAGE and use of antibodies recognizing phospho -serine (S), -threonine (T) and -tyrosine (Y) residues (αP-S/T/Y). AeCRK and AeCRKG359E were used as positive and negative controls, respectively. One of the two replicates showing similar results is shown. The two cropped parts come from the same blot. Uncropped blots in Supplementary Data S18.

Next, we examined the protein sequences of *AeSYMRKL2* and *AeRINRK2* more closely. The predicted 543 amino acid-long AeSYMRKL2 corresponds to a Receptor-Like Protein (RLP), with a structure similar to that described for LjSYMRKL1 (Frank et al. 2023). It carries a signal peptide (SP), a Malectin-like domain (MLD), a GDPC cleavage motif, two leucine-rich repeat (LRR) motifs, and a transmembrane domain that is potentially cleaved and replaced by a glycophosphatidylinositol (GPI) anchor (Fig. 6E). To test this predicted post-translational modification, we transiently expressed *AeSYMRKL2* fused to the Yellow Fluorescent Protein (YFP) in *Nicotiana benthamiana* leaves. This revealed a fuzzy fluorescent signal (Supplementary Fig. S29), likely reflecting the presence of the premature protein in the secretory pathway. We then extracted membrane fractions of *N. benthamiana* cells expressing SP-3HA-AeSYMRKL2 fusion proteins (where SP stands for signal peptide) and treated with a phospholipase C (PLC), which cleaves GPI anchors. Following PLC treatment, AeSYMRKL2 was released into the supernatant (Fig. 6G). These data confirm the presence of a GPI anchor that attaches the mature form of AeSYMRKL2 to the membrane, suggesting its localisation into the plasma membrane.

AeRINRK2 is predicted to be a Receptor-Like Kinase (RLK) protein of 636 amino acids comprising a signal peptide (SP), three leucine-rich repeats (LRR) motifs, a transmembrane domain, and a cytoplasmic Ser/Thr protein kinase domain (KD) (Fig. 6F). Fluorescence analysis of the AeRINRK2-YFP fusion protein in *N. benthamiana* leaves revealed a plasma membrane localisation, similar to the marker proteins MtLRRII.1-YFP and MtNFP-mCherry (Supplementary Fig. S29) (Lefebvre et al. 2010). Like LjRINRK1 (Li et al. 2019), AeRINRK2 exhibits an atypical kinase due to a lack of conservation in key motifs that are critical for kinase activity. Whilst subdomains I, II, VIb and VII are globally conserved, AeRINRK2 features an asparagine (N) and glutamic acid (E) residues in the HRD (VIb) and DFG (VII) motifs, respectively, rather than the usual aspartic acid (D) (Supplementary Figs. S30). To evaluate the impact of these amino acid changes, the kinase activity of AeRINRK2 was tested and compared with that of the previously characterised AeCRK (Horta Araújo et al. 2025). *In vitro* kinase assays showed strong auto-phosphorylation of the AeCRK kinase domain whereas no auto-phosphorylation was observed for the AeRINRK2 kinase domain (Supplementary Fig. 31). Similarly, following *in planta* expression, AeCRK exhibited strong phosphorylation, the mutated version AeCRK^G359E^ showed only minimal phosphorylation levels, while AeRINRK2 showed no detectable phosphorylation (Fig. 6H). This suggests that AeRINRK2 is probably a pseudokinase, as was demonstrated for LjRINRK1 (Li et al., 2019). Taken together, these results suggest that RINRK2 and SYMRKL2 are plasma membrane receptor and receptor-like proteins that are involved in the rhizobial symbiosis in *A. evenia* and RNAseq data further suggest that it is also likely the case in *A. patula*.

### *SYMRKL2* and *RINRK2* are expressed in axillary root hairs and during rhizobial infection in *A. evenia*

Next, we investigated the expression patterns of *AeSYMRKL2* and *AeRINRK2* during nodulation using promoter-GUS fusions. Under non-inoculated (NI) conditions, GUS staining was observed in the axillary root hairs at LRBs for both genes (Fig. 7A, B). Following inoculation with the *Bradyrhizobium* strain ORS278, the expression of *AeSYRMKL2* and *AeRINRK2* shifted to the lateral roots cortex where plant cells start to divide to give rise to the nodule primordium (4 dpi). At later time points, GUS staining persisted in the central infected tissues of young and mature nodules (7 and 14 dpi) (Fig. 7A, B). To compare these expression patterns with *A. patula*, the promoters of *ApSYMRKL2* and *ApRINRK2* were fused to the GUS reporter gene and expressed in hairy roots induced by *A. rhizogenes*. In contrast to *A. evenia*, no GUS staining was observed in axillary root hairs for both genes in *A. patula* in non-inoculated conditions, though, *ApSYMRKL2* exhibited constitutive expression at the base of lateral roots below the region containing axillary root hairs (Fig. 7C, D). Following inoculation with *Bradyrhizobium* strain DOA9, both genes were expressed in the lateral root cortex at 4 dpi, after which they were confined to the infected zone of young and mature nodules at 7 and 14 dpi (Fig. 7C, D). The similar spatio-temporal expression patterns of *SYMRKL2* and *RINRK2* in *A. evenia* and *A. patula* following inoculation with *Bradyrhizobium* suggests that they exhibit shared roles in nodule development and infection in both species. Yet, their distinctive expression pattern in *A. evenia* axillary root hairs is consistent with these being the initial signalling and infection sites for the Nod-independent symbiosis.

**Figure 7.**
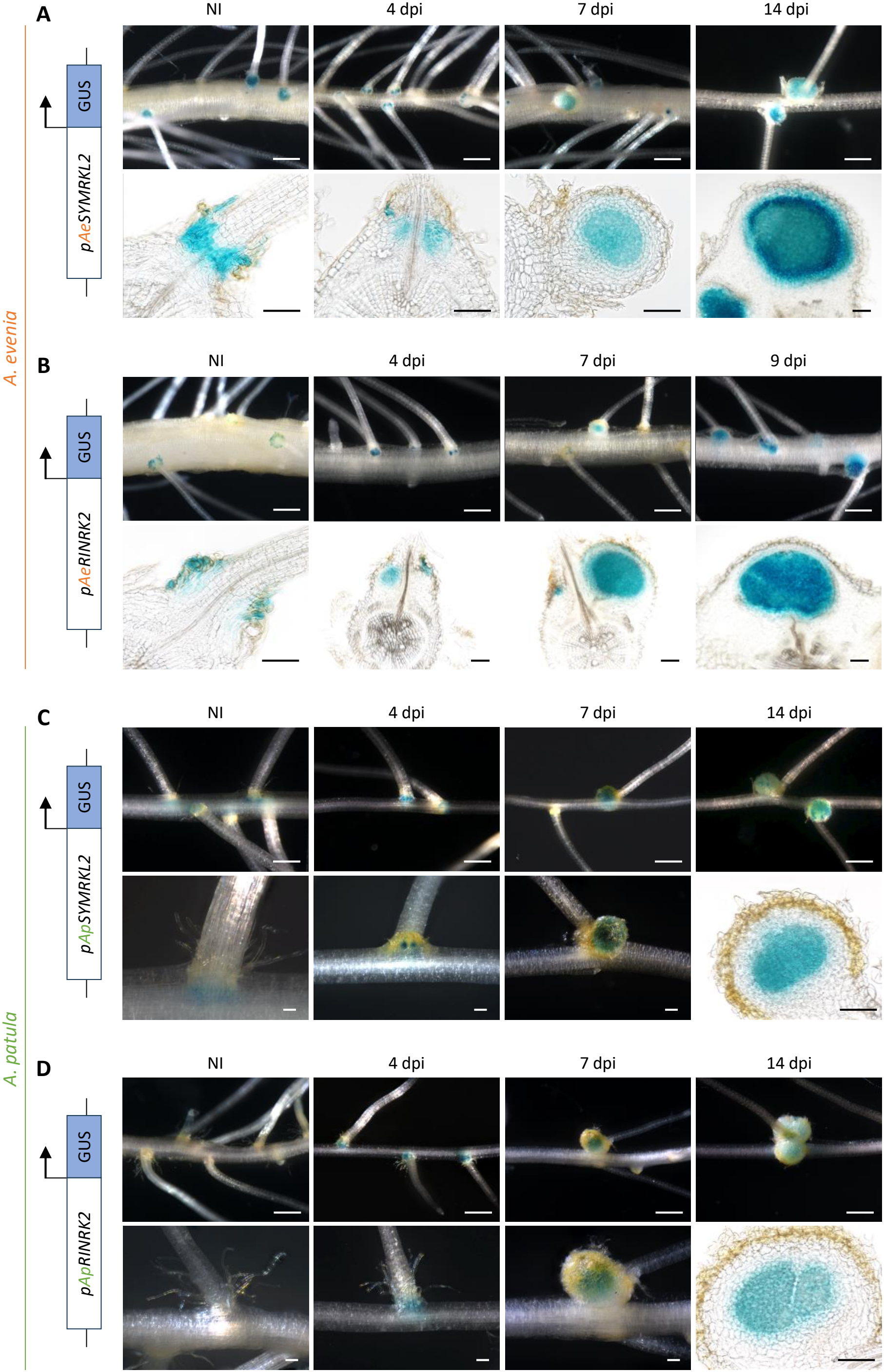
Expression and spatial patterning of *SYMRKL2* and *RINRK2* genes in *A. evenia* and *A. patula*. **A-B**) Hairy roots of *A. evenia* WT plants transformed with **A** *pAeSYMRKL2:GUS* and **B** *pAeRINRK2:GUS* were generated to assess the promoter-driven GUS expression of *AeSYMRKL2* and *AeRINRK2* in non-inoculated (NI) and inoculated (I) plants with ORS278. **C-D**) Hairy roots of *A. patula* WT plants transformed with **C** *pApSYMRKL2:GUS* and **D** *pApRINRK2:GUS* were generated to assess the promoter-driven GUS expression of *ApSYMRKL2* and *ApRINRK2* in NI and I plants with DOA9. (**A-B** top, **C-D** top and bottom) Root observations were made using light stereomicroscopy, with (**A-B** bottom, **C-D** bottom right) with nodule cross-sections examined under light microscopy. Results are representative of at least three biological replicates. Scale bar: (top) 500 µm and (bottom) 100 µm.

Based on the RNAseq data showing that mutations in the *NSP2* and *NIN* genes strongly downregulate the expression of *SYMRKL2* and *RINRK2* in *A. evenia* (Supplementary Fig. S32), we used the p*AeSYMRKL2*-*GUS* and p*AeRINRK2*-*GUS* constructs to further assess their *NSP2*- and *NIN*-dependent activities. As reported above, WT plants showed strong constitutive GUS staining in axillary root hairs with both constructs. In contrast, *nsp2-3* mutant plants exhibited only an occasional residual expression at LRBs lacking axillary root hairs (Fig. 8A). Upon inoculation with the *Bradyrhizobium* strain ORS278, a strong GUS staining was again observed in the lateral root cortex of WT plants at 4 dpi and then in the central tissue of mature nodules at 14 dpi while very low staining was observed in the same tissues of the *nin-2* and *nin-1* mutants at 4 and 14 dpi, respectively (Fig. 8B, C).

**Figure 8.**
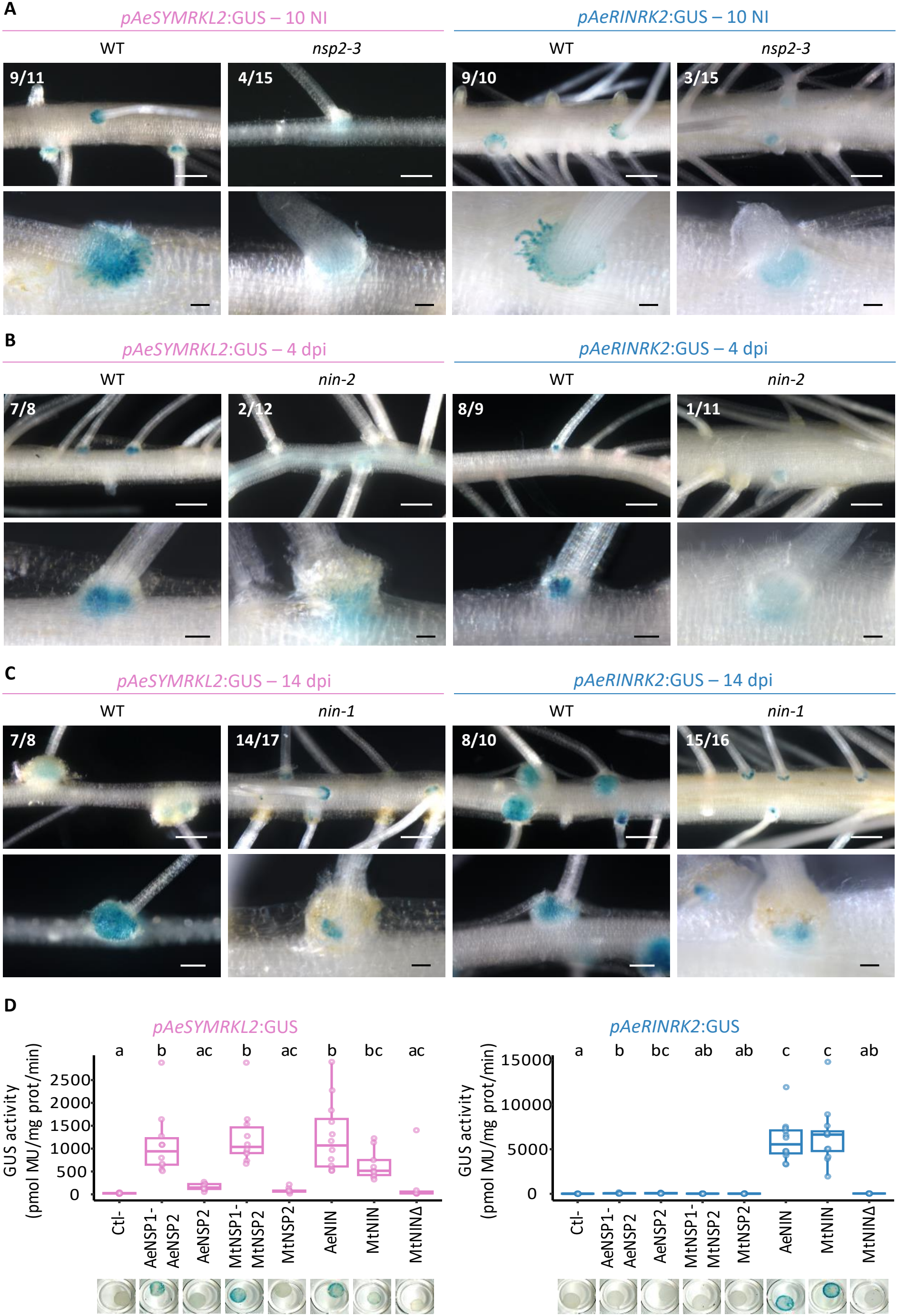
NSP2 and NIN-dependent regulation of *AeSYMRKL2* and *AeRINRK2*. **A-C**) Hairy roots of *A. evenia* wild type (WT) as well as **A** *nsp2-3*, **B** *nin-2* and **C** *nin-1* mutant lines were transformed with *pAeSYMRKL2:GUS* and *pAeRINRK2:GUS* to assess *AeSYMRKL2* and *AeRINRK2* promoter activities in **A** non-inoculated (NI) and ORS278-inoculated roots at **B** 4 and **C** 14 days post inoculation (dpi). The number of GUS-positive transformed roots/total number of analysed transformed roots is indicated on top left. Observations were made using light stereomicroscopy and the results obtained are representative of at least three biological replicates. Scale bars: Top: 500 µm; bottom: 100 µm. **D**) Transactivation assay of *pAeSYMRKL2:GUS* and *pAeRINRK2:*GUS with HA-tagged NSP2, either in combination with NSP1 or individually with NSP2 or NIN from *A. evenia* or *M. truncatula.* Leaves agroinfiltrated with the corresponding promoter-GUS fusion alone (ctl -) and HA-tagged MtNINΔ (deletion of the DNA-binding domain) were used as negative controls. The box plots show the distribution of values obtained from individual plants (n ≥ 8 per sample), with the median (bold segment), the interquartile range shown as box from Q1 to Q3, and the minimum and maximum shown as whisker). Data are from three biological independent experiments. Different letters above the boxes indicate significant differences between the conditions, as determined by an analysis of variance (Kruskal-Wallis) and a post-hoc analysis (Dunn’s test), *P* < 0.05.

To gain further insights into the potential link between NSP2 and NIN and the expression of *AeSYMRKL2* and *AeRINRK2*, we tested whether NSP2 and NIN could activate the expression of *AeSYMRKL2* and *AeRINRK2* in heterologous conditions. Transactivation assays were performed using the *A. tumefaciens* transient transformation method in *N. benthamiana.* Well-proven *M. truncatula* HA-tagged versions of NSP2, NSP1 (acting potentially in dimerization with NSP2) and NIN, as well as a control version of NIN lacking the C-terminal DNA-binding domain (NINΔ), and *de novo* constructs generated for *A. evenia* were used in transcription assays with *AeSYMRKL2* and *AeRINRK2* promoter:*GUS* fusions (Cerri et al. 2012; Vernié et al. 2015; Guillory et al. 2024). NIN from *A. evenia* or *M. truncatula* efficiently activated the transcription of both promoter fusions, compared to control (-) and NINΔ samples (Fig. 8D). Strikingly, NSP2 together with NSP1 from *A. evenia* or *M. trucatula* efficiently activated the transcription of p*AeSYMRKL2-GUS* but not p*AeRINRK2-GUS* (Fig. 8D) compared with the control (-) and NSP2-only samples (Fig. 8D and Supplementary Figs. S33 and S34). NSP2-driven activity of NSP1 was confirmed by showing that NSP1 from *A. evenia* alone was unable to activate transcription of p*AeSYMRKL2-*GUS (Supplementary Fig. S35). Together, these data suggest that, despite their similar symbiotic spatio-temporal expression profiles, *AeSYMRKL2* and *AeRINRK2*, may be under distinct NSP2/NSP1/NIN regulatory gene networks.

## Discussion

### A potentially distinctive infection pathway in axillary root hairs of *A. evenia* underlying the Nod-independent symbiosis

Genome sequencing and transcriptome analysis of the Nod-independent *A. evenia* and Nod-dependent *A. patula* species revealed that they may operate different LRB infection pathways leading to nitrogen-fixing nodules. Through the cross-species characterization of two bradyrhizobia-responsive genes, *SYMRKL2* and *RINRK2*, we showed that these genes are expressed in the lateral root cortex and in the central infected tissue of nodules in both *Aeschynomene* species (Fig. 9). This suggests that these two genes are involved in rhizobial symbiosis in both *Aeschynomene* species. This assumption has been validated by the identification of corresponding nodulation mutants in *A. evenia*. However, this remains to be ascertained by reverse genetics in *A. patula*. Only *A. evenia* exhibits a constitutive expression of *SYMKL2* and *RINRK2* in LRB axillary root hairs (Fig. 9). There may be no coincidence that the axillary root hairs of *A. evenia* are bulbous, covered with a thick mucilage, and are massively colonised by bradyrhizobia prior to infection, unlike the elongated and thin axillary root hairs of *A. patula* that are poorly colonized by bradyrhizobia (Fig. 9). Therefore, in *A. evenia*, axillary root hairs may part of the pathway used by bradyrhizobia to infect the LRBs, playing a more central role than initially thought in initiating the Nod-independent symbiosis (Bonaldi et al. 2011; Quilbé et al. 2022b; Horta Araújo et al. 2024). However, whether the constitutive expression of *SYMKL2* and *RINRK2* in *A. evenia* axillary root hairs indicates that these latter are competent or even primed for bradyrhizobial infection remains an open question (Guillory et al. 2024). Whatever the case, *SYMKL2* and *RINRK2* are likely to be only the tip of the iceberg as they are part of a gene regulatory network, comprising well-known symbiotic genes as well as so far non-characterized genes. Deciphering the mechanisms of infection in *A. evenia* axillary root hairs requires characterizing other genes of this regulatory network. At the cellular level, it will also be important to investigate how bradyrhizobia may differentially penetrate LRBs in *A. evenia* and *A. patula* and to specify the role played by axillary root hairs.

**Figure 9.**
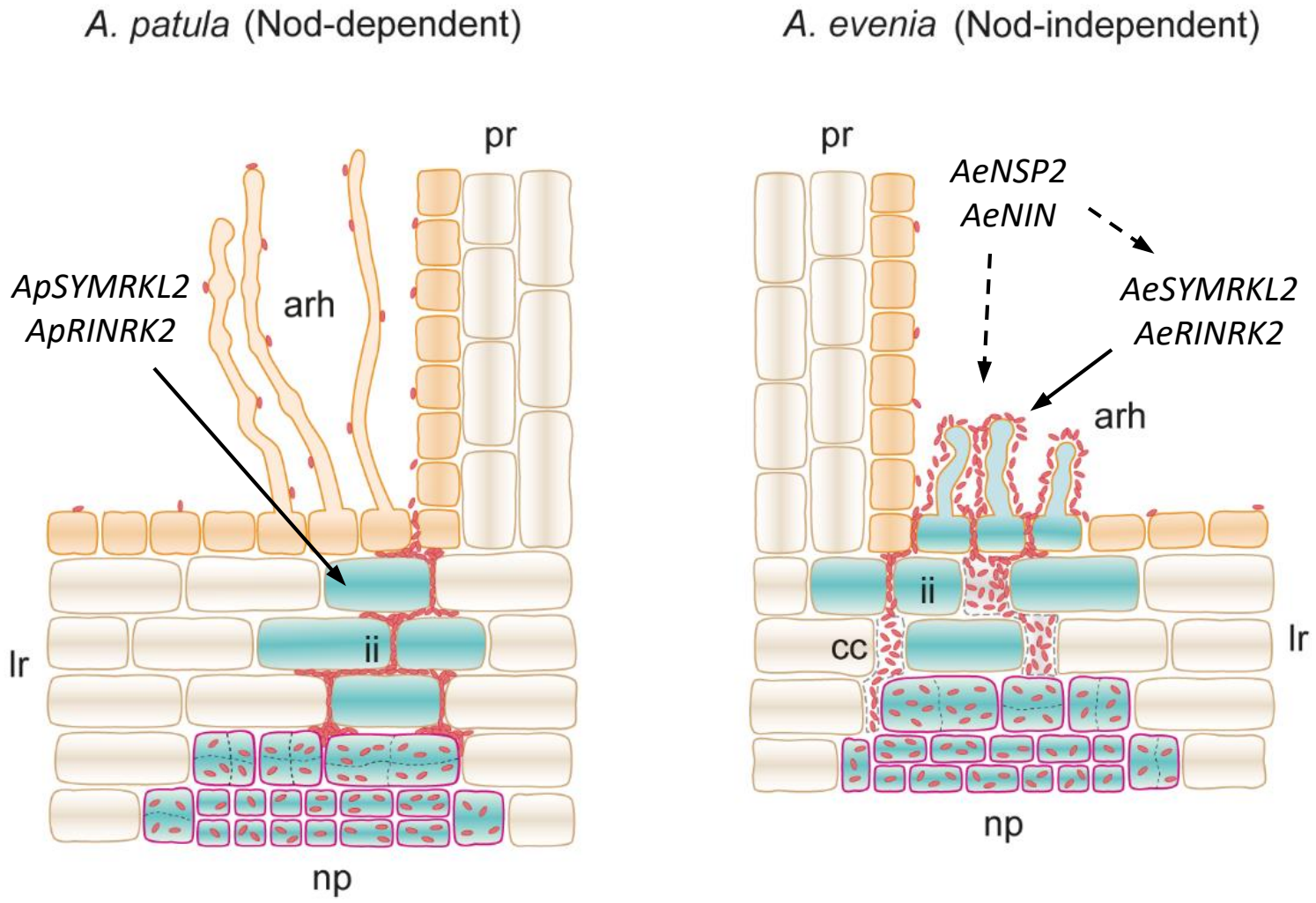
A proposed model of symbiotic gene expression associated with different bradyrhizobial infection modes in *Aeschynomene* legumes. The expression of the *SYMRLK2* and *RINRK2* receptor genes is closely linked to the infection process at the lateral root base in both *A. patula* (left) and *A. evenia* (right). In the Nod-dependent *A. patula*, these genes are expressed in the lateral root cortex during infection but not in the upper thin and elongated axillary root hairs. In contrast, these two genes are constitutively expressed in the bulbous axillary root hairs, which represent the initial bradyrhiobial colonisation site in the Nod-independent *A. evenia*. Their cortical root expression follows rhizobial infection similar to that observed in *A. patula*. In *A. evenia*, infection competency or potential priming in axillary root hairs possibly depends on the transcription factor genes *NSP2* and *NIN*. It is hypothesized that these genes mediate Nod-independent symbiosis. arh: axillary root hair; pr: primary root; lr: lateral root; ii: initial infection; cc: cortical cell; and np: nodule primordia. Drawing adapted from Horta Araújo et al. (2024).

### A potentially central role of the transcriptional regulators NSP2 and NIN in priming axillary root hairs for infection

The transcriptional regulator NSP2 balances nutrient homeostasis and symbiotic interactions with arbuscular mycorrhiza fungi and rhizobia (Liu et al. 2011; Li et al. 2022; Gao et al. 2026). In *A. evenia*, it was previously evidenced that NSP2 may have a nitrogen-dependent regulatory function in the formation of axillary root hairs at LRBs and in the expression of certain genes, although whether involvement in the latter is direct was not determined (Quilbé et al. 2022a). Here, we identified the NSP2 regulon and showed that NSP2 together with NSP1 can activate the transcription of *SYMRLK2* in *N. benthamiana* leaves (Fig. 9). This latter result is consistent with the demonstration in *M. truncatula* that NSP1 requires dimerization with NSP2 to facilitate NSP1-DNA binding and mediate the transcription of certain symbiotic genes (Wan et al., 2026; Cerri et al., 2012; Hirsch et al., 2009). Together, these data pave the way for investigating whether NSP1 and NSP2 can form a module that orchestrates the formation of axillary root hairs and/or rhizobial infection. NIN, which functions as a key regulator for rhizobial infection in legumes (Li et al. 2019), also has a strong impact on the NSP2 regulon in *A. evenia* and can activate the transcription of both *SYMRKL2* and *RINRK2* in *N. benthamiana* leaves. It needs to be demonstrated whether the two genes are direct targets of NSP2/NSP1/NIN (for *AeSYMRKL2*) or NIN (for *AeRINRK2*) to mediate expression in axillary root hairs and subsequent nodulation stages in *A. evenia*. How NSP1-NSP2 and NIN may cooperate in axillary root hairs to regulate gene expression in the NSP2 regulon also remains to be determined. While there is currently no information on the roles of NSP2 and NIN in *A. patula*, data have been obtained in peanut (*A. hypogaea*), a Dalbergioid species related to *Aeschynomene* sp., that is nodulated by bradyrhizobia producing Nod factors and develops long and thin axillary root hairs similar to *A. patula* (Peng et al. 2018; Peng et al. 2021; Bhattacharjee et al. 2022). Based on these studies, it can be hypothesized that *NSP2* is also important for axillary root hair formation in *A. patula*, but that *NIN* is not expressed in this tissue. If these predictions are confirmed by experimentation, it will raise questions about their putative role in the Nod-dependent symbiosis.

### RINRK2 and SYMRKL2 receptor and receptor-like proteins are potentially at the forefront of the infection process with bradyrhizobia in *A. evenia*

The relevance of the NSP2-NIN gene regulatory network, as inferred from transcriptomic data, has been reinforced by the identification of EMS-mutated lines for the two receptor/receptor-like -coding genes *SYMRKL2* and *RINRK2*, that exhibited reduced nodulation and infection-related expression patterns. Despite carrying causal non-sense mutations, these mutants have a mild symbiotic phenotype compared to other nodulation mutants in *A. evenia* (Quilbé et al. 2022a; Horta Araújo et al. 2025). However, *L. japonicus* mutants of the *SYMRKL1* paralogue showed aberrant infection threads without defects in nodule formation (Frank et al. 2023). Similarly, *L. japonicus* mutants of *RINRK1* exhibited alterations in infection threads formation, yet retained the ability to form nodules (Li et al. 2019). In the absence of morphological markers of infection, such as root hair curling and infection thread formation in *A. evenia*, suitable tools have yet to be developed to investigate and quantify any alterations in early infection in the *symrkl2* and *rinrk2* mutants. As *SYMRKL2* and *RINRK2* are constitutively expressed in axillary root hairs in *A. evenia*, their encoded proteins may be at the forefront of interaction with *nod*-gene lacking photosynthetic bradyrhizobia. Through their extracellular domains (Zhou et al. 2024; Zheng et al. 2025), they may directly or indirectly contribute to the perception of putative bradyrhizobial non-Nod signals. It is unclear whether they function independently or synergistically, or whether they physically interact and form a complex that exhibits a functional specificity in *A. evenia*. Lacking a functional kinase domain, SYMRKL2 (having a GPI-anchor) and RINRK2 (having a pseudokinase) may interact with other proteins to form receptor complexes as has been suggested for LjSYMRKL1 with LjSYMRK (Frank et al. 2023) and demonstrated for LjRINRK1 with the Nod factor receptors to promote infection in *L. japonicus* (Zhou et al. 2024). In *A. evenia*, AeCRK, a receptor-like kinase, and AeRLCK2, a receptor-like cytoplasmic kinase have also been identified as key for symbiosis but their genes are expressed downstream in the lateral root cortex (Quilbé et al. 2021a; Horta Araújo et al. 2025). Therefore, if they interact with AeSYMRKL2 and AeRINRK2, their symbiotic functions may not totally overlap. It is also possible that several receptor complexes intervene sequentially or mediate different processes during symbiosis inception. Addressing these issues represent a promising lead to decipher the Nod-independent symbiosis in *Aeschynomene* legumes.

## Methods

### Plant material and mutant analysis

The *Aeschynomene* lines used here include the *A. evenia* CIAT22838 reference line, which was previously inbred for genetic studies (Quilbé et al. 2021a), and the *A. patula* line CPI 052332 which was inbred for three generations for this study (Brottier et al. 2018) (Supplementary Table S1). Both species were originally provided by the International Center for Tropical Agriculture (CIAT, Colombia) (https://genebanks.cgiar.org/genebanks/ciat/). Previous studies have shown that *A. evenia* and *A. patula* are diploid (2n = 2 x = 20) with flow cytometry-estimated genome sizes of 400 Mb (1C = 0.85 pg) and 270 Mb (1C = 0.58 pg), respectively (Brottier et al. 2018).

The mutants characterized in this study (*nsp2-3*, *nin-1*, *nin-2*, *symrkl2*, and *rinrk2*) are derived from the *A. evenia* CIAT22838 line obtained via a nodulation screen of an EMS-mutagenized population (Quilbé et al. 2021a, Quilbé et al. 2022a) (Supplementary Table S13). Genetic approaches (genetic determinism and allelism tests) and sequencing approaches (Genotyping-by-Sequencing) were performed for *symrkl2* and *rinrk2* mutants as indicated (Quilbé et al. 2021a).

For seed germination, seeds were scarified with 96% v/v sulfuric acid for 25 min for *A. patula* or 40 min for *A. evenia* with stirring, before being rinsed with distilled water. The scarified seeds were incubated overnight in sterile water with agitation, to induce germination. Plant growth was conducted according to the protocols established for *Aeschynomene* sp. (Horta Araújo et al. 2025).

### Plant nodulation and nitrate treatment

Standard nodulation tests were performed using *Bradyrhizobium* ORS278 and DOA9. Analysis of the infection process was performed using derivative strains ORS278-GUS, ORS278-GFP and DO9-GFP (Giraud et al. 2007; Teamtisong et al. 2014). Bacterial and plant cultures, root nodulation, and nitrogenase enzyme activity (as measured by acetylene reduction activity - ARA assays) were conducted with minor adaptations to the published protocols (Arrighi et al. 2012). Notably, plants were grown in covered glass tubes containing liquid BNM (buffered nodulation medium) supplemented with 0.5 mM KNO_3_, except for nitrate treatments for which different KNO_3_ concentrations were used: 0, 0.5, and 5 mM. The plants were analysed 10 days after germination to study the effect of nitrate and were inoculated 10 days after germination for the nodulation tests.

Light and confocal microscopy analyses of *Aeschynomene* roots and nodules with WT or GUS and GFP-tagged *Bradyrhizobium* strains were performed as previously described (Quilbé et al. 2022a). Nodule and bacteroid endoreplications were assessed by a flow cytometry analysis (see Supplementary Note S1 for details).

### Genome sequencing

Genome sequencing was performed using a combined approach of PacBio HiFi sequencing and Omni-C chromatin conformation capture technologies.

For PacBio HiFi sequencing, frozen root tissues were collected and high-molecular-weight genomic DNA was extracted using QIAGEN Genomic-tips 500/G kit (Cat No./ID: 10262) and following the tissue extraction protocol. The DNA was quantified in a Qubit 3.0 fluorometer (Invitrogen, USA). Library preparation and sequencing were performed according to the manufacturer’s “Procedure & Checklist Preparing HiFi Libraries Using SMRTbell® Express Template Prep Kit 2.0” instructions. At each step, the DNA was quantified using the Qubit dsDNA HS Assay Kit (Life Technologies). DNA purity was tested using a Nanodrop (Thermofisher) and the size distribution and degradation assessed using the Femto pulse Genomic DNA 165 kb Kit (Agilent). Purification steps were performed using AMPure PB beads (PacBio). For each sample, 10μg of DNA was purified and then sheared at 20 kb using the Megaruptor1 system (Diagenode). After library construction using 5 µg of the sample, a nuclease treatment was performed using «SMRTbell Enzyme Clean up kit 2.0». Size selection was performed using a 12kb cutoff on the BluePippin Size Selection system (Sage Science) with the “0.75% DF Marker S1 6-10 kb vs3 Improved Recovery” protocol. Using the Binding kit 2.2 kit and the sequencing kit 2.0, the primer V5 annealed and polymerase 2.2 bounded library was sequenced by diffusion loading with the adaptive loading method onto 2 SMRTcells for *A. evenia* DNA and 1 SMRTcell for *A. patula* DNA on the Sequel2 instrument at 100pM for each with a 2 hours pre-extension and a 30 hours movie.

The Omni-C libraries were prepared using isolated nuclei as the starting material. The nuclei were obtained from 1g of leaves, using an established method (Workman et al. 2018). Half of these nuclei obtained were then prepared using the Dovetail Omni-C™ Kit following the manufacturer’s protocol. Briefly, the chromatin was fixed within the nucleus, digested with DNase I, and then extracted. The chromatin ends were then repaired and ligated to a biotinylated bridge adapter, after which proximity ligation of the adapter containing ends was performed. After proximity ligation, the crosslinks were reversed and the DNA was purified from the proteins. The purified DNA was then treated to remove any biotin that was not internal to the ligated fragments. Sequencing libraries were generated using Illumina-compatible adapters. Biotin-containing fragments were isolated using streptavidin beads prior to PCR enrichment of the library. The libraries were sequenced on an Illumina NovaSeq6000 platform to generate 2 x 150 bp paired-end reads.

### Genome estimation, assembly and scaffolding

Genome profiling was performed reads using Jellyfish software v2.3.0 by *k*-mer counting with a *k*-mer length of 21 (Zhang et al. 2011) for HiFi reads. Genomic characteristics (genome heterozygosity, repeat content and genome size) were estimated from the sequence reads using the GenomeScope 2.0 online portal (Ranallo et al. 2020). The parameters were set to a ploidy of 2, with the maximum and average k-mer coverages for polyploid genomes both set to -1.

Primary contig assembly was performed using Hifiasm v0.17.4 (Cheng et al. 2021). Phasing was achieved by providing to the assembler HiFi reads and Omni-C reads. For contaminant filtration and quality control, scaffolds were partitioned into 5 kb windows using SeqKit v0.16.0 (Shen et al. 2016). These windows were aligned against the NR database using Diamond v2.0.8 (Buchfink et al. 2021) for taxonomic assignment. Bacterial and other non-plant contigs were identified and removed. Additional filtration discarded contigs shorter than 50 kb with a depth below one-third of the average genomic coverage. The reconstructed bacterial genomes were evaluated for completeness and contamination using CheckM 1.2.2 (Parks et al. 2015).

Hi-C-based scaffolding was performed using the Juicer v1.6 pipeline (Durand et al. 2016a) with BWA v0.7.17 (Li et al. 2009) for alignment. Contigs were scaffolded using 3D-DNA v529ccf4 (Dudchenko et al. 2017). Structural errors were manually corrected using Juicebox v1.11.08 (Durand et al. 2016b). The most complete haplotype was used to fill gaps in the corresponding chromosomes of the other haplotype. Finalized scaffolds were generated using the 3D-DNA post-review script. The scaffolds of the *A. patula de novo* assembled genome and of the *A. evenia* resequenced genome were ordered and oriented according to the initial *A. evenia* v1 reference genome (GCA_013621005.1) using Minimap2 v2.24 (Li et al. 2018) and visualized with DGenies (Cabanettes et al. 2018).

Assembly completeness was evaluated using BUSCO v5.4.4 (Manni et al. 2021) against the embryophyta_odb10 database. Summary plots were generated using *generate_plot.py*. Assembly statistics were calculated using QUAST v5.0.2 (Gurevich et al. 2013) and *k*-mer spectra and assembly consistency were assessed using KAT v2.4.1 (Mapleson et al. 2017). The chloroplasts and mitochondrial genomes were assembled separately (Supplementary Note S2).

### Genome annotation

To identify known and novel repetitive elements for each *Aeschynomene* genome, a *de novo* repeat library was generated using RepeatModeler v2.0.3 (Flynn et al. 2020) with the -LTRStruct parameter. Repeat sequences were predicted and masked with RepeatMasker v4.1.2-p1 (Tarailo et al. 2009). Telomeric motifs (CCCTAAA and TTTAGGG) were identified in 2 kb windows using SeqKit v0.16.0 (Shen et al. 2016).

For gene annotation, a genome with soft-masked repetitve sequences was used. RNA-seq data, obtained for *A. evenia* and *A. patula*, were aligned to the soft-masked assembly using Hisat2 v2.2.1 (Kim et al. 2019) and Samtools v1.16.1 (Danecek et al. 2021). Gene models were predicted by combining the results of BRAKER v3.0.3 (Gabriel et al. 2024) (which incorporates RNA-seq and protein evidence) and Helixer v0.3.1 (Smith et al. 2023) (wich uses land plant models). Transcript IDs were standardized using TSEBRA v1.1.1 (Gabriel et al. 2021). Annotations were merged and processed using agat_sp_complement_annotations.pl from AGAT v1.0.0 (Dainat et al. 2025). Manual curation of genes was performed with Gene ADD_GENE_NAME_HERE being duplicated manually based on the master list of symbiotic genes and RNAseq support when wrongfully or not predicted. Protein sequences were translated using EMBOSS v6.6.0 (Rice et al. 2000). The functional annotation of protein coding-genes was conducted via the FA-nf pipeline (Vlasova et al. 2021), implemented in Nextflow v21.04.1 (Di Tommaso et al. 2017), and integrating BLAST v2.10.1 (Altschul et al. 1990), InterProScan v5.48-83.0 (Jones et al. 2014), and KofamScan v1.2.0 (Aramaki et al. 2020). To complete the genome annotation, ribosomal RNAs were predicted using the RNAmmer v1.2 (Lagesen et al. 2007), and transfer RNAs were identified with tRNAscan-SE v2.0.2.

Genomic features, including gene and repeat densities, were visualized using Circos v0.69-9 (Krzywinski et al. 2009). Cross-species gene colinearity was detected with bloc of synteny of 1. To facilitate comparative gene analyses, we provided gene correspondence tables between the *A. evenia* annotated genomes v1 and v2, and with the annotated *A. patula* genome (Supplementary Data Sets S13 and S14).

### Species tree reconstruction and Orthogroup inference

Genomic data for 16 legume species were downloaded from various sources : *Arachis duranensis* V14167 (v1), *A. hypoagaea* Tifrunner (v2), *A. ipaiensis* K30076 (v1), *Cajanus cajan* ICPL87119 (v2), *Chamaecrista fasciculata* Golden cassia MN87 (v1), *Cicer arietanum* CDC Frontier (v3), *Dalbergia odorifera* (v1), *Faidherbia albida* (v1), *Glycine max* Wm82 (v5), *Lotus japonicus* MG-20 (v3), *Lupinus albus* Amiga (v1), *Lupinus angustifolius* Tanjil (v2), *Medicago truncatula* A17 (r5), *Mimosa pudica* (v1), *Phaseolus vulgaris* G19833 (v2), and *Vigna angularis* Gyeongwon (v3) (Supplementary Table S9).

Groups of orthologous genes (orthogroups) were inferred for *A. evenia*, *A. patula* and 16 other legume species using OrthoFinder v2.5.5 (Emms et al. 2019), with the ‘-diamond_ultra_sens -M msa` options selected to increase orthogroup accuracy. The resulting set of orthogroups were then refined by replacing the species tree inferred by Orthofinder with the robust species tree obtained using BUSCO genes (Supplementary Note S3). All orthogroups inferred at the root of the tree were extracted for subsequent analysis.

### Symbiotic gene analysis

Symbiosis-related genes were compiled based on previous studies in *A. evenia*, *M. truncatula* and *L. japonicus*. The corresponding protein sequences were retrieved from the orthogroups generated using OrthoFinder for the two *Aeschynomene* taxa and the 16 other legume species. Putative synonyms, descriptions and correspondences of *A. evenia* and *A. patula* symbiotic genes were assigned by employing these orthogroups to infer orthologous relationships with genes from other annotated genomes. This was followed by manual curation of descriptions (Supplementary Data Set S1).

Homologous proteins for SYMRKL and RINRK phylogenetic tree reconstructions, were retrieved from OrthoFinder-generated orthogroups (Supplementary Files S1 and S2). A total of 24 SYMRKL sequences and 32 RINRK sequences were quality-checked and used for phylogenetic reconstruction. The sequence alignment, phylogenetic analysis, tree visualisation and annotation were performed as previously described (Horta Araújo et al. 2024), except support values were determined using 5,000 iterations of the ultrafast bootstrap approximation (UFboot) (Hoang et al. 2018).

### RNA sequencing and data analysis

RNA was extracted from root material using the RNeasy Plant Mini Kit (Qiagen) and treated with DNAse I (RNAse-Free DNAse set, Qiagen). The RNA was purified using the RNeasy Min Elute Cleanup Kit (Qiagen), according to the manufacturer’s protocol, and checked for quality using an Agilent Bioanalyzer (Agilent, USA). RNA material was generated in 3 or 4 biological replicates of 5 plants/replicate for the different samples. RNA-seq libraries were prepared according to Illumina’s protocols using the Illumina TruSeq Stranded mRNA sample prep kit to analyze mRNA. Briefly, mRNA was isolated using poly-T beads. Then, the RNA was fragmented to generate double stranded cDNA, to which adaptors were ligated for sequencing. Eleven cycles of PCR were applied to amplify the libraries. Library quality was assessed using an Advanced Analytical Fragment Analyzer (Agilent) and libraries were quantified by QPCR using the Kapa Library Quantification Kit (Roche, KK4824) on aQuantStudio 6 device (Applied Biosystems, ThermoFisher Scientific). RNA-seq experiments were performed on an Illumina NovaSeq 6000 using a paired-end read length of 2×150 bp with the Illumina NovaSeq 6000 sequencing kits.

The raw fastq files were processed into clean reads and the subsequent RNA-seq datasets of *A. evenia* and *A. patula* were mapped to their respective genomes using the nf-core/rnaseq pipeline (Patel et al. 2024). Read counts were obtained for the *A. evenia* and *A. patula* transcriptomes at the gene level. Gene expression levels were normalized and principal component analysis (PCA), and identification of differentially expressed genes (DEGs, with absolute log2(Fold Change) > 2 and False Discovery Rate (FDR) < 0.01) were performed using the Diane pipeline (Cassan et al. 2021). Heatmaps were generated with the R package “pheatmap” (RCoreTeam 2017). Expression values were log-transformed using log2(x + 1). For the specific analysis of *NSP2*, the list of 127 DEGs with an FC >2 is referred as “*NSP2*-dependent gene list” from which the “*NSP2* symbiotic gene list” is derived, containing the subset of symbiosis-related genes (Supplementary Data Set S7). *A. evenia-A. patula* orthologous relationships for the remaining genes of the “*NSP2*-dependent gene list” were inferred from the OrthoFinder data.

For the clustering analysis of co-expressed genes during nodulation kinetics in *A. evenia* and *A. patula*, gene expression levels were normalized (TMM) and genes were clustered based on their respective transcriptomic evolution profiles. The four replicates for each gene were merged by averaging the normalized gene expressions at each of the seven time points (corresponding to days 0, 2, 3, 5, 7, and 14). The obtained data consisted of a (*p* × 7)-data table in which *p* is the number of genes (*p* = 24,426 for *A. evenia* and 24,448 for *A. patula*). The data were used to obtain the relative transcriptomic profiles of each gene (the value of a given gene at each time step is the ratio of its expression to its total expression during the nodulation kinetics) (Rau et al. 2018). Clustering was then performed using the R/Bioconductor package coseq (Godichon et al. 2018). The k-means algorithm, which is based on the log CLR transformation of profiles was used to cluster the genes, with no other normalization option applied to the ‘coseq’ function. The number of clusters varied from 2 to 15, and the final number was selected using the slope heuristic (Baudry et al. 2012) as implemented in the R package capushe. Other models were tested within coseq (other transformations and Gaussian mixtures) but these did not produce satisfactory results.

Inference of the gene regulatory network for *NSP2* and *NIN* was performed based on data coming from the four RNAseq datasets obtained for *A. evenia* (described in Supplementary Note 4): nodulation kinetics, nitrogen concentration, *nsp2* mutant, and *nin* mutants.

### Cloning and plasmid construction

The genes and promoter regions were either synthesized by GeneCust (www.genecust.com) or amplified using high-fidelity Taq Phusion DNA polymerase (New England Biolabs) and PrimeSTAR Max DNA polymerase (Takara). All constructs were verified by restriction enzyme digestion followed by Sanger sequencing. The primer sequences used for PCR amplification and cloning are listed in Supplementary Table 16. Plasmids were constructed using GoldenGate cloning with the NEBBridge® Golden Gate Assembly kit (BSAI-HF® v2; www.neb.com). Detailed information on the constructs obtained and used is available (Supplementary Note S5 and Supplementary File S3).

Different *E. coli* strains were used for molecular cloning or protein expression : Dh10b (ThermoFisher Scientific), TOP10 (ThermoFisher Scientific), XL10-Gold (Agilent) and Rosetta/DE3 (Novagen Sigma-Aldrich). The final constructs were electroporated into *Agrobacterium rhizogenes* ARqua1 cells to transform *Aeschynomene* hairy roots (Quilbé et al. 2021a) or into *Agrobacterium tumefaciens* strains GV3101, GV3103, and LBA4404 VirGN54D for transient expression in *N. benthamiana* leaves. *E. coli* and *Agrobacterium* strains were cultured in LB medium at 37°C and 28°C, respectively, appropriate antibiotics were added when required.

### Analysis of complementation and promoter-GUS of *Aeschynomene* transformed hairy roots

Hairy root transformation using the *A. rhizogenes* strain ARquaI was performed on *A. evenia* by inoculating freshly sectioned radicles, as previously described (Quilbé et al. 2021a). A stab inoculation method was developed for *A. patula* with fully details described (Supplementary Note S6).

For the functional complementation experiments, the *symrkl2* and *rinrk2* mutants of *A. evenia* were transformed using the ARqua1 strain containing either an empty vector or the relevant promoter-CDS construct in pCambia2200DsRED. The plants were cultured and selected for transformed roots. These were inoculated with the *Bradyrhizobium* strain ORS278 and analysed for nodulation as previously described (Horta Araújo et al. 2025).

To analyse promoter-GUS expression, the ARqua1 strain carrying the pCambia2200DsRED vector with promoter-GUS fusion was used to transform either *A. evenia* or *A. patula*. Plants that developed transformed roots were selected, and promoter activity was analyzed in noninoculated roots and at various times after inoculation with the relevant *Bradyrhizobium* strain. Untransformed WT seedlings were used as a negative control. Whole roots and 42-μm-thick nodule sections were stained with X-Gluc for subsequent macroscopic and microscopic analysis as previously detailed (Horta Araújo et al. 2025).

### Receptor analysis

The AeSYMRKL2 and AeRINRK2 protein domains were identified and annotated using InterProscan (http://www.ebi.ac.uk/interpro/). The GPI anchor of AeSYMRKL2 predicted using PredGPI (GPI-anchor Predictor - http://busca.biocomp.unibo.it/predgpi).

The subcellular localisation of AeSYMRKL2 and AeRINRK2 proteins in *N benthamiana* leaves, alongside the control plasma-membrane localised receptors MtNFP and MtLRRII.1, was investigated through the cultivation of *N. benthamiana* plants transformed with *A. tumefaciens* LBA4404 VirGN54D and microscopic analysis was performed as recently described (Horta Araújo et al. 2025).

Microsomal fraction preparation and phospholipase treatment of AeSYMRKL2 were performed following the protocol described (Fliegmann et al. 2011). Microsomes (250 μg) were treated with phosphatidylinositol-specific phospholipase C (PIPLC; 1.5 U/mL, Invitrogen, P6466) in a digestion buffer (20 mM Tris-HCl, pH 7.5) at 37°C for 2 hours. After enzymatic treatment, the microsomal samples were centrifuged at 100,000 × g for 30 min at 4°C to separate the supernatant and pellet fractions. Both fractions were solubilized in 2X Laemmli buffer by boiling at 95°C for 5 min. Antibodies against H+ATPases are described in Maudoux et al. (2000).

*In vitro* phosphorylation assays using AeRINRK2 and AeCRK kinase domains fused to GST were performed as previously described (Horta Araújo et al. 2025)*. In planta* phosphorylation of AeRINRK2 and AeCRK (WT and kinase inactive variant, AeCRK^G359E^) fused to YFP was assessed as previously described (Quilbé et al. 2022a; Horta Araújo et al. 2025).

### Transactivation assays

Transient expression assays were performed in *N. benthamiana* leaves infiltrated with *A. tumefaciens* GV3103 strains carrying either the p*AeSYMRKL2:GUS* or p*AeRINRK2:GUS* constructs. These were infiltrated either alone or alongside with GV3101 strains harboring p*35S:HA-NSP2*, p*35S:HA-NSP1*, p*35S:HA-NIN* or p*35S:HA-MtNINΔ* (deletion of the DNA-binding domain) transcription factor constructs from either *A. evenia* or *Medicago truncatula* as previously described (Cerri et al. 2012; Guillory et al., 2024).

Assays were performed as described in the following (Guillory et al. 2024): *A. tumefaciens* strains grown overnight at 28 °C in LB medium containg the appropriate antibiotic. The cultures were harvested and resuspended in Agromix (10 mM MgCl2, 10 mM MES/KOH pH 5.6 and 150 μM Acetosyringone Sigma-Aldrich in DMSO) and kept in the dark at room temperature for at least 2h. Equal volumes of *A. tumefaciens* cultures (OD_600_ = 0.25) were used to co-infiltrate the third leaves of 3-week-old *N. benthamiana* plants, which were grown at 21 °C in a growth chamber (16-h photoperiod and a light intensity of 70 µE/s/m2). Leaf discs were collected 43 hours post-infiltration and subjected to histochemical GUS assays directly for approximately 4 to 10h, depending on the reporter construct. Alternatively, the discs were stored at −70°C prior to protein extraction for Western-blot or fluorimetric GUS assays.

Enzymatic GUS fluorimetric assays of *N. benthamiana* leaf discs were performed as previously described (Cerri et al. 2012): the tissues were ground using an MM400 grinder (Retsch) and homogenised in GUS extraction buffer. Then, 1 μg of total protein extract was used for the enzymatic reactions at 37 °C using 1 mM of the 4-MUG substrate (4-Methylumbelliferyl-β-Dglucuronidehydrate, Biosynth M-5700) substrate. GUS activity was measured using a FLUOstar Omega 96 microplate reader (BMG LABTECH, France) through quantification of the fluorescence of 4-MU (4-Methylumbelliferone, Sigma M1508) reaction product. To ensure the correct production of the assessed transcription factors, their HA-tagged versions were analysed by Western blot analyses (Supplementary Note S7).

### Statistical analysis and plots

Data analysis and graph generation were conducted with the R package ggplot2 (Wickham et al. 2016). Statistical evaluations were performed using the Kruskal-Wallis test, followed by Dunn’s post hoc test for multiple comparisons (Kruskal and Wallis 1952; Dunn 1964).

## Supporting information

Supplementary Data Sets S1-17

Supplementary Data Set S18

## Accession numbers

Supplementary Sequence information used in this article can be found in Supplementary Files. Gene accession numbers are *AeNIN* (Aeseve07g00080), *AeNSP2* (Aeseve08g10250), *AeRINRK2* (Aeseve01g17720), and *AeSYMRKL2* (Aeseve05g34620).

## Supplementary Data

**Supplementary Figure S1.** Ecology, morphology and nodulation of *A. evenia* and *A. patula* in the field.

**Supplementary Figure S2.** Root nodulation properties of *A. evenia* and *A. patula*.

**Supplementary Figure S3.** Estimation of genome size, heterozygosity and repeat content in *A. evenia* and *A. patula* using *k*-mer distribution (k = 21).

**Supplementary Figure S4.** Omni-C assisted assembly of *A. patula* pseudomolecules.

**Supplementary Figure S5.** Omni-C assisted assembly of *A. evenia* pseudomolecules.

**Supplementary Figure S6.** Genomic collinearity analysis of the two *A. evenia* genome assemblies.

**Supplementary Figure S7.** Benchmarking Universal Single-Copy Orthologs (BUSCO) assessments of genome assemblies.

**Supplementary Figure S8.** Detection of the seven-base telomeric repeats on *A. evenia* pseudomolecules.

**Supplementary Figure S9.** Detection of the seven-base telomeric repeats on *A. patula* pseudomolecules.

**Supplementary Figure S10.** Benchmarking Universal Single-Copy Orthologs (BUSCO) assessments of gene annotations in *A. evenia* and *A. patula*.

**Supplementary Figure S11.** Phylogenetic tree of selected Fabaceae species.

**Supplementary Figure S12.** Nodulation kinetics in *A. evenia*.

**Supplementary Figure S13.** Nodulation kinetics in *A. patula*.

**Supplementary Figure S14.** Flow cytometry analysis of bacterial differentiation in *A. evenia* and *A. patula* nodules.

**Supplementary Figure S15.** Flow cytometry analysis of root and nodule nuclei in *A. evenia* and *A. patula*.

**Supplementary Figure S16.** Principal Component Analysis (PCA) for the nodulation samples in RNAseq.

**Supplementary Figure S17.** Quality of coexpression groups during nodulation in *A. evenia*.

**Supplementary Figure S18.** Quality of coexpression groups during nodulation in *A. patula*.

**Supplementary Figure S19.** Principal Component Analysis (PCA) for *A. evenia nsp2* and *nin* mutant samples in RNAseq.

**Supplementary Figure S20.** Principal Component Analysis (PCA) showing the effect of nitrate on *A. evenia* and *A. patula* in RNAseq.

**Supplementary Figure S21.** Flow cytometry analysis of bacterial differentiation in the *A. evenia* WT and *nin-1* mutant.

**Supplementary Figure S22.** Flow cytometry analysis of root and nodule nuclei in the *A. evenia* WT and *nin-1* mutant.

**Supplementary Figure S23.** Hierarchical clustering of *NSP2*-dependent genes from the *nsp2* mutant vs WT in non-inoculated conditions and *nin* mutants vs WT in inoculated conditions with the *Bradyrhizobium* strain ORS278.

**Supplementary Figure S24.** Phylogenetic relationships of SYMRKL and RINRK families in legumes.

**Supplementary Figure S25.** Expression of the *SYMRKL2* and *RINRK2* genes in *A. evenia* and *A. patula*.

**Supplementary Figure S26.** Identification of *symrkl2* and *rinrk2* mutant allele by Mapping-by-Sequencing.

**Supplementary Figure S27.** Axillary root hair development and colonization of WT, *symrkl2* and *rinrk2* mutants.

**Supplementary Figure S28.** Functional complementation of *symrkl2* and *rinrk2* mutants.

**Supplementary Figure S29.** Subcellular localization of AeSYMRKL2 and AeRINRK2.

**Supplementary Figure S30.** Sequence alignment of RINRK and related kinases with typical and atypical kinase domains.

**Supplementary Figure S31.** AeRINRK2 and AeCRK kinase activities *in vitro*.

**Supplementary Figure S32.** Impact of *AeNSP2* and *AeNIN* on *AeSYMRKL2* and *AeRINRK2* expression.

**Supplementary Figure S33.** Transactivation assay of p*AeRINRK2:GUS* and p*AeSymRKL2:GUS*.

**Supplementary Figure S34.** Western blot showing the accumulation of 3x HA-tagged proteins in *N. benthamiana* cells infiltrated with *A. tumefaciens*.

**Supplementary Figure S35.** AeNSP1 alone does not transcriptionally activate p*AeSYMRKL2:GUS*.

**Supplementary Table S1.** Information on the *Aeschynomene* species used in this study.

**Supplementary Table S2.** PacBio Hi-Fi, Omni-C, and Nanopore sequencing data for *Aeschynomene* species.

**Supplementary Table S3.** Genome assembly statistics for *Aeschynomene* species.

**Supplementary Table S4.** Pseudomolecules length data statistics for *Aeschynomene* species.

**Supplementary Table S5.** Gene prediction statistics for *Aeschynomene* species.

**Supplementary Table S6.** Statistics of protein-coding genes in *Aeschynomene* species.

**Supplementary Table S7.** Statistics of identified non-coding RNAs in *Aeschynomene* species.

**Supplementary Table S8.** Organization of repetitive sequences in *Aeschynomene* genomes.

**Supplementary Table S9.** Legume species used for the OrthoFinder analysis in legumes.

**Supplementary Table S10.** Statistics of the OrthoFinder analysis in legumes.

**Supplementary Table S11.** Summary statistics of RNA-Seq for the nodulation kinetics in *A. evenia* and *A. patula*.

**Supplementary Table S12.** Summary statistics of gene clusters obtained with Capushe for the nodulation kinetics in *Aeschynomene* species.

**Supplementary Table S13**. *Aeschynomene evenia* nodulation mutants used in this study.

**Supplementary Table S14.** Summary statistics of RNA-Seq for *nsp2* and *nin* mutants in *A. evenia*.

**Supplementary Table S15**. Summary statistics of RNA-Seq for nitrate effect in *A. evenia* and *A. patula*.

**Supplementary Table S16.** Primer sequences used for PCR amplification and cloning.

**Supplementary Data Set S1.** List of symbiotic genes investigated in *A. evenia* and *A. patula*.

**Supplementary Data Set S2.** Gene ortholog groups (OG) obtained by OrthoFinder.

**Supplementary Data Set S3.** Gene clusters and normalized gene expression profiles during nodulation kinetics in *A. evenia*.

**Supplementary Data Set S4.** Gene clusters and normalized gene expression profiles during nodulation kinetics in *A. patula*.

**Supplementary Data Set S5.** Normalized expression levels during nodulation kinetics of selected symbiotic genes in *A. evenia*.

**Supplementary Data Set S6.** Normalized expression levels during nodulation kinetics of selected symbiotic genes in *A. patula*.

**Supplementary Data Set S7.** DEGs comparing root samples of nsp2-3 mutant with root samples of *A. evenia* WT.

**Supplementary Data Set S8.** Normalized expression levels of genes of the “NSP2 whole gene list” in the *nsp2-3* and WT roots.

**Supplementary Data Set S9.** Normalized expression levels of genes of the “NSP2 whole gene list” for nitrate effect in *A. evenia*.

**Supplementary Data Set S10.** Normalized expression levels of orthologous genes of the “NSP2 whole gene list” for nitrate effect in *A. patula*.

**Supplementary Data Set S11.** Normalized expression levels of genes of the “NSP2 whole gene list” in *nin* mutants and *A evenia* WT.

**Supplementary Data Set S12.** Targets genes of NSP2 and NIN identified with the Gene Regulatory Network Analysis.

**Supplementary Data Set S13.** Gene correspondance between *A. evenia* genomes v2 and v1.

**Supplementary Data Set S14.** Gene correspondance between *A. evenia* and *A. patula*.

**Supplementary Data Set S15.** Genomic sequence data for *Aeschynomene* spp.

**Supplementary Data Set S16.** RNASeq data for *A. evenia*.

**Supplementary Data Set S17.** RNAseq data for *A. patula*.

**Supplementary Data Set S18.** Sources Data.

**Supplementary File S1.** *SYMRKL* sequences used for the analysis presented in Supplementary Figure S26.

**Supplementary File S2.** *RINRK* sequences used for the analysis presented in Supplementary Figure S26.

**Supplementary File S3.** Sequences synthesized for *AeSYMRKL2* and *AeRINRK2*.

**Supplementary Note S1.** Plant nodulation and nitrate treatment.

**Supplementary Note S2.** Genome estimation, assembly and scaffolding.

**Supplementary Note S3.** Species tree reconstruction and Orthogroup inference.

**Supplementary Note S4.** RNA sequencing and data analysis.

**Supplementary Note S5.** Cloning and plasmid constructions.

**Supplementary Note S6.** Analysis of complementation and promoter-GUS of *Aeschynomene* transformed hairy roots.

**Supplementary Note S7.** Transactivation assays.

## Acknowledgements

We thank Eric Giraud (IRD) for critical reading of the manuscript, Robin Duponnois (IRD) for providing support to the project. This work benefited from the expertise and facility of different platforms. High molecular weight DNA extraction was performed by CNRGV-Plant Genomic Center (Université de Toulouse, INRAE, CNRGV, Castanet Tolosan, France - doi: 10.15454/1.5572367923221042E12 - https://cnrgv.toulouse.inrae.fr/). Pacbio HiFi, Dovetail-Omni-C and RNAseq was performed in collaboration with the GeT core facility, Toulouse, France (GeT, https://doi.org/10.15454/1.5572370921303193E12 - https://get.genotoul.fr/la-plateforme/get-plage/), supported by France Génomique National infrastructure (ANR-10-INBS-09). Computing was performed thanks to the GenoToul bioinformatics facility (http://bioinfo.genotoul.fr/). The project also benefited from Imagerie-Gif core facility (https://www.i2bc.paris-saclay.fr/bioimaging/) supported by I’Agence Nationale de la Recherche (FBI ANR-24-INBS-0005 (BIOGEN); SPS ANR-17-EUR-0007, EUR SPS-GSR) and with financial support from ITMO Cancer of Aviesan and INCa on funds administered by Inserm.

## Author contributions

J.F.A. coordinated the work. J.F.A., C.K., N.H.A., B.L., F.d.C.N., N.V. and J. K. designed experiments. N.H.A. undertook the mutant characterization and the functional analysis of receptor genes. M.P. produced DNA and RNA material for *Aeschynomene* sp. C.L.R, C.I. and S.V. performed DNA and RNA sequencing. M.R., H.C, C.H., N.V. and C.K. conducted bioinformatics and statistical analyses. J.F.A. analysed the transcriptional data. C.P.L. produced the heatmaps, to which A.G. contributed. M.E.B. and J.K. performed genomic analyses. N.N. conducted microscopy analyses, M.B. and K.M. produced the flow cytometry data. D.L., J.C., and B.L. performed the biochemical analyses. L.F. and F.d.C.N. conducted the transactivation assays. F.F.M. participated to photo taking in Madagascar. C.P.L., L.A., J.Q., M.R., F.G. and M.P. contributed to different experiments and provided their assistance for the achievement of the project. J.F.A. and N.H.A. wrote the paper, with input from other authors. All the authors read and approved the manuscript.

