## Supplementary Figures for "Comparative transcriptomics in *Aeschynomene* legumes suggests a distinct rhizobial infection underlying Nod-independent symbiosis"

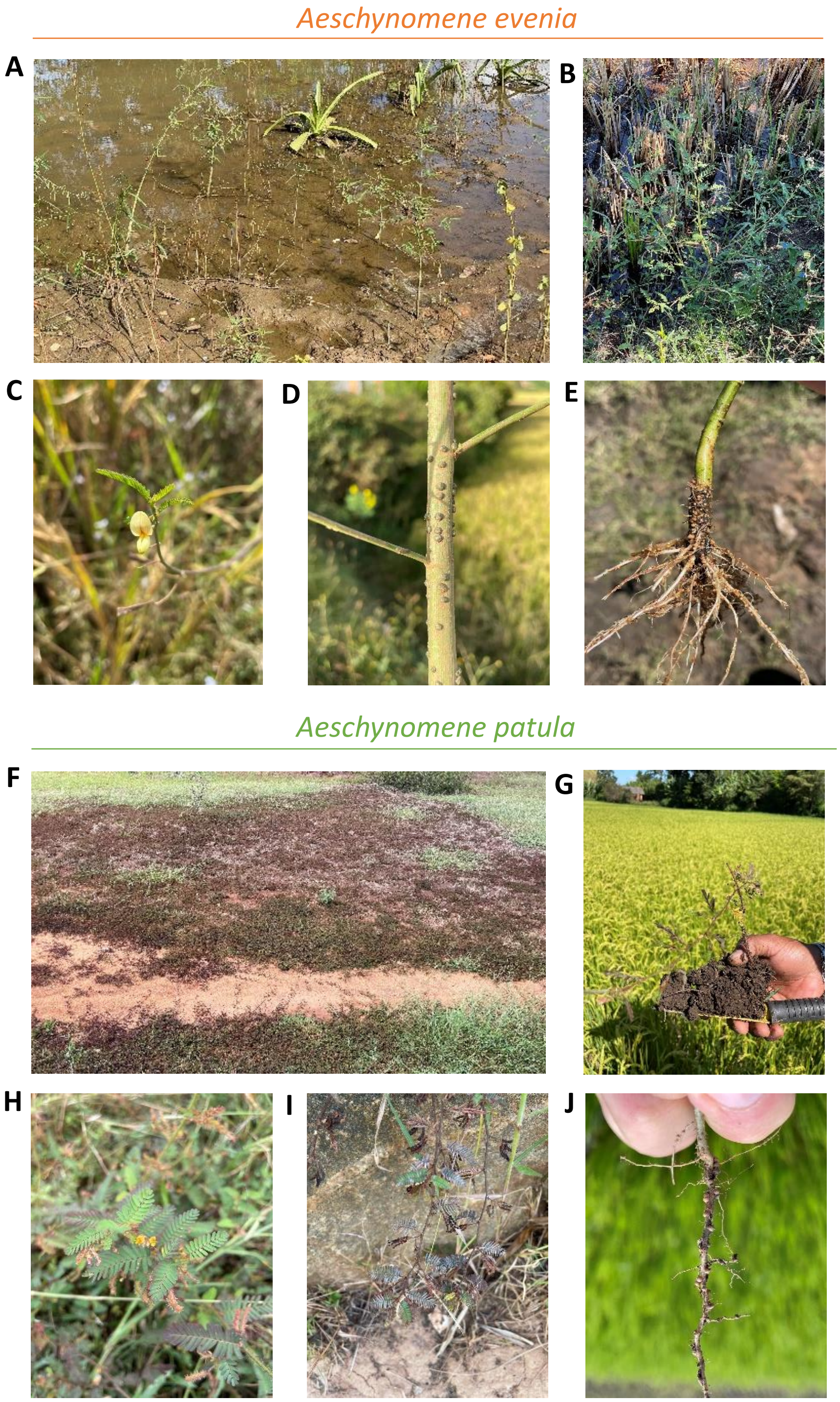


**Supplementary Figure S1.** Ecology, morphology and nodulation of *A. evenia* and *A. patula* in the field. (Supports Figure 1A). **A-E)** *A. evenia*: habitat in marshes (**A**) and ricefields (**B**), plant axis bearing a flower and a pod (**C**), stem nodules (**D**), and root nodules (**F**). **F-J)** *A. patula*: habitat in open dry land (**F**) and ricefield margins (**G**), plant axis bearing flowers (**H**), plant axis bearing pods (**I**), and root nodules (**J**). Pictures were taken in Madagascar (Manantsoa et al. 2024).

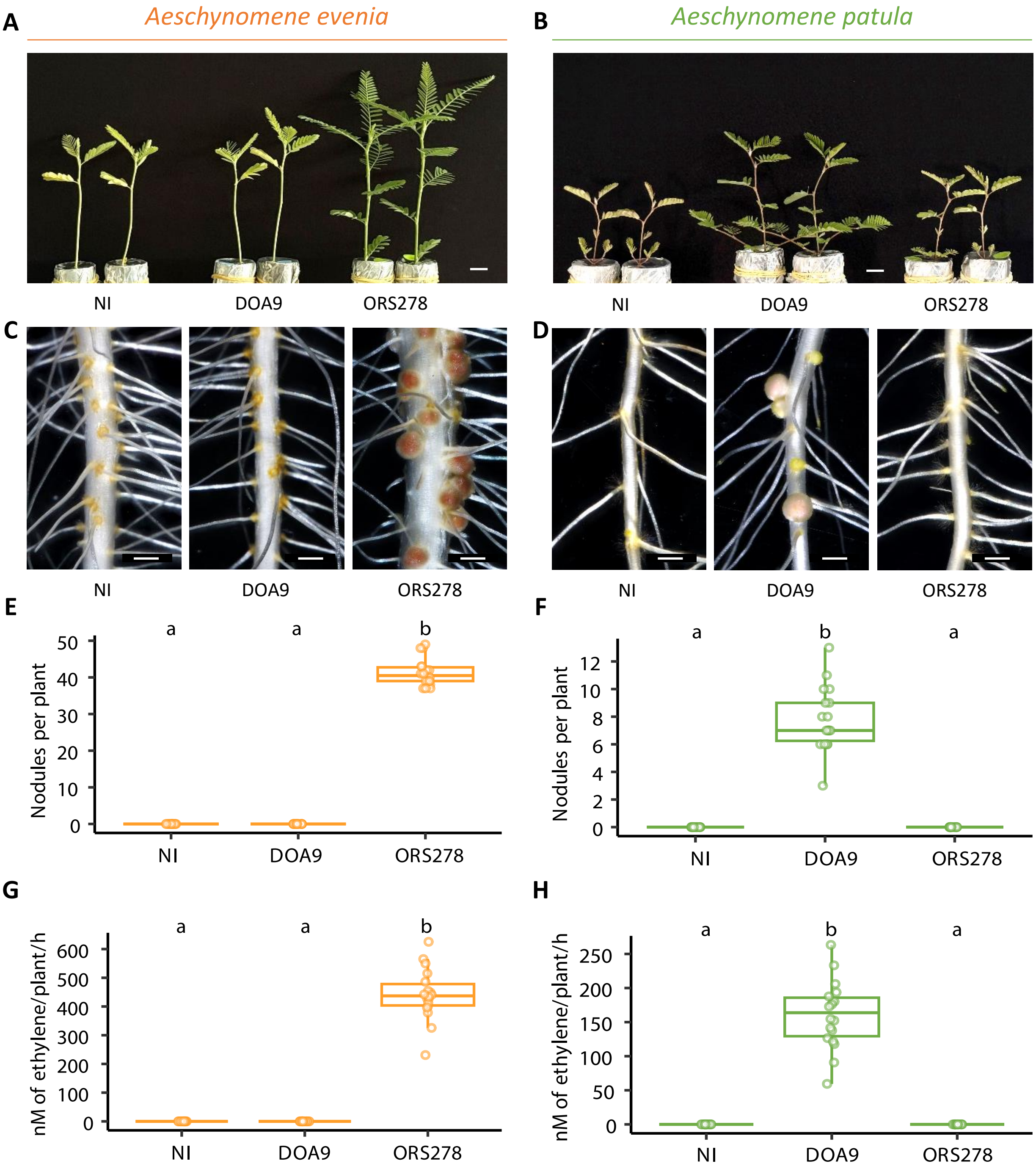



**Supplementary Figure S2.** Root nodulation properties of *A. evenia* and *A. patula*. (Supports Figure 1A). **A-B**) Comparison of the growth of the *A. evenia* and *A. patula* plants that were either non-inoculated (NI) or inoculated with *Bradyrhizobium* DOA9 and ORS278 at 14 dpi. Scale bar: 1000 mm. **C-D**) *A. evenia* and *A. patula* roots, non-inoculated (NI) or inoculated with *Bradyrhizobium* DOA9 and ORS278 at 14 dpi. Scale bar: 1000 µm. **E-F**) Number of nodules per plant for *A. evenia* and *A. patula*, respectively, at 14 dpi. **G-H**) Acetylene-reduction activity (ARA) in *A. evenia* and *A. patula* plants respectively, at 14 dpi. Box plots show the distribution of values obtained from individual plants (n = 18), with the median shown as bold segment, the interquartile range shown as box from Q1 to Q3, and the minimum and maximum shown as whiskers. The experiment was conducted in three biological replicates. Different letters indicate significant differences between conditions as determined by analysis of variance (Kruskal-Wallis), $p<0,001$.

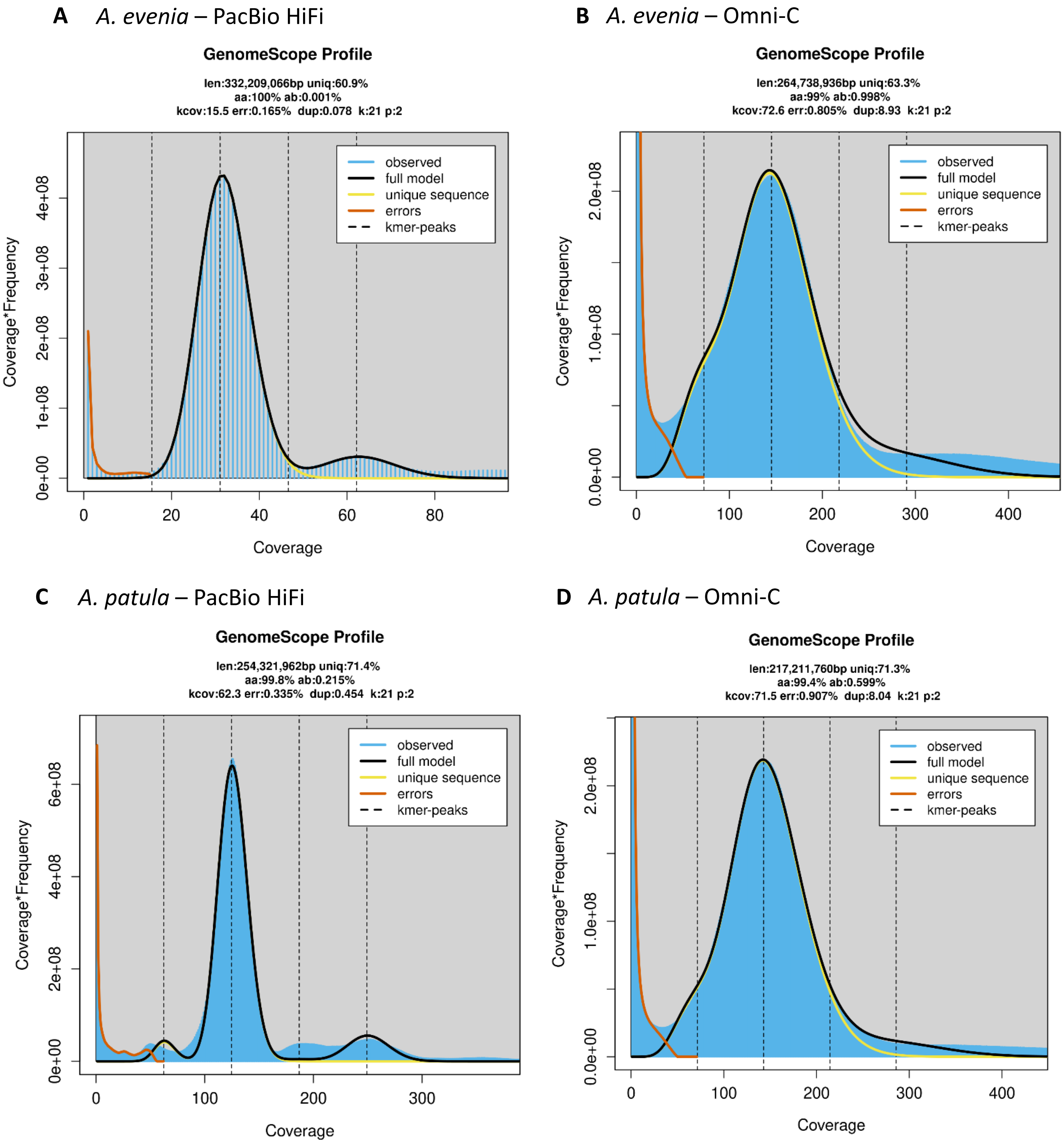


**Supplementary Figure S3.** Estimation of genome size, heterozygosity and repeat content in *A. evenia* and *A. patula* using *k*-mer distribution (k = 21). (Supports Figure 1B). **A-B**) k-mer analysis in *A. evenia* using PacBio HiFi and Omni-C sequence data, respectively. **C-D**) k-mer analysis in *A. patula* using PacBio HiFi and Omni-C sequence data, respectively. The *x* axis represents the *k*-mer peak coverage and the *y*-axis depicts the *k*-mer frequency. Genome size is estimated from the depth of the main peak.

**A** *Aeschynomene patula* haplotype 1

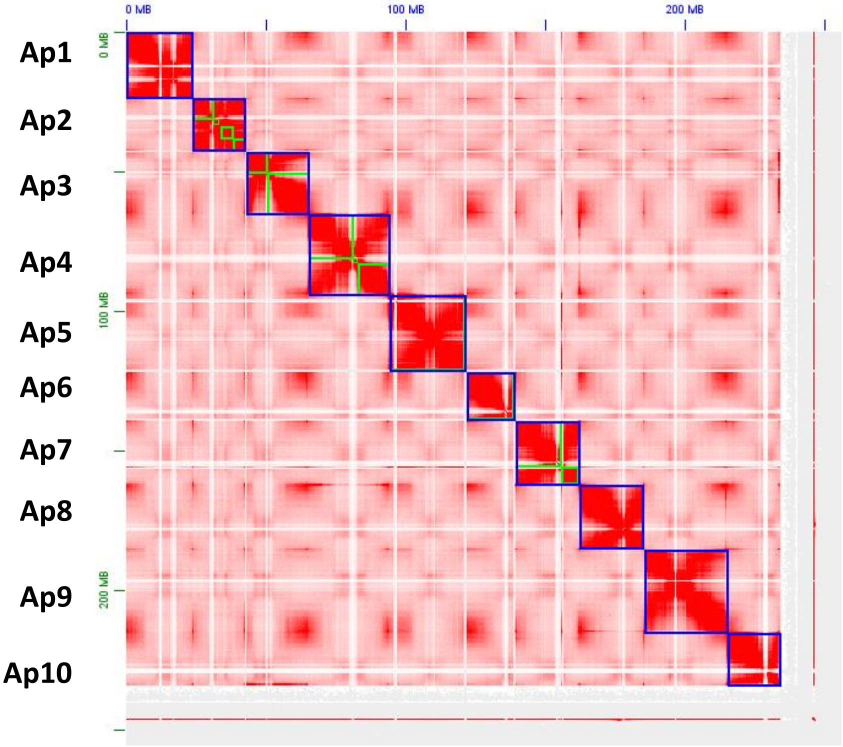


**B** *Aeschynomene patula* haplotype 2

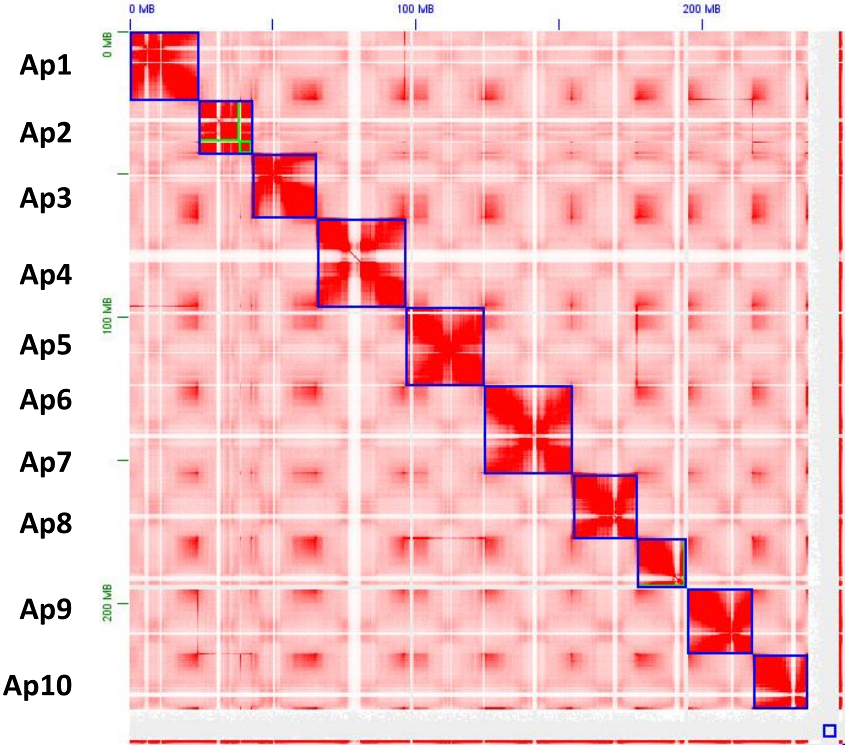


**Supplementary Figure S4.** Omni-C assisted assembly of *A. patula* pseudomolecules. (Supports Figure 1B). **A-B**) Omni-C contact maps showing the 10 major scaffolds for *A. patula* haplotypes 1 and 2, respectively, which are named Ap1 to Ap10. In haplotype 1, six pseudomolecules are constituted by only one contig, while four pseudomolecules are constituted by two or more contigs. In haplotype 2, nine pseudomolecules comprise only one scaffold, while one pseudomolecules comprise two scaffolds.

**A** *Aeschynomene evenia* haplotype 1

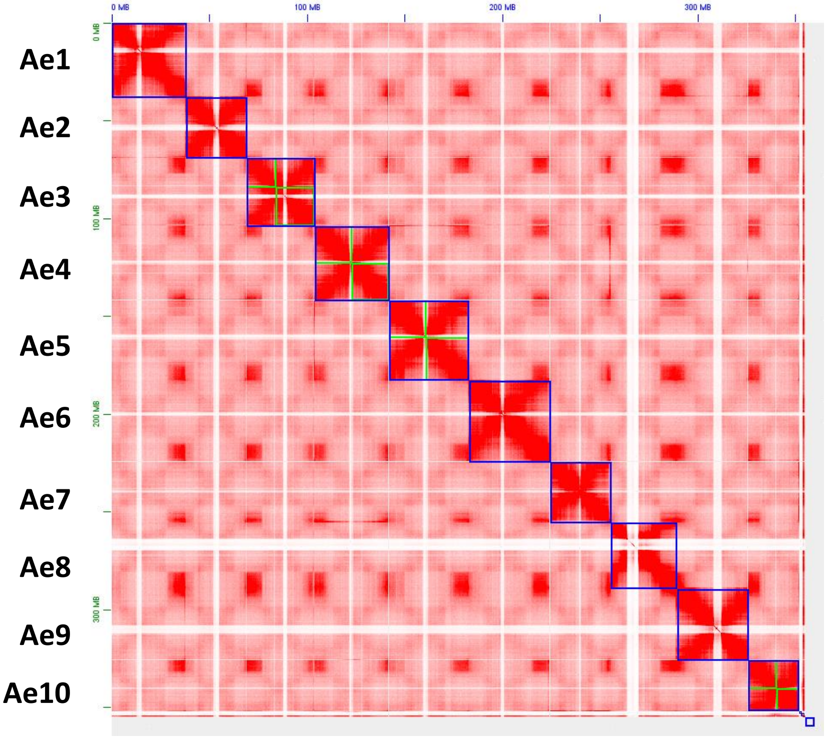


**B** *Aeschynomene evenia* haplotype 2

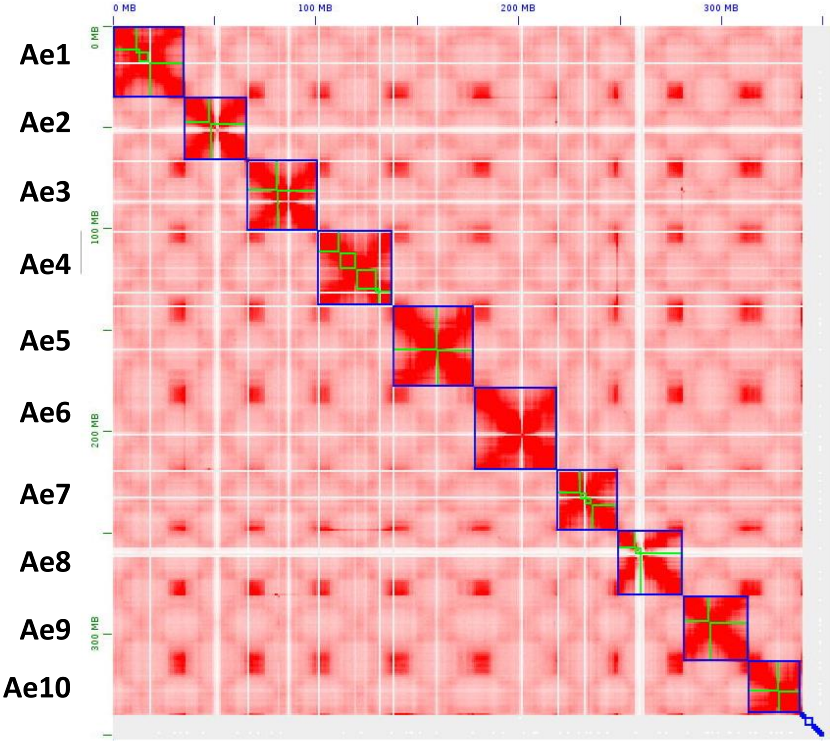


**Supplementary Figure S5.** Omni-C assisted assembly of *A. evenia* pseudomolecules. (Supports Figure 1B). **A-B**) Omni-C contact maps showing the 10 major scaffolds for *A. evenia* haplotypes 1 and 2, respectively, which are named Ae1 to Ae10. In haplotype 1, six pseudomolecules are constituted by only one contig, while four pseudomolecules consist of two contigs. In haplotype 2, one pseudomolecule is constituted by one scaffold, while the remaining nine pseudomolecules are constituted by two or more scaffolds or more.

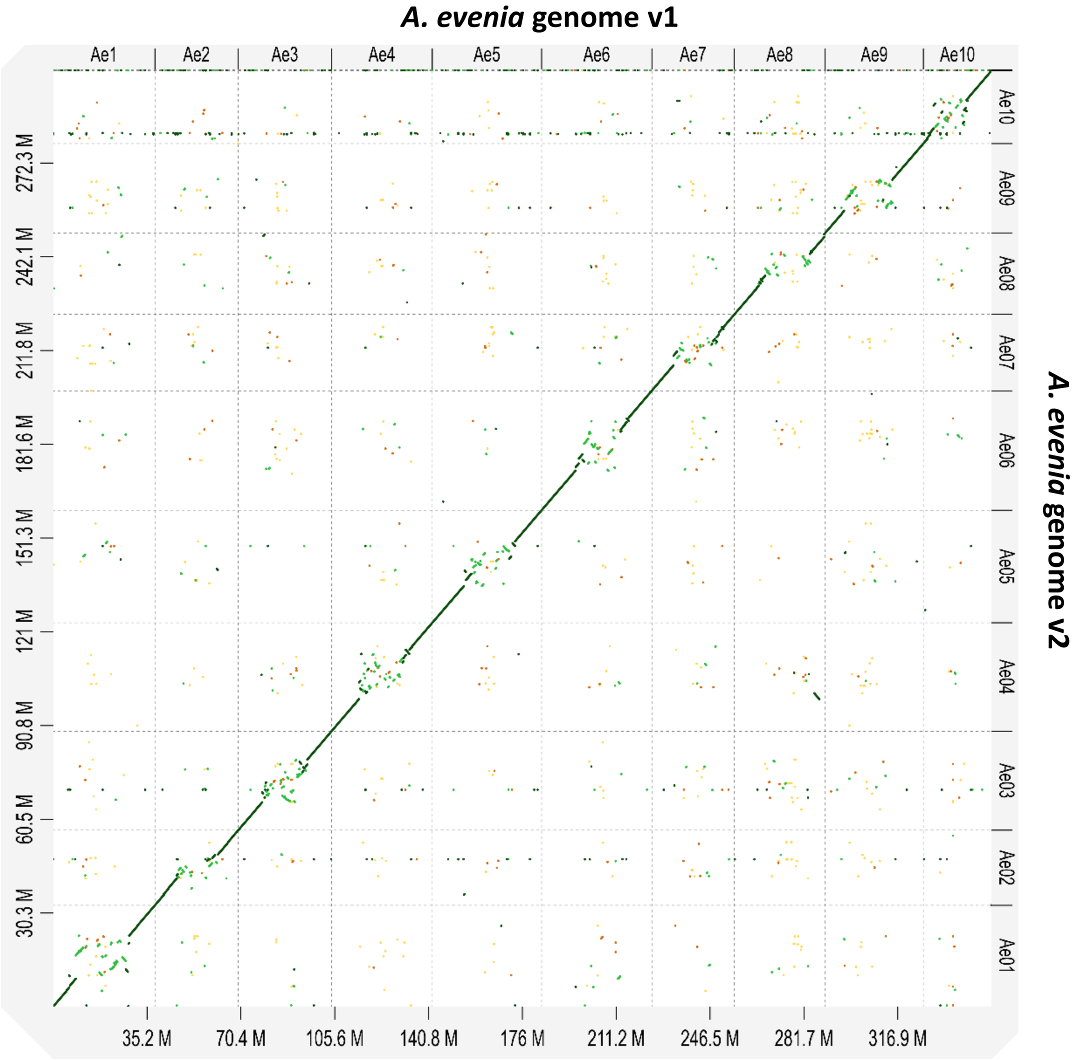


**Supplementary Figure S6.** Genomic collinearity analysis of the two *A. evenia* genome assemblies. (Supports Figure 1B). Dot plot showing the collinearity of the genome assemblies between version 1 (v1) and version 2 (v2) for *A. evenia*. The dot plot was generated using the D-Genies program (Cabanes and Klopp, 2008) (https://dgenies.toulouse.inra.fr/)

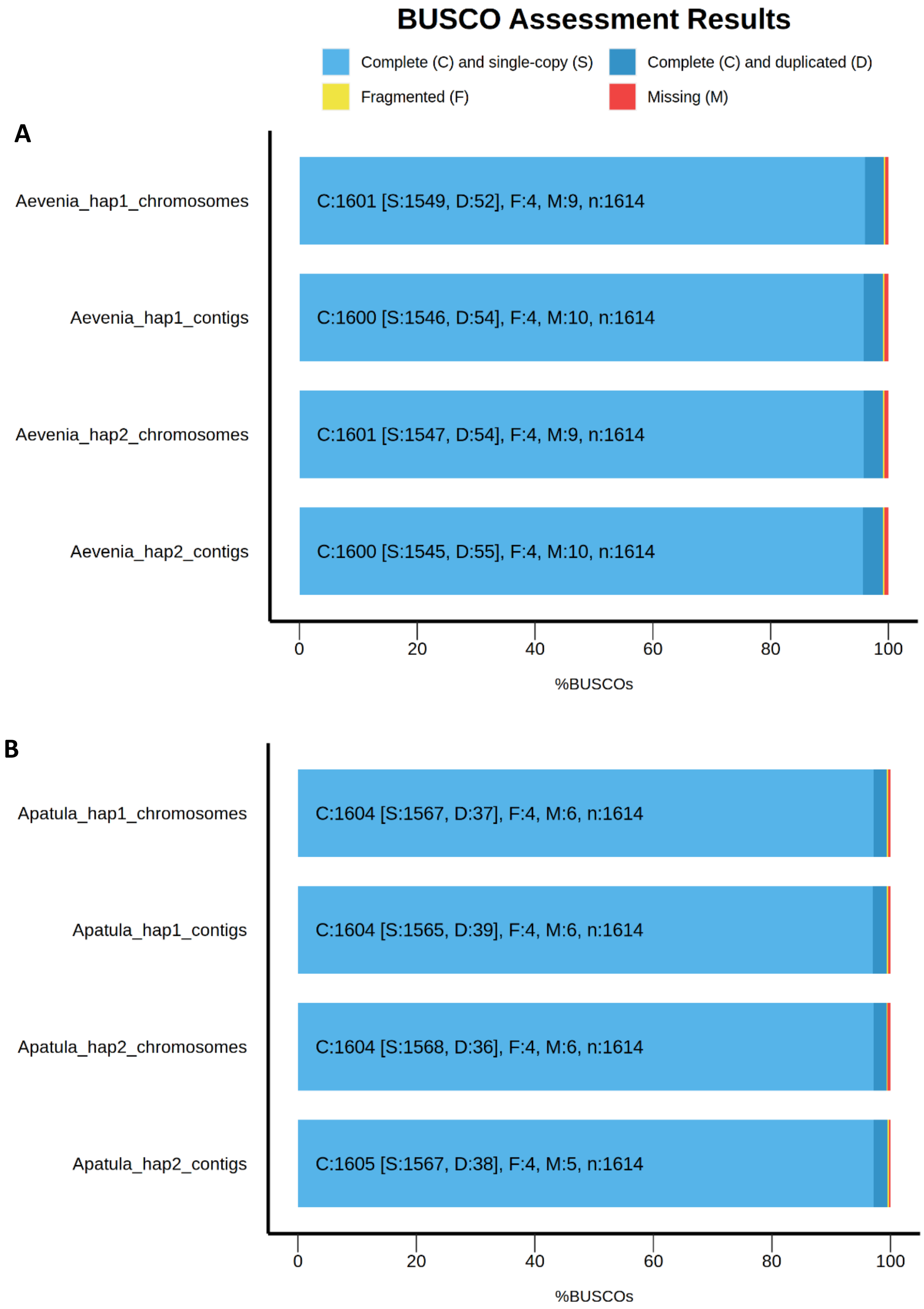


**Supplementary Figure S7.** Benchmarking Universal Single-Copy Orthologs (BUSCO) assessments of genome assemblies. (Supports Figure 1B). **A**) *A. evenia*. **B**) *A. patula*.

**A** *Aeschynomene evenia* – Haplotype 1

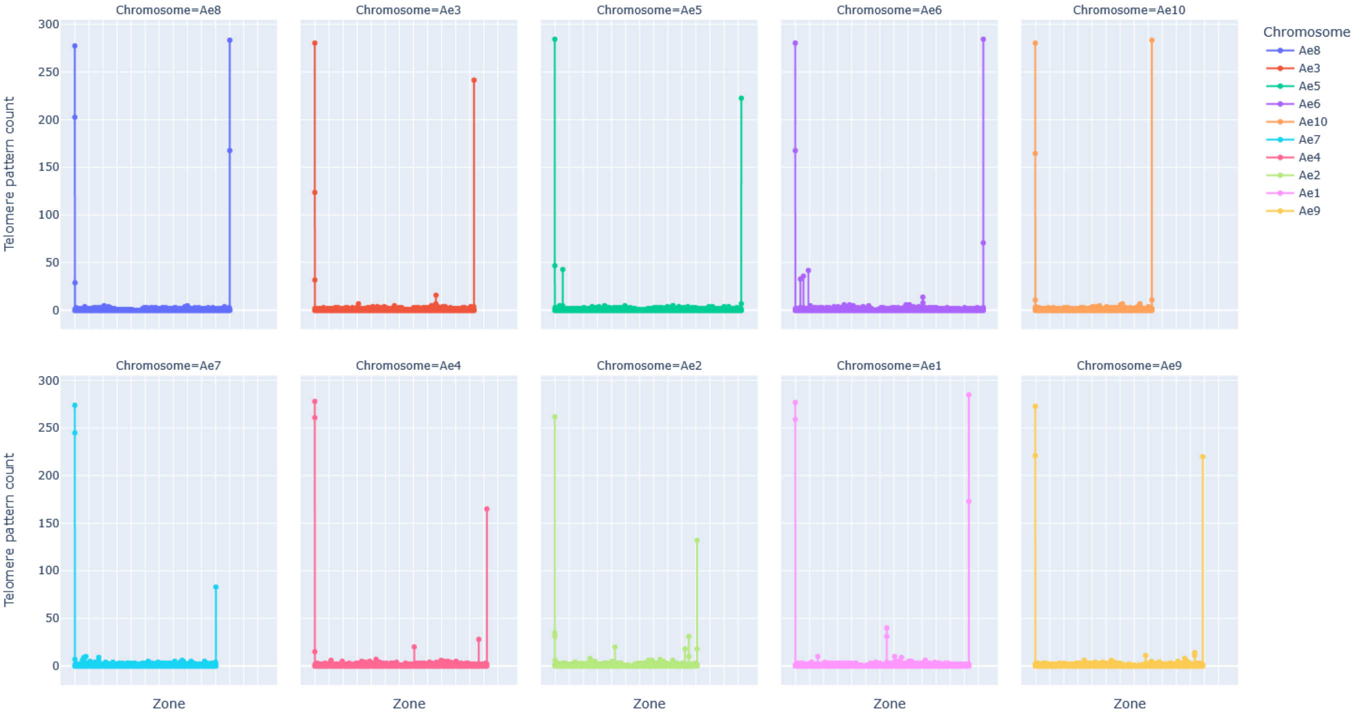



**B** *Aeschynomene evenia* – Haplotype 2

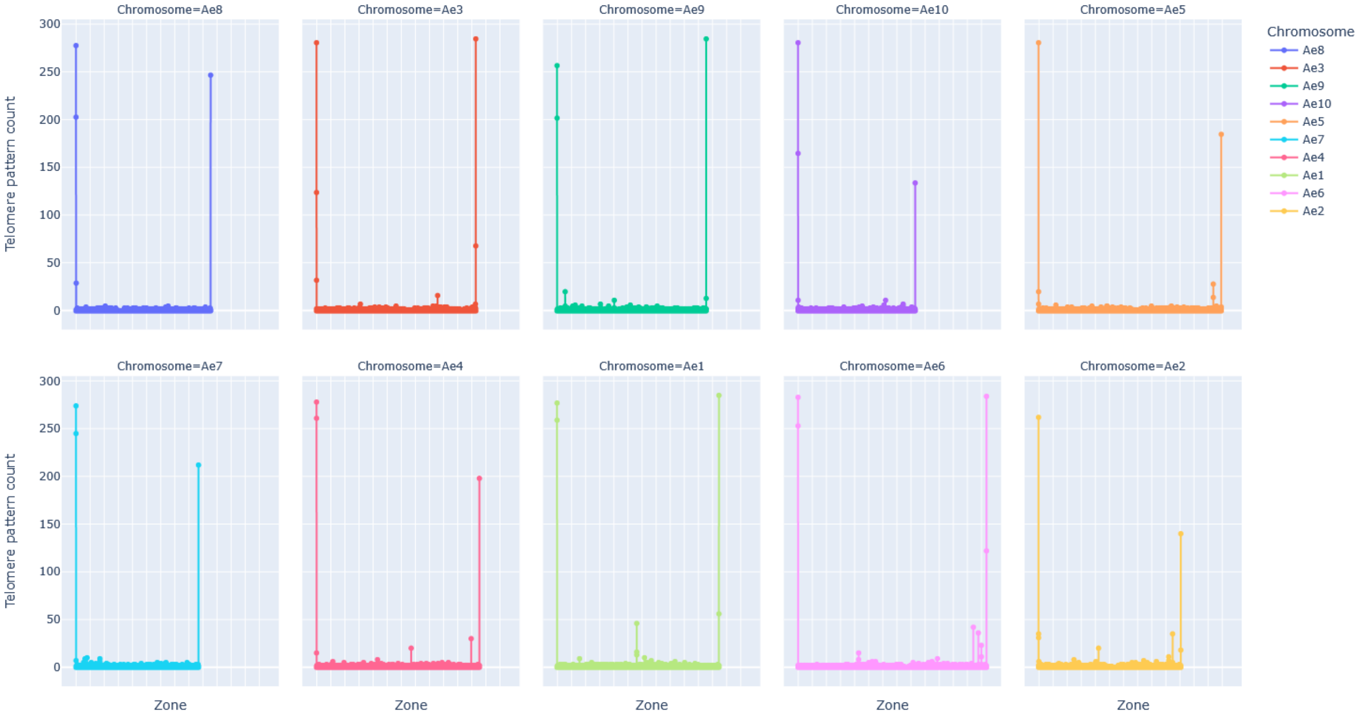



**Supplementary Figure S8.** Detection of the seven-base telomeric repeats on *A. evenia* pseudomolecules. (Supports Figure 1B). **A-B**) Presence of telomere repeats at both ends of the ten pseudomolecules for *A. evenia* haplotypes 1 and 2, respectively.

**c** *Aeschynomene patula* – Haplotype 1

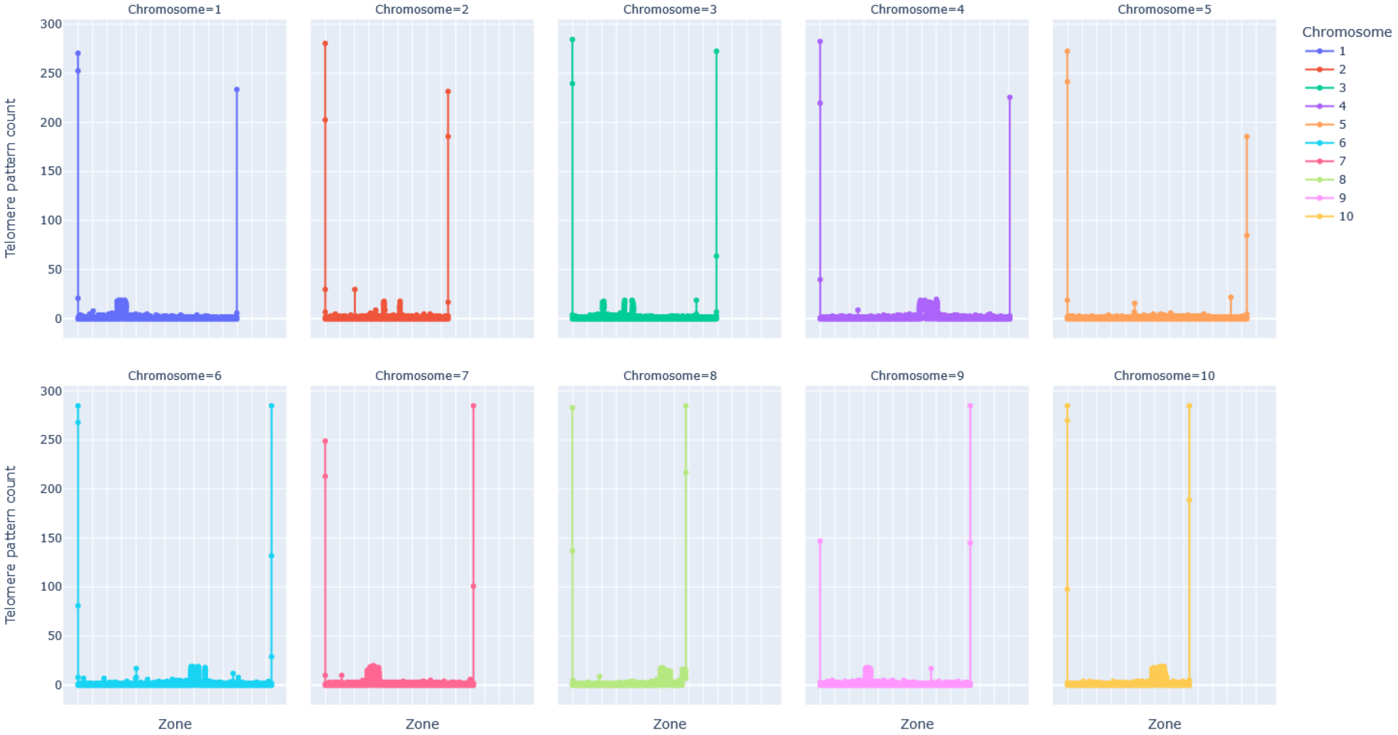



**d** *Aeschynomene patula* – Haplotype 2

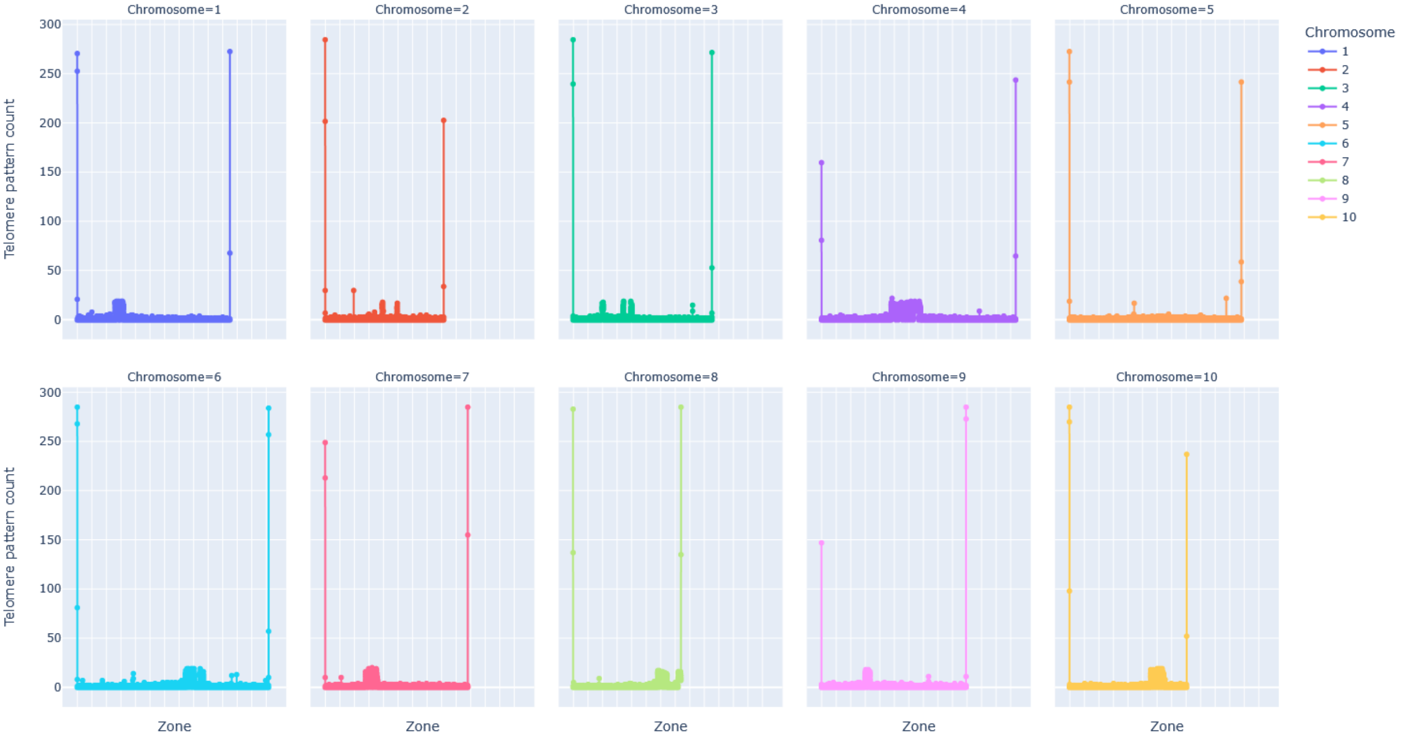



**Supplementary Figure S9.** Detection of the seven-base telomeric repeats on *A. patula* pseudomolecules. (Supports Figure 1B). **A-B**) Presence of telomere repeats at both ends of the ten pseudomolecules for *A. patula* haplotypes 1 and 2, respectively.

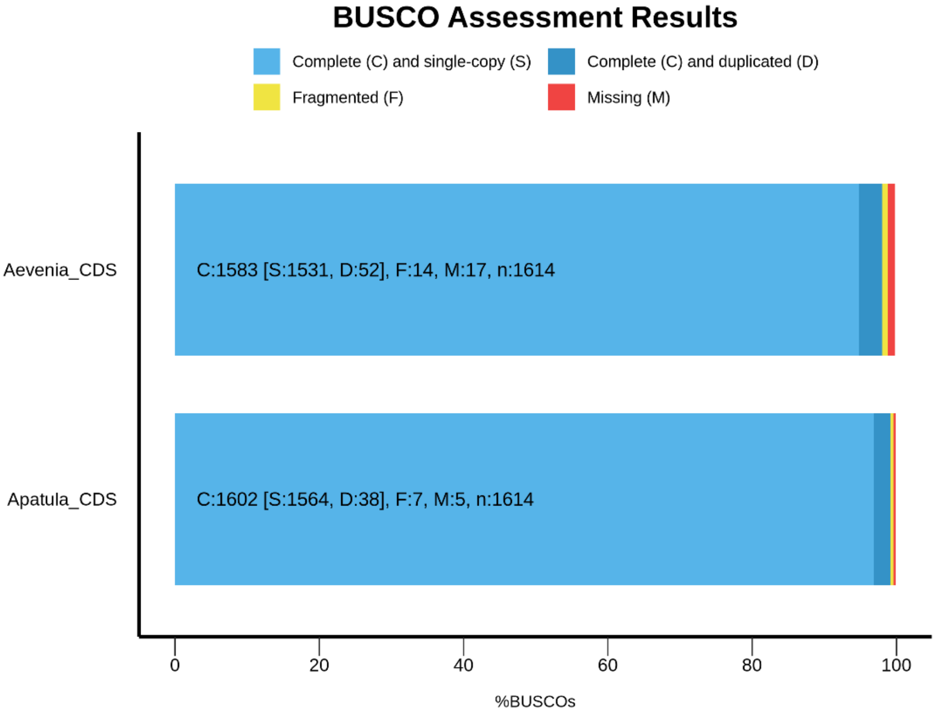


**Supplementary Figure S10.** Benchmarking Universal Single-Copy Orthologs (BUSCO) assessments of gene annotations in *A. evenia* and *A. patula*. (Supports Figure 1B).

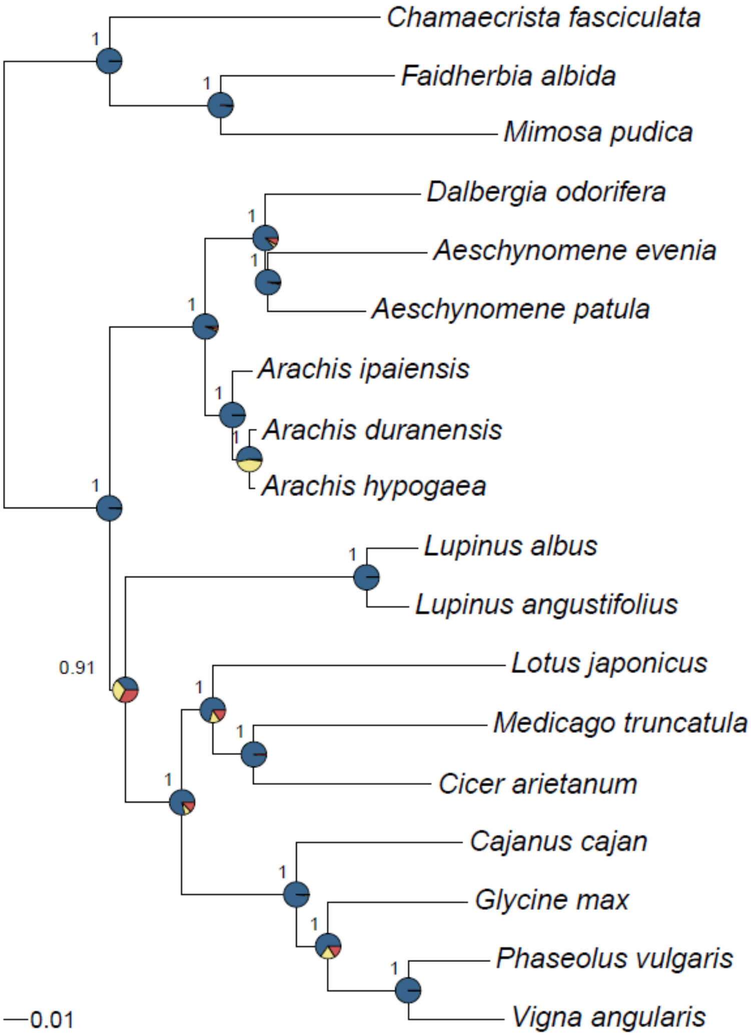


**Supplementary Figure S11.** Phylogenetic tree of selected Fabaceae species. (Supports Figure 1C). A multigene species tree inferred from 1324 genes using a coalescent-based approach. The pie charts on the nodes show the proportion of quartet trees that support the main topology (dark blue), and the first (red) and second (yellow) alternatives. Local posterior probabilities are shown next to nodes. Branch lengths are in substitutions per site[Tabatabaee-2023].

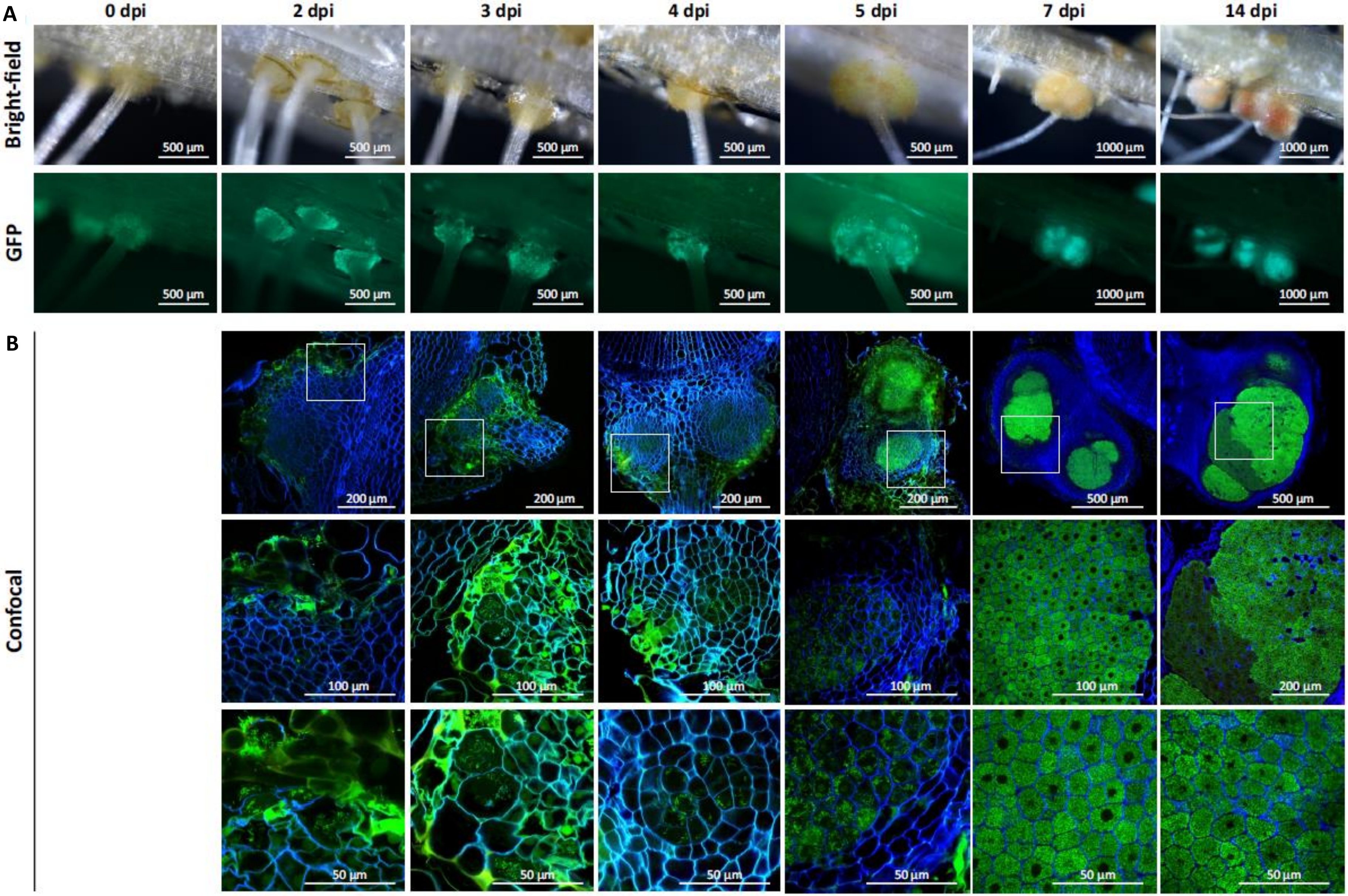


**Supplementary Figure S12.** Nodulation kinetics in *A. evenia*. (Supports Figure 2A). Nodulation time course in *A. evenia* inoculated with the *Bradyrhizobium* ORS278-GFP strain over a period of 14 days. **A**) Macroscopic analysis of whole roots at different time points under brightfield light (upper photographs) and GFP fluorescence (lower photographs). **B**) 70-µm-thick sections of roots and nodules analysed by confocal microscopy, following cell wall staining with Calcofluor. dpi: days post inoculation. Scale bars: from 50 to 1000 µm.

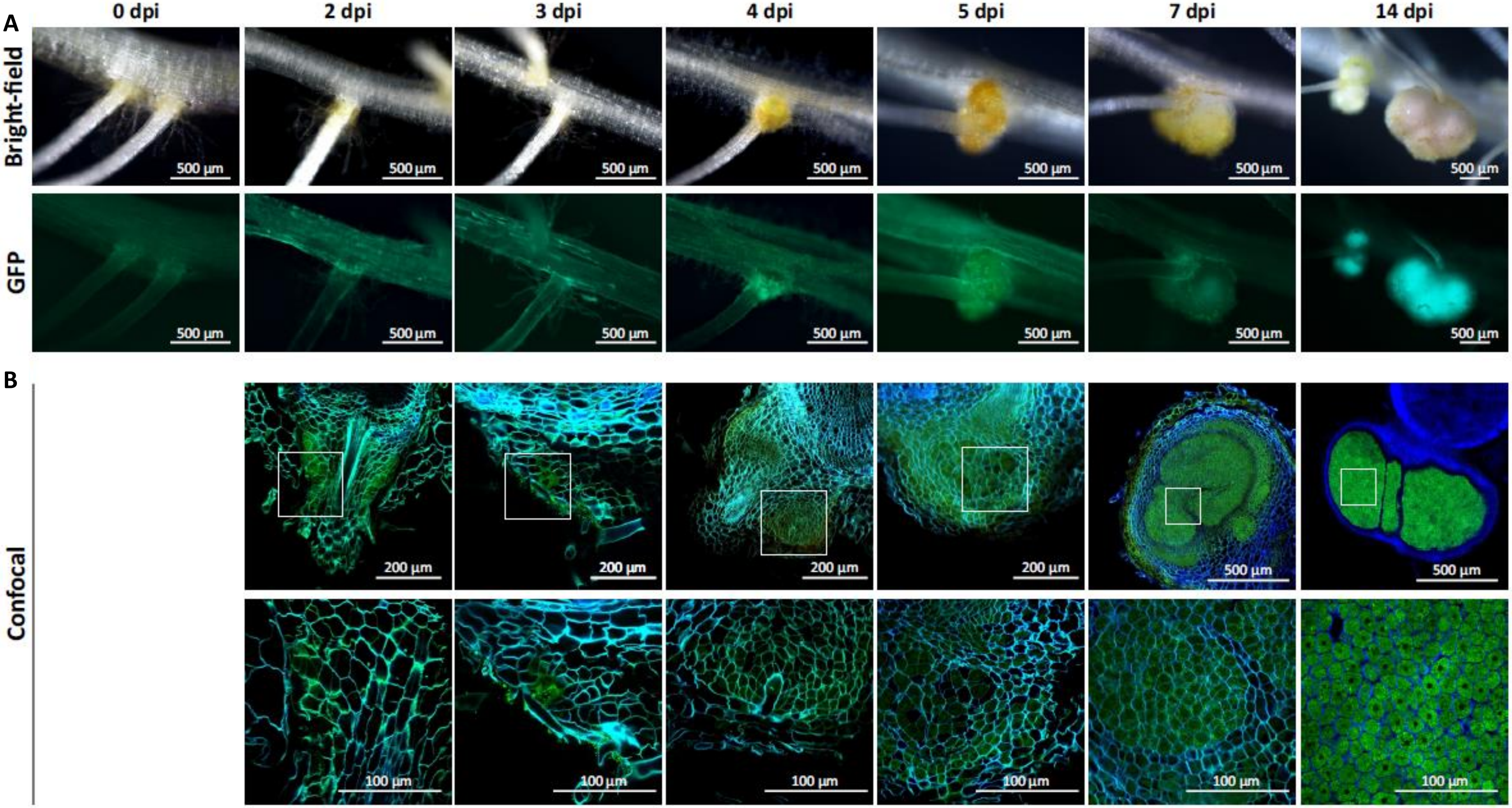



**Supplementary Figure S13.** Nodulation kinetics in *A. patula*. (Supports Figure 2A). Nodulation time course in *A. patula* inoculated with the *Bradyrhizobium* DOA9-GFP strain over a period of 14 days. **A**) Macroscopic analysis of whole roots at different time points under brightfield light (upper photographs) and GFP fluorescence (lower photographs). **B**) 70-µm-thick sections of roots and nodules analyzed by confocal microscopy, following cell wall staining with Calcofluor. dpi: days post inoculation. Scale bars: from 50 to 1000 µm.

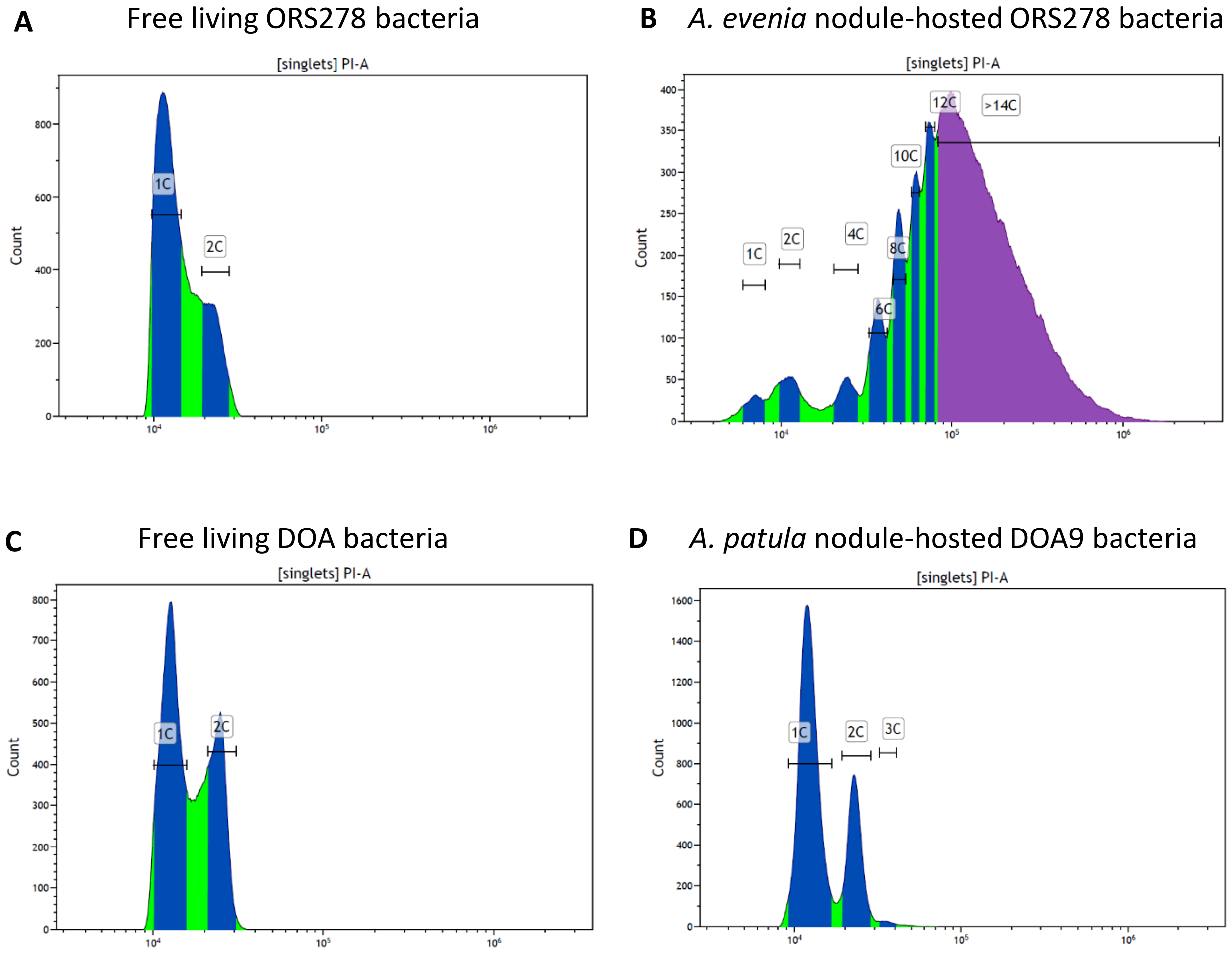


**Supplementary Figure S14.** Flow cytometry analysis of bacterial differentiation in *A. evenia* and *A. patula* nodules. (Supports Figure 2A). **A**) *Bradyrhizobium* ORS278 free-living bacteria grown on YM plates. **B**) *Bradyrhizobium* ORS278 bacteria in *A. evenia* nodules collected at 21 days post-inoculation (dpi). **C**) *Bradyrhizobium* DOA9 free-living bacteria grown on YM plates. **D**) *Bradyrhizobium* DOA9 bacteria *A. patula* in nodules collected at 21 dpi. Bacterial DNA was labelled with propidium iodide and fluorescence intensity (PI-A) was measured for each counted cell. Fluorescence peaks were annotated according to the ploidy level (C) of the bacteria (blue for <14C, purple for >14C, and green for the area between peaks).

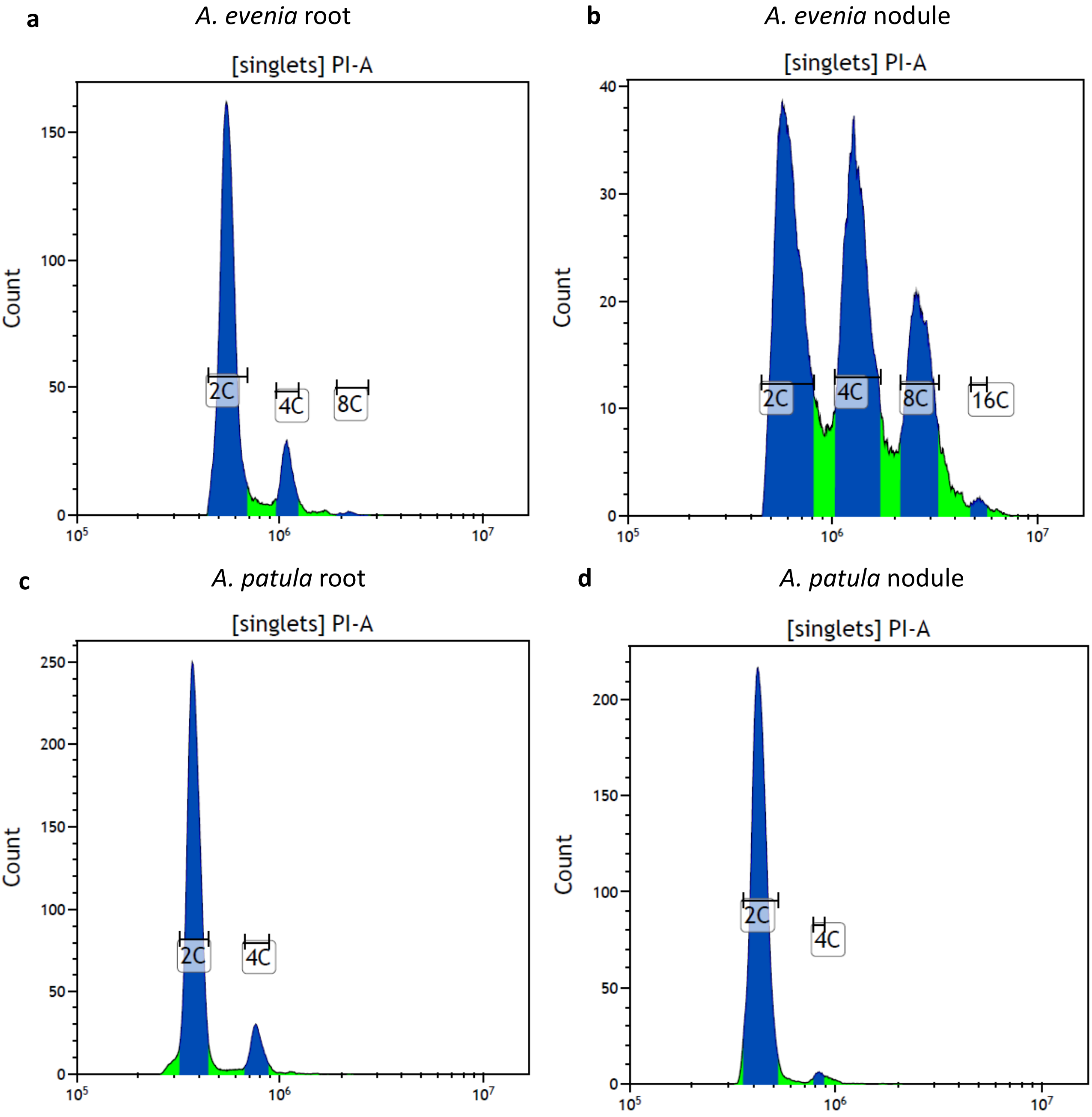



**Supplementary Figure S15.** Flow cytometry analysis of root and nodule nuclei in *A. evenia* and *A. patula*. (Supports Figure 2A). **A**) *A. evenia* non-inoculated root. **B**) *A. evenia* nodule inoculated with *Bradyrhizobium* ORS278 and collected at 21 days post-inoculation (dpi). **C**) *A. patula* non-inoculated root. **D**) *A. patula* nodule inoculated with *Bradyrhizobium* DOA9 and collected at 21 dpi. Nuclear DNA was labelled with propidium iodide and the fluorescence intensity (PI-A) was measured for each counted nucleus. Fluorescence peaks were annotated in blue and the areas between peaks were annotated in green.

**A** PCA plot for *A. evenia* nodulation

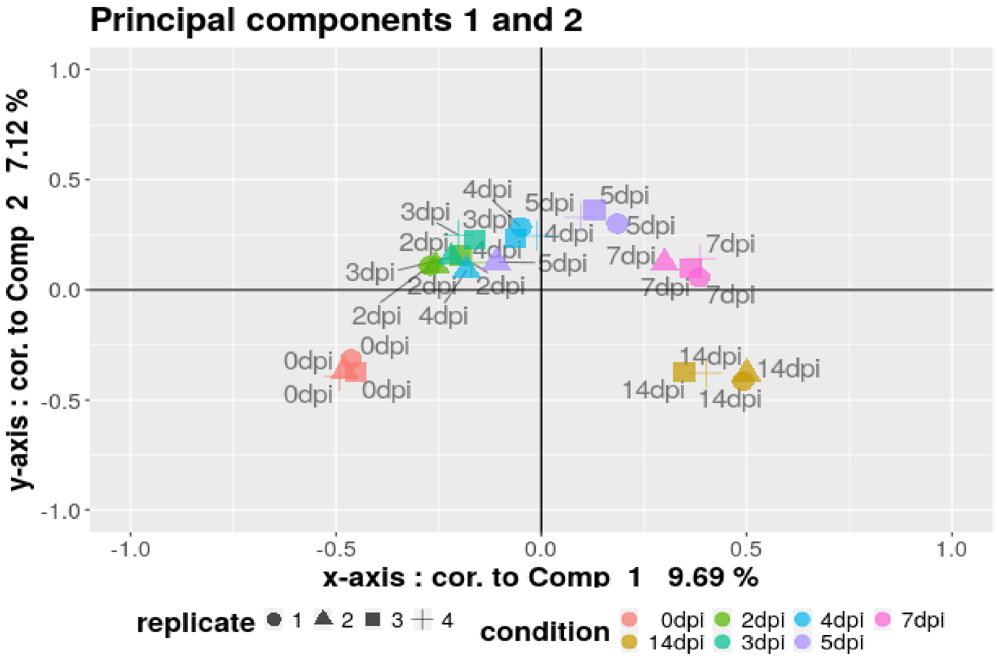



**B** PCA plot for *A. patula* nodulation

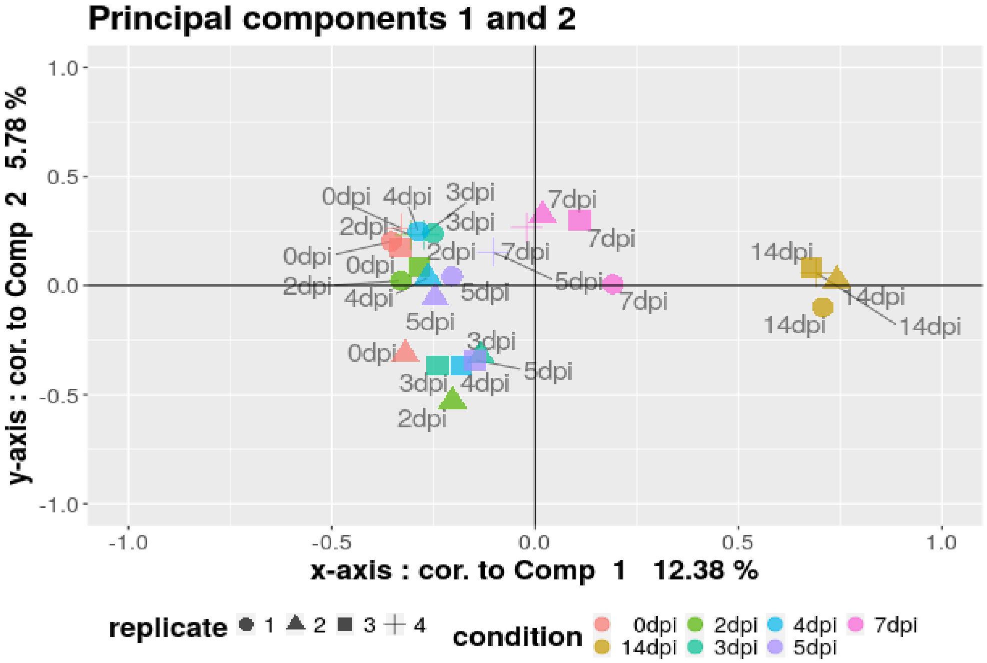



**Supplementary Figure S16.** Principal Component Analysis (PCA) for the nodulation samples in RNAseq. (Supports Figure 2B,C). **A**) PCA plot for the RNAseq-Seq based transcriptome of *A. evenia* during the nodulation kinetics with *Bradyrhizobium* ORS278. **B**) PCA plot for the RNAseq-Seq based transcriptome of *A. patula* during the nodulation kinetics with *Bradyrhizobium* DOA9. Time points: 0, 2, 3, 4, 5, 7 and 14 days post-inoculation (dpi).

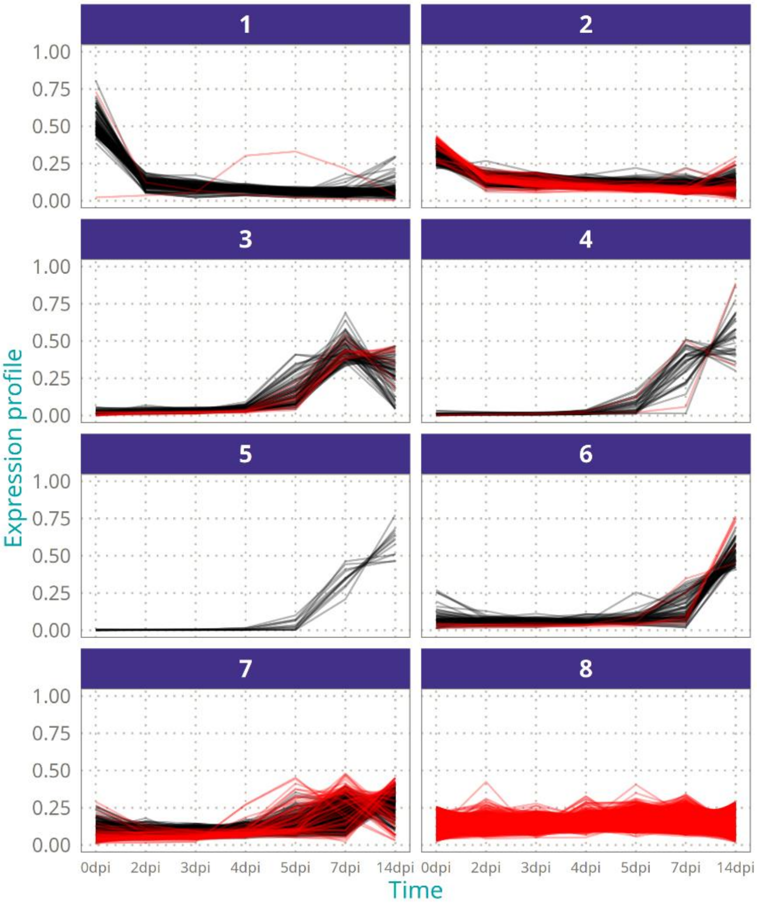


**Supplementary Figure S17.** Quality of coexpression groups during nodulation in *A. evenia*. (Supports Figure 2B). Line graphs showing the relative expression value of all genes in each gene cluster. Black and red lines indicate good and bad quality expression patterns, respectively. The count values of any given gene were normalized by the total count value during the nodulation kinetics. Time points: 0 dpi (1), 2 dpi (2), 3 dpi (3), 4 dpi (4), 5 dpi (5); 7 dpi (6) and 14 dpi (7).

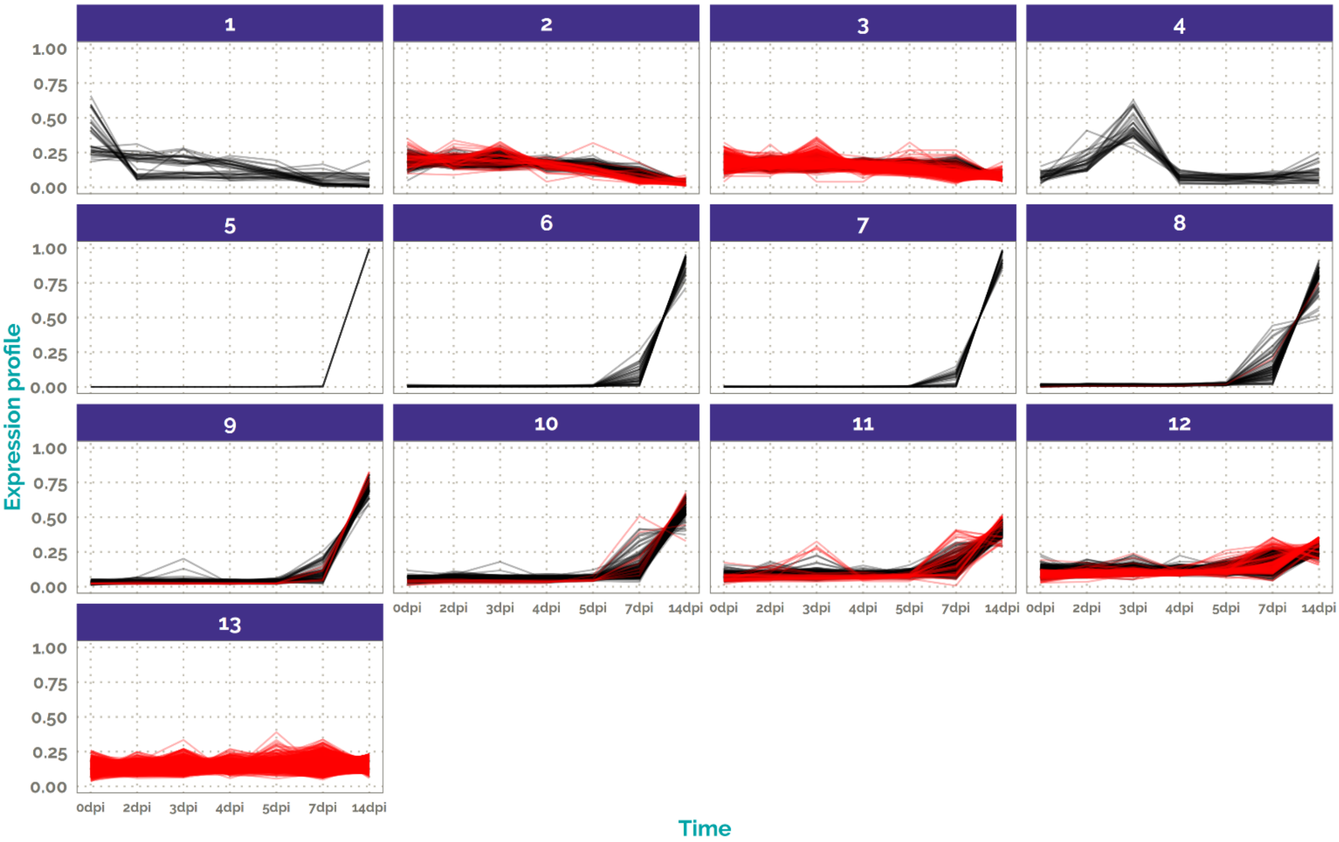



**Supplementary Figure S18.** Quality of coexpression groups during nodulation in *A. patula*. (Supports Figure 2C). Line graphs showing the relative expression value of all genes in each gene cluster. Black and red lines indicate good and bad quality expression patterns, respectively. The count values of any given gene were normalized by the total count value during the nodulation kinetics. Time points: 0 dpi (1), 2 dpi (2), 3 dpi (3), 4 dpi (4), 5 dpi (5); 7 dpi (6) and 14 dpi (7).

**A**

PCA plot for *A. evenia* nsp2-3 mutant

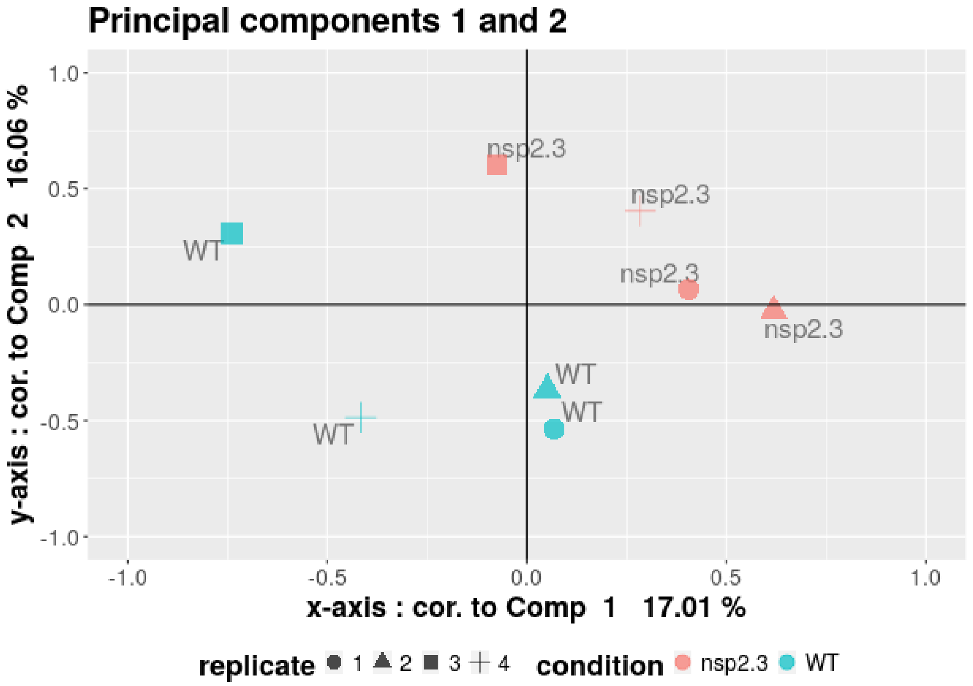


**B**

PCA plot for *A. evenia nin-1* and *nin-2* mutants

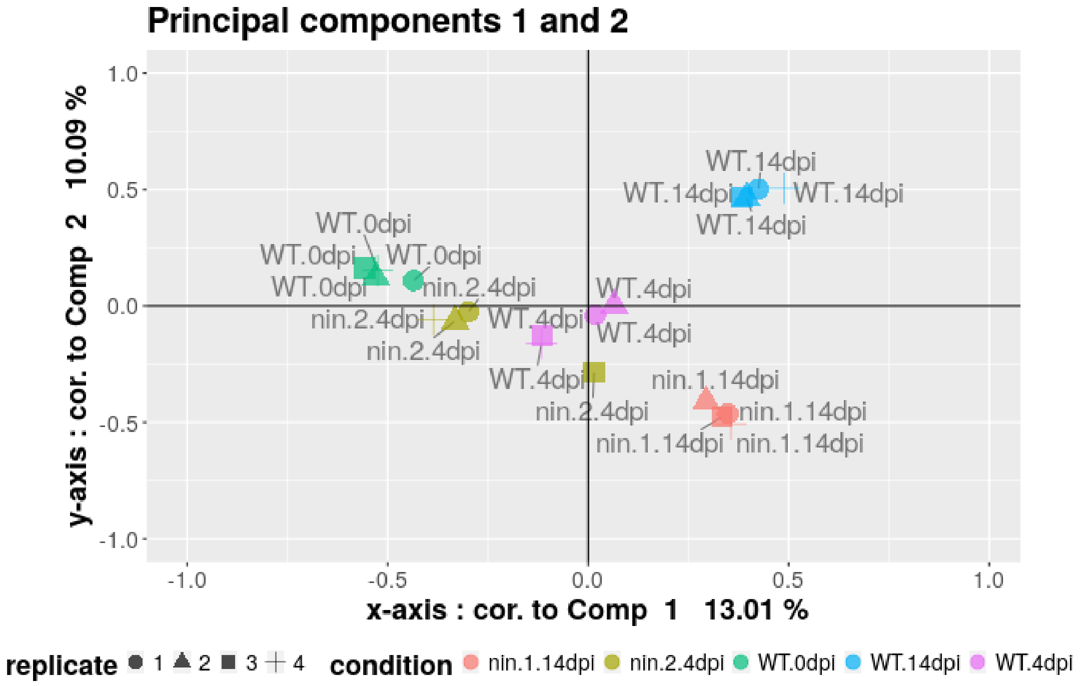


**Supplementary Figure S19.** Principal Component Analysis (PCA) for *A. evenia nsp2* and *nin* mutant samples in RNAseq. (Supports Figures 4 and 5). **A**) PCA plot for the RNAseq-Seq based transcriptome of the *A. evenia* WT and *nsp2-3* mutant grown for 10 days in an un-inoculated condition. **B**) PCA plot for the RNAseq-Seq based transcriptome of *A. evenia* WT and *nin-1* and *nin-*3 mutants inoculated or not with *Bradyrhizobium* ORS278 and sampled at 0, 4 or 14 days post-inoculation (dpi).

**A** PCA plot for nitrate effect on *A. evenia*

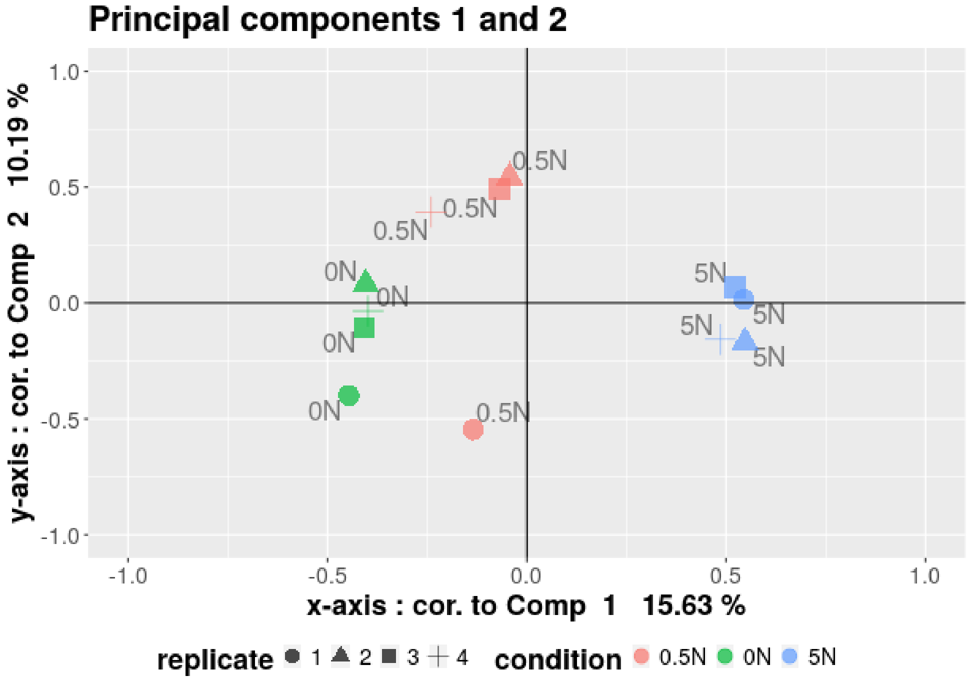



**B** PCA plot for nitrate effect on *A. patula*

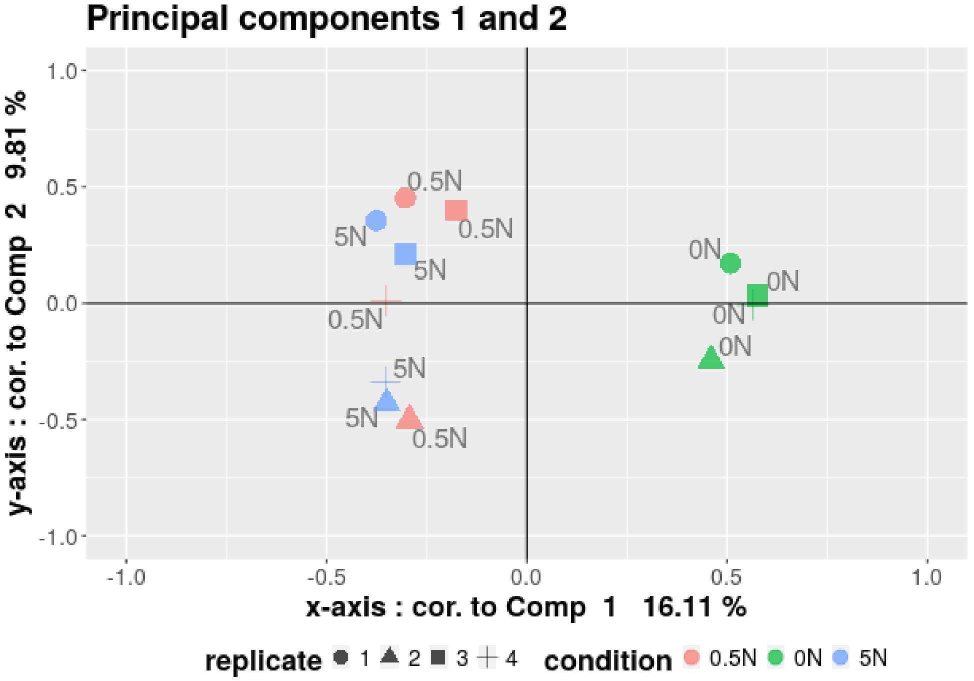



**Supplementary Figure S20.** Principal Component Analysis (PCA) showing the effect of nitrate on *A. evenia* and *A. patula* in RNAseq. (Supports Figure 4). **A**) PCA plot showing the RNAseq-Seq based transcriptome of *A. evenia* roots treated with 0, 0.5 and 5 mM KNO3 for 10 days. **B**) PCA plot showing the RNAseq-Seq based transcriptome of *A. patula* roots treated with 0, 0.5 and 5 mM KNO3 for 10 days.

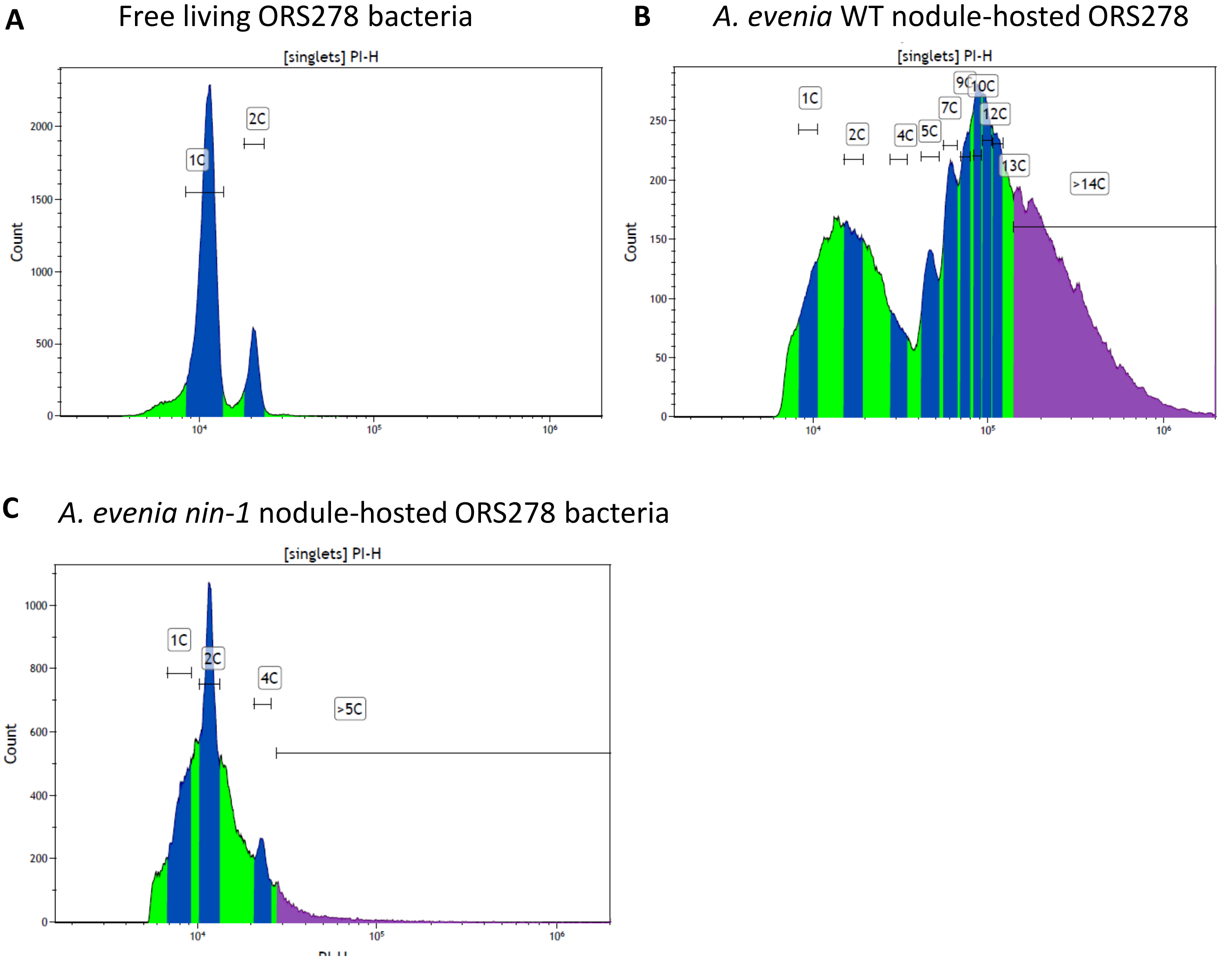


**Supplementary Figure S21.** Flow cytometry analysis of bacterial differentiation in the *A. evenia* WT and *nin-1* mutant. (Supports Figure 5). **A**) *Bradyrhizobium* ORS278 free-living bacteria grown on YM plates. **B**) *Bradyrhizobium* ORS278 bacteria in *A. evenia* WT nodules collected at 21 days post-inoculation (dpi). **C**) *Bradyrhizobium* ORS278 bacteria in *A. evenia nin-1* nodules collected at 21 dpi. Bacterial DNA was labelled with propidium iodide and fluorescence intensity (PI-A) was measured for each counted cell. Fluorescence peaks were annotated according to the ploidy level (C) of the bacteria (blue for <14C, purple for >14C, and green for the area between peaks).

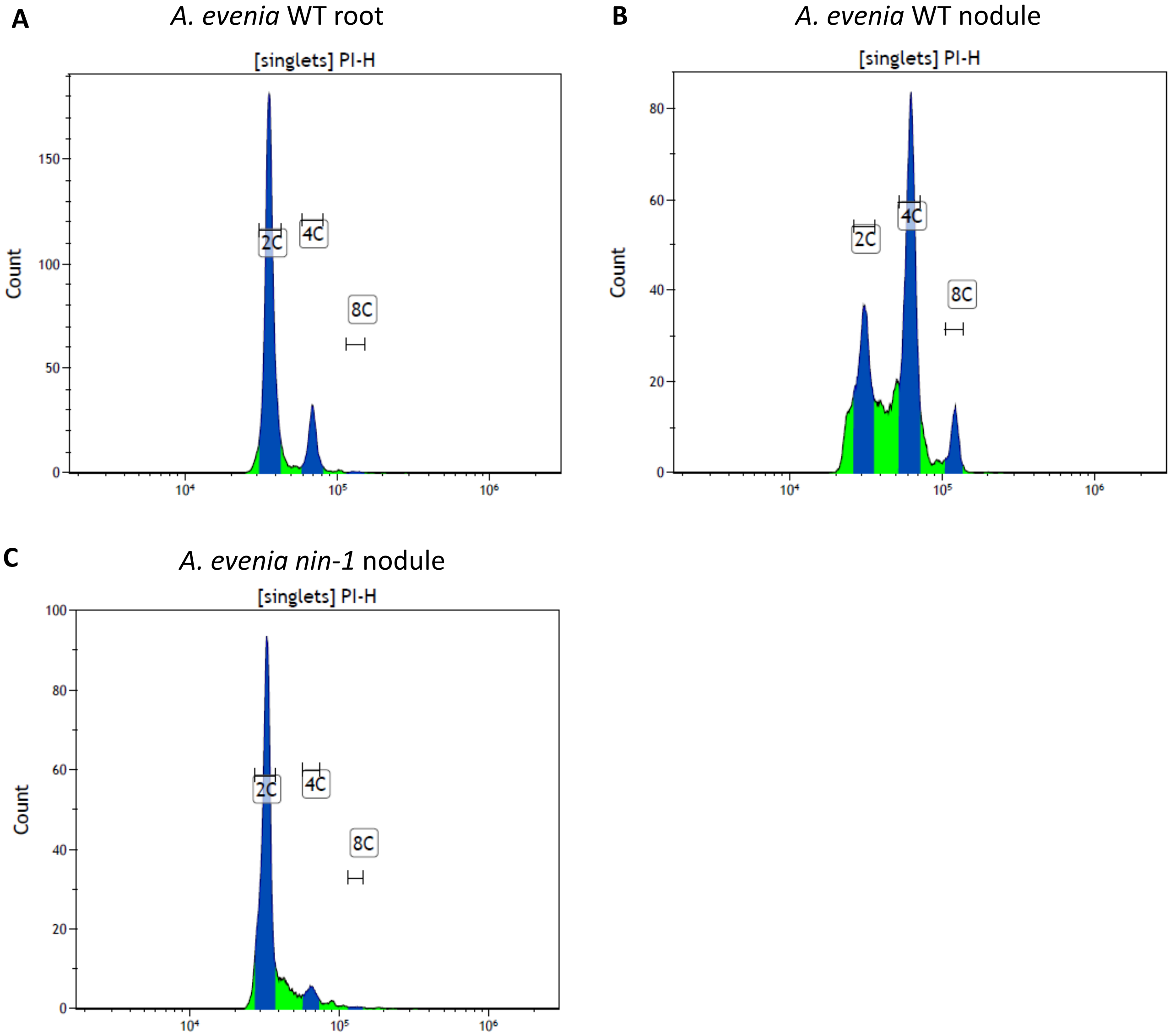



**Supplementary Figure S22.** Flow cytometry analysis of root and nodule nuclei in the *A. evenia* WT and *nin-1* mutant. (Supports Figure 5). **A**) *A. evenia* non-inoculated WT root. **B**) *A. evenia* WT nodule inoculated with *Bradyrhizobium* ORS278 and collected at 21 days post-inoculation (dpi). **C**) *A. evenia nin-1* nodule inoculated with *Bradyrhizobium* ORS278 and collected at 21 dpi. Nuclear DNA was labelled with propidium iodide and fluorescence intensity (PI-A) was measured for each counted nucleus. Fluorescence peaks were annotated in blue and the areas between peaks were annotated in green.

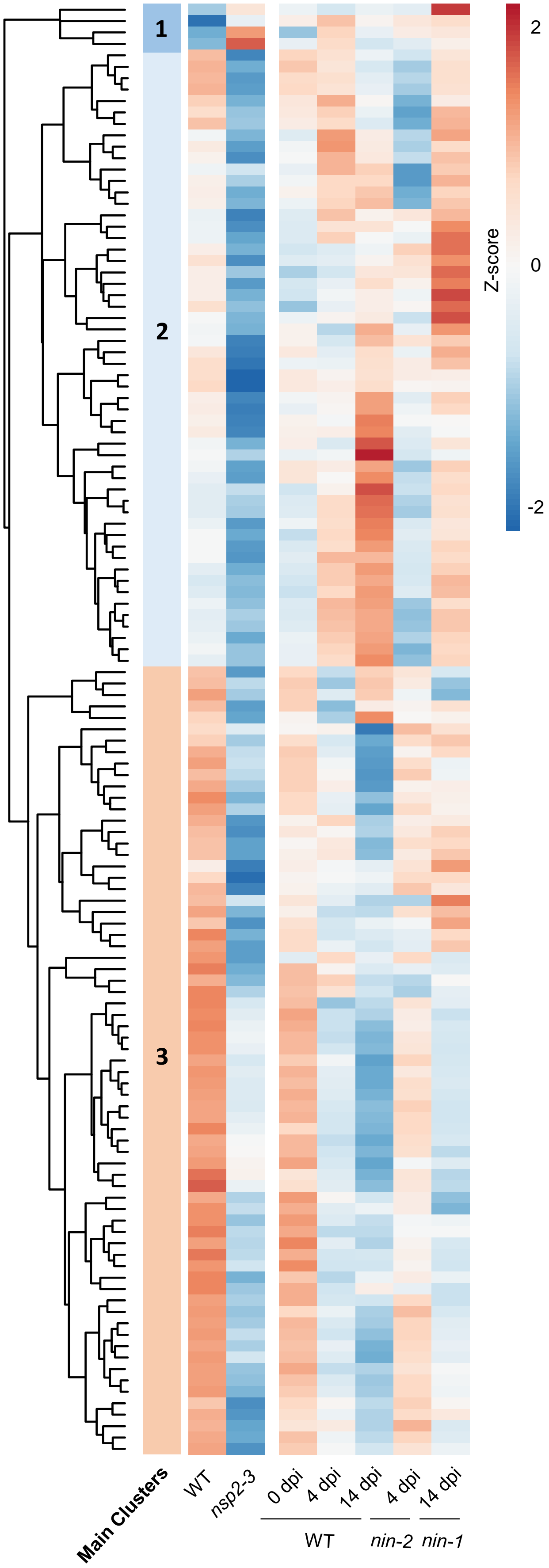


**Supplementary Figure S23.** Hierarchical clustering of *NSP2*-dependent genes from the *nsp2* mutant vs WT in non-inoculated conditions and *nin* mutants vs WT in inoculated conditions with the *Bradyrhizobium* strain ORS278. (Supports Figure 5). Colored bars on the left of the heatmap depict the main clusters (based on the dendrogram). Z-scores represent scaled normalized counts.

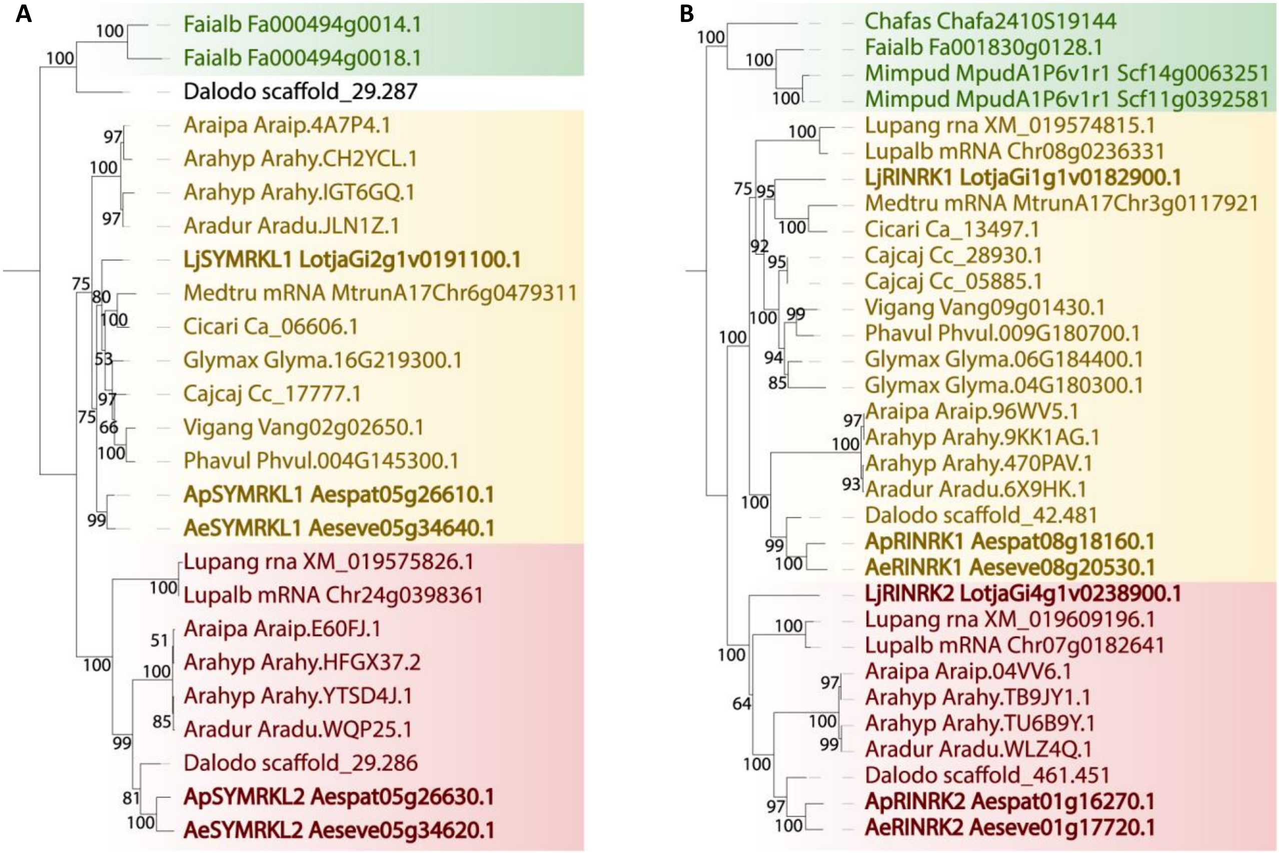


**Supplementary Figure S24.** Phylogenetic relationships of SYMRKL and RINRK families in legumes. (Supports Figures 6). Maximum likelihood phylogenetic reconstruction of the orthogroup containing **A**) SYMRKL and **B**) RINRK. The phylogeny highlights distinct clades, as shown by the colour-coded annotations. The first copies of SYMRKL and RINRK found in all the studied legumes are marked in yellow. The second copies, which were identified by mutagenesis in *A. evenia* and are highlighted in red, are restricted to legumes that use an infection mode with no infection thread. Note that in the SYMRKL phylogenetic tree one of the copies of *D. odorifera* is not recovered among the papilionoid clade. Both trees were rooted using non-papilionoid copies. Support values were determined using 5,000 iterations of the ultrafast bootstrap approximation (UFboot). SYMRKL and RINRK copies mentioned in this study appear in bold.

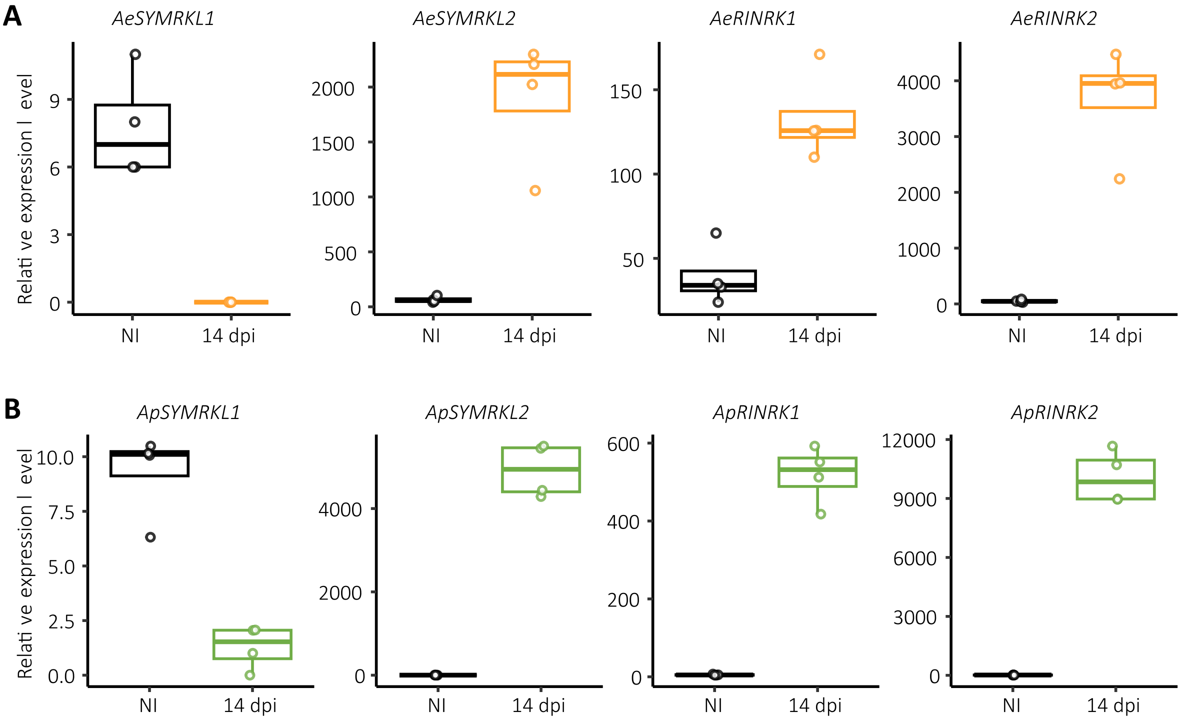


**Supplementary Figure S25.** Expression of the *SYMRKL2* and *RINRK2* genes in *A. evenia* and *A. patula*. (Supports Figure 6). RNA-Seq data of nodulation-induced gene expression in **A**) *A. evenia* and **B**) *A. patula* wild-type plants was obtained from non-inoculated (NI) and inoculated (I) conditions, 14 days post-inoculation (dpi) with **A** *Bradyrhizobium* sp. ORS278 and **B** *Bradyrhizobium* sp. DOA9. Four biological replicates were analysed per condition.

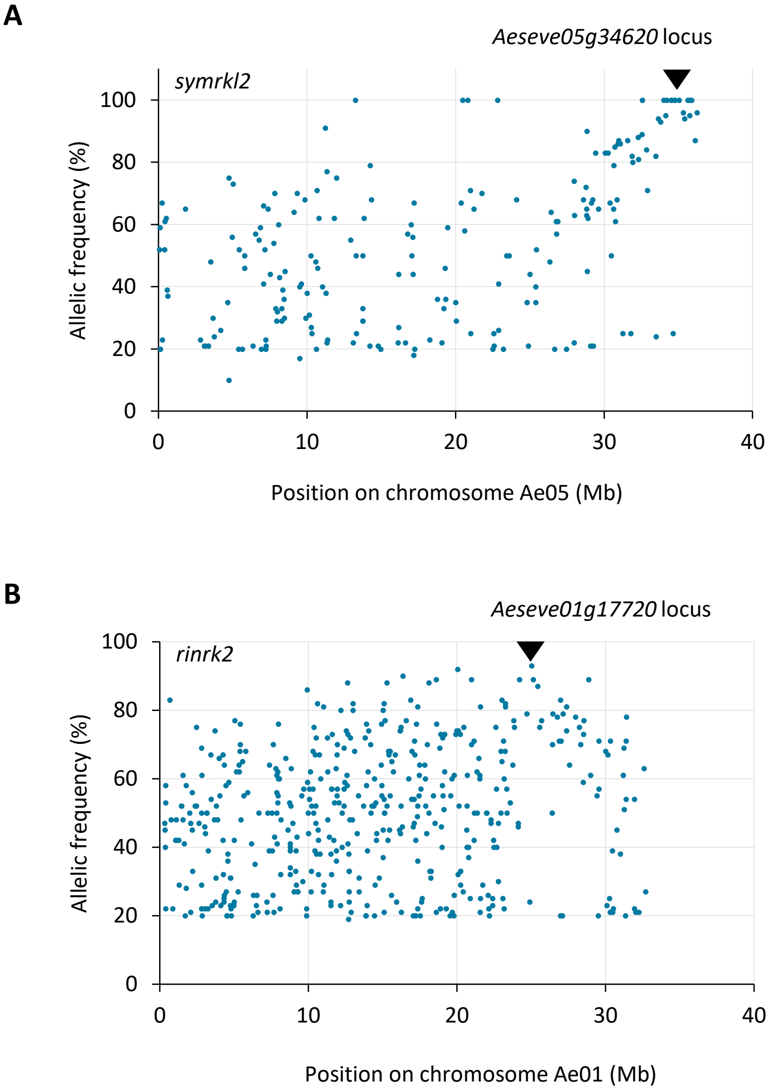



**Supplementary Figure S26.** Identification of *symrkl2* and *rinrk2* mutant allele by Mapping-by-Sequencing. (Supports Figure 6E,F). Frequencies of EMS-induced mutant allele in F2 mutant plant pools originating from **A**) *symrkl2* and **B**) *rinrk2* mutants. The potential causal SNP is highlighted with a black arrowhead.

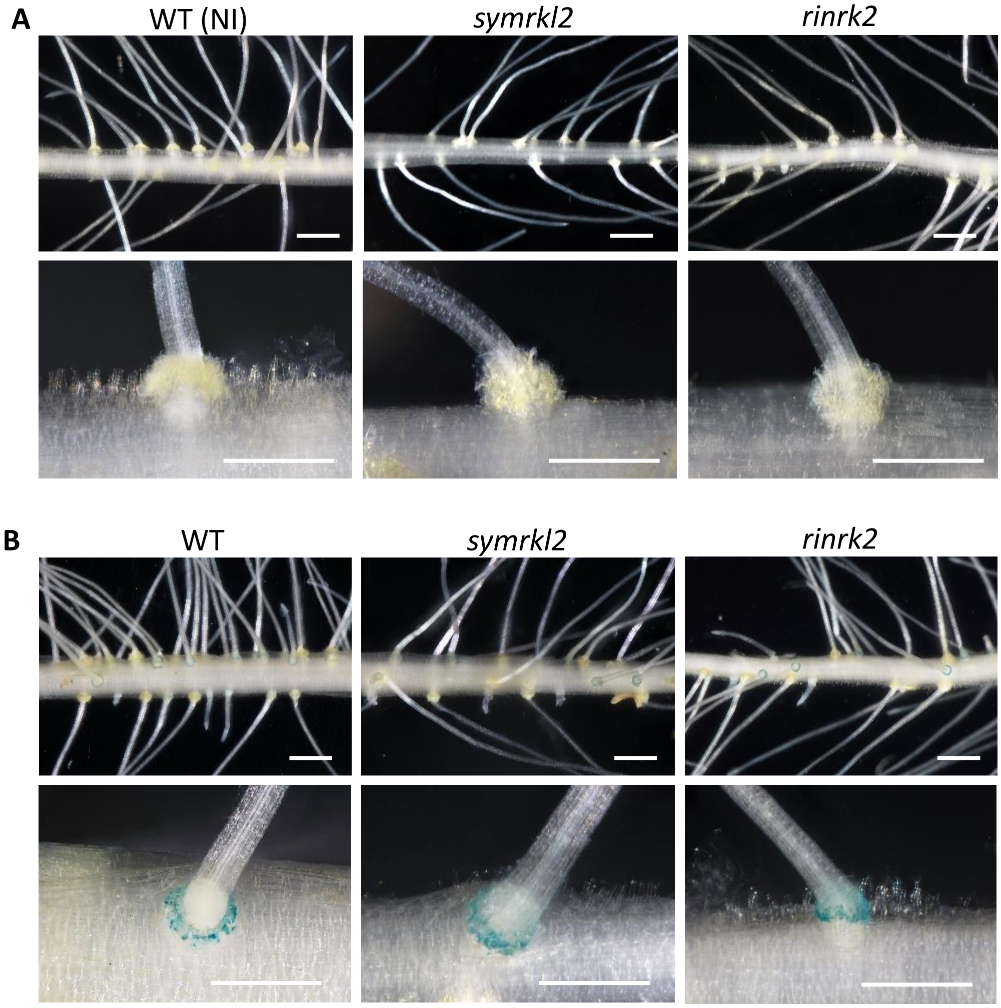


**Supplementary Figure S27.** Axillary root hair development and colonization of WT, *symrkl2* and *rinrk2* mutants. (Supports Figure 6). **A**) Axillary root hair development at lateral root bases observed at 10 day-post germination observed on whole roots of non-inoculated (NI) plants (n=8). Scale bars: 1 mm (upper panels) and 0,5 mm (lower panels). **B**) Axillary root hair colonization at 2 day-post inoculation with GUS-tagged *Bradyrhizobium* ORS278 observed on whole roots (n=8). Scale bars: 1 mm (upper panels) and 0,5 mm (lower panels).

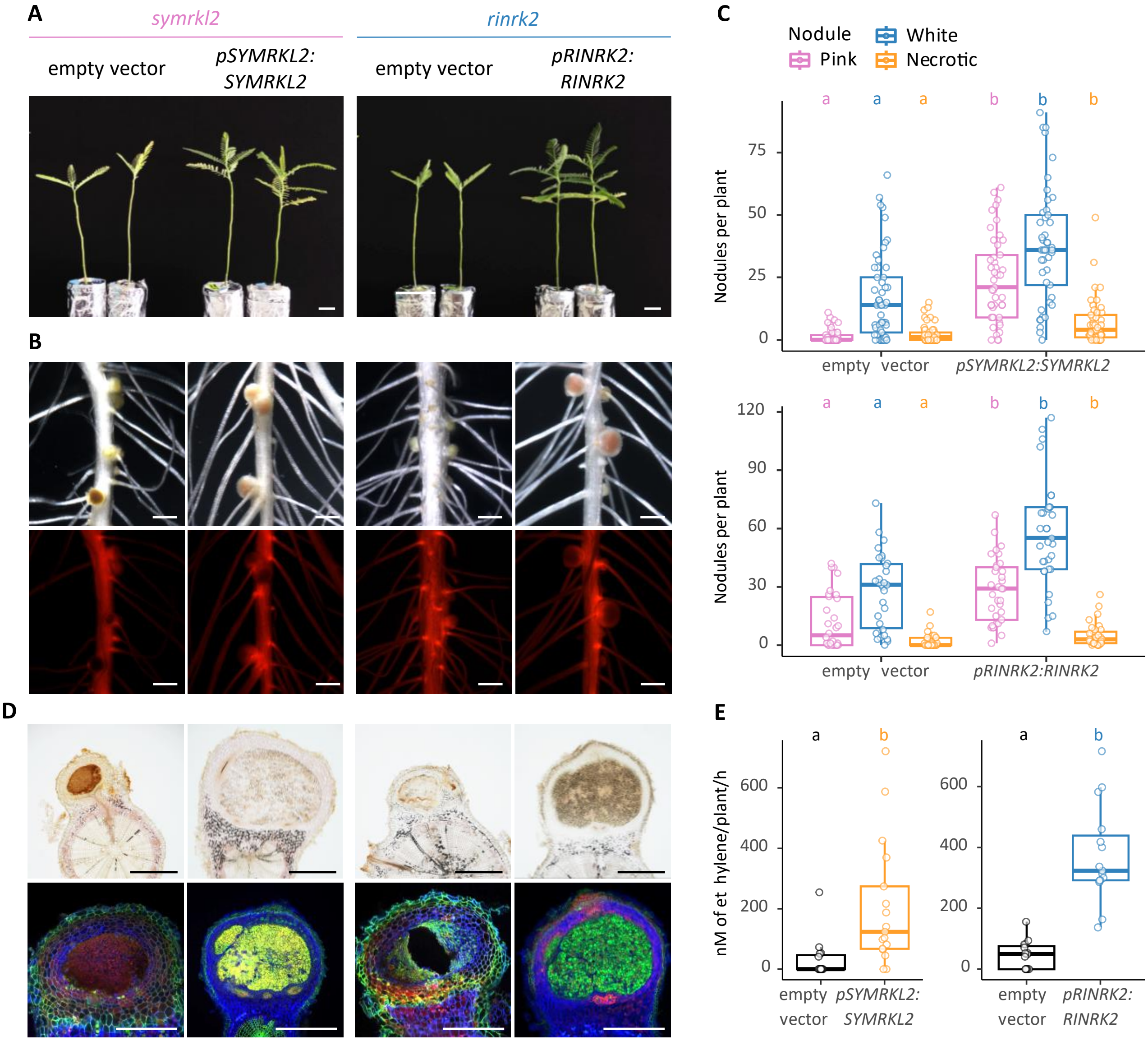


**Supplementary Figure S28.** Functional complementation of *symrkl2* and *rinrk2* mutants*.* (Supports Figure 6E,F). Hairy roots of *A. evenia* (left) *symrkl2* and (right) *rinrk2* transformed with the empty vector pCambia2200 containing the DsRed marker or (left) *pAeSYMRKL2:AeSYMRKL2* and (right) *pAeRINRK2:AeRINRK2* were generated and their respective nodulation phenotype was evaluated 21 days post-inoculation with *Bradyrhizobium* sp. ORS278. **A**) Aerial phenotype of representative plants. Scale bar: 1000 mm. **B**) Roots observed under a light stereomicroscope (top) and fluorescent stereomicroscope equipped with a DsRed filter (bottom). Scale bar: 1000 µm. **C**) Number of mature nodules (pink), nodule primordia (white) and senescent nodules (necrotic) per plants. **D**) Nodule cross sections stained with SYTO 9, propidium iodide and calcofluor were observed under light microscope (top) and confocal microscope (bottom). Scale bar: 500 µm. **E**) Acetylene reduction assay (ARA) activity (mM of ethylene produced per plant per hour). Box plots show the distribution of values obtained from individual plants, with the median (the bold segment), the interquartile range (the box from Q1 to Q3), the minimum and maximum (the whiskers). The experiment was conducted in three biological replicates. Different letters indicate significant differences between conditions as determined by analysis of variance (Kruskal-Wallis), $p<0,001$.

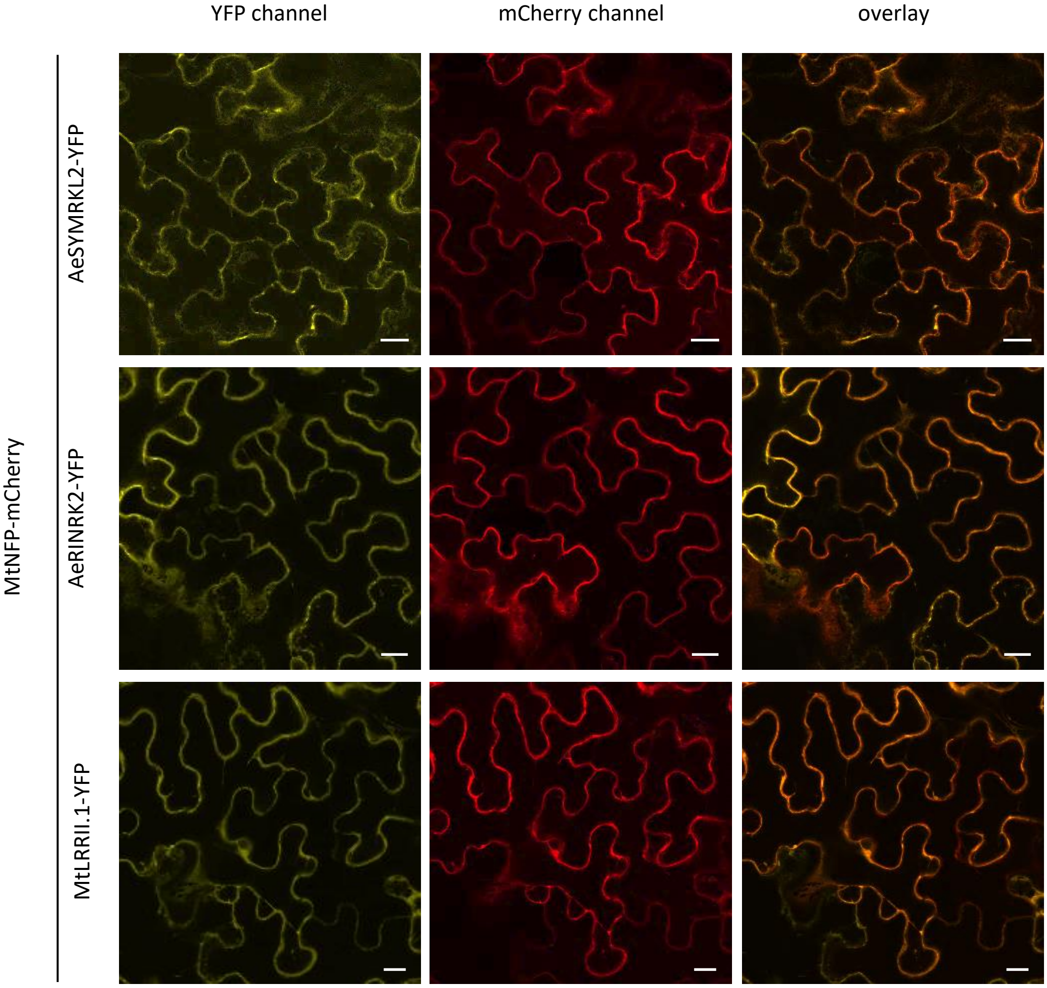



**Supplementary Figure S29.** Subcellular localization of AeSYMRKL2 and AeRINRK2. (Supports Figure 6G). Confocal microscopy observations of *N. benthamiana* leaf cells showing the subcellular localisation of AeSYMRKL2-YFP and AeRINRK2-YFP. MtLRRII.1-YFP serves as a plasma membrane marker. Scale bar: 20 µm.

```
                                                              I
LjRINRK1   -------------TTSGLVLFSSRRLRGMQFEDLLSAP-----AELIRRGKHGSLYKVML
MtRINRK1   -------------TTSGLVLLSSRKLRGLQFEDLLSAP-----AELIRRGKHGSLYKVML
AeRINRK1   -------------SSSGLVLLTSPKFKAIQFEELLSAP-----AELVWRGNHGSLYKVMI
ApRINRK1   -------------SSSGLVVLTSPKFKAMKFEELLSAP-----AELVWRGKHGSLYKVMV
LjRINRK2   MSS-------SSSSSSTLVVFSRPELKRLQLEDLLRAP-----AELIGRGRHGSLFKVML
AeRINRK2   ----------MTVNTSTLVVLSSTVSTALRIEDLLTAP-----AELIGRGLHGSLYKVML
ApRINRK2   ----------MTVNTSTLVVLSNMVSTALRFEDLLRAP-----AELIGRGIHGSLYKVML
AT2G26730  ----------GGETERNKLVFTEGGVYSFDLEDLLRAS-----AEVLGKGSVGTSYKAVL
AtRDK1     VQAFTRTDGGQLKQSSQTQLVTVDGETRLDLDTLLKAS-----AYILGTTGTGIVYKAVL
AtBIR2     QR--------LRSHKLTQVSLFQKPLVKVKLGDLMAATNNFNSENIIVSTRTGTTYKALL
AtBAK1     -------------PAEEDPEVHLGQLKRFSLRELQVASDNFSNKNILGRGGFGKVYKGRL
LjSYMRK    -------------PSKDDFFIKSVSIQAFTLEYIEVATERY--KTLIGEGGFGSVYRGTL
MtDMI2     -------------PSKDDFFIKSVSVKPFTLEYIEQATEQY--KTLIGEGGFGSVYRGTL
LjNFR1     ----------GTASATGLTSIMVAKSMEFSYQELAKATNNFSLDNKIGQGGFGAVYYAEL
MtLYK3     ----------ATGSAAGLTGIMVAKSTEFTYQELAKATNNFSLDNKIGQGGFGAVYYAEL
LjNFR5     ----------------------VSKPNVYEIDEIMEATKDFSDECKVGE----SVYKANI
MtNFP      ----------------------VSKPTMYEIDAIMEGTTNLSDNCKIGE----SVYKANI
                                            :  ..        :        :   :
                                                        glycin-rich loop

                 II                        III                     IV
LjRINRK1   DNGMVLAVKRIKDWGI-SK--QDFQRRMNMIADVKHPLVMPPVAYYCSQQEK-LLAYEFL
MtRINRK1   DNGVLLAVKRIKDWGI-SK--HEFERRMNLIAQVKHTLVMSPVAYYCSQQEK-LLAYEYL
AeRINRK1   ENGVFLAVKRIKDWGI-SK--QDFETRMELIAQVKHPNVLPLVAYYCSQQEK-LLVYEFL
ApRINRK1   ENGVVLAVKRIKDWRI-SK--QDFERRMELIAQVKHPSVLPIVAYYCSEQEK-LLVYEFL
LjRINRK2   DNGVLLAVKRINDWGI-SK--QDFERRMNKIGQVKHPYVVPLVAYYCSPQEK-LLVYEYM
AeRINRK2   DSGVFLAVKRIKDWGI-SE--QDFQRRIGKVIQVKHPYVLPPVAYYCSREEK-LLAYEYM
ApRINRK2   DNGVFLAVKRIKDWGI-SE--QDFQRRIGKVIQVVHPYVLPPVAYYCSREEK-LLAYEYM
AT2G26730  EEGTTVVVKRLKDVMA-SK--KEFETQMEVVGKIKHPNVIPLRAYYYSKDEK-LLVFDFM
AtRDK1     ENGTAFAVRRIETESCAAAKPKEFEREVRAIAKLRHPNLVRIRGFCWGDDEK-LLISDYV
AtBIR2     PDGSALAVKHLSTCKL-GE--REFRYEMNQLWELRHSNLAPLLGFCVVEEEK-FLVYKYM
AtBAK1     ADGTLVAVKRLKEERTQGGE-LQFQTEVEMISMAVHRNLLRLRGFCMTPTER-LLVYPYM
LjSYMRK    NDGQEVAVKVRSATSTQGT--REFDNEVNLLSAIQHENLVPLLGYCNESDQQ-ILVYPFM
MtDMI2     DDGQEVAVKVRSSTSTQGT--REFDNELNLLSAIQHENLVPLLGYCNEYDQQ-ILVYPFM
LjNFR1     -RGKKTAIKKMDVQAS-----TEFLCELKVLTHVHHLNLVRLIGYCV-EGSL-FLVYEHI
MtLYK3     -RGEKTAIKKMDVQAS-----SEFLCELKVLTHVHHLNLVRLIGYCV-EGSL-FLVYEHI
LjNFR5     -EGRVVAVKKIKEGGA--------NEELKILQKVNHGNLVKLMGVSSGYDGNCFLVYEYA
MtNFP      -DGRVLAVKKIKK-DA--------SEELKILQKVNHGNLVKLMGVSSDNDGNCFLVYEYA
             *   .::  .              .:  :    *  :    .         :*   .
             VALK motif

                     V                                 VIa
LjRINRK1   QNGSLFMLLYGSQSG----------NSLDWGSRLNVAAKVSKALAYMHEELSESGIAHGN
MtRINRK1   PNGSLFMLLYGSQSG----------HSLDWRSRLDVAAKIAEALAYMHEELGESGIAHGN
AeRINRK1   QNGSLFMLLYGSQHG----------QSFDWWRRLNVAANIAEALAHMHEELHESGIAHGN
ApRINRK1   QNGSLFMLLYGSHHG----------QSFDWWRRLSVAAKIAEALAHMHEELHESGIAHGN
LjRINRK2   ENGSLFQMLLGSPSG----------QSFEWGSRLKIASKIAEALAHIHEELHGSGIAHGN
AeRINRK2   DNGSLQKMLYGSQNG----------KSLDWGSRLNIAGKIAEALAYMHEELHESGIAHGN
ApRINRK2   ENGSLYKMLHGSQNG----------KSFDWGSRLNIAAKIAEALAYMHKELNESGIAHGN
AT2G26730  PTGSLSALLHGSRGS--------GRTPLDWDNRMRIAITAARGLAHLHVS---AKLVHGN
AtRDK1     PNGSLLCFFTATKASSSSSSSSSLQNPLTFEARLKIARGMARGLSYINE----KKQVHGN
AtBIR2     SNGTLHSLLDSNRGE------------LDWSTRFRIGLGAARGLAWLHHGCR-PPILHQN
AtBAK1     ANGSVASCLRERPES---------QPPLDWPKRQRIALGSARGLAYLHDHCD-PKIIHRD
LjSYMRK    SNGSLQDRLYGEPAK---------RKILDWPTRLSIALGAARGLAYLHTFPG-RSVIHRD
MtDMI2     SNGSLLDRLYGEASK---------RKILDWPTRLSIALGAARGLAYLHTFPG-RSVIHRD
LjNFR1     DNGNLGQYLHGSGKE-----------PLPWSSRVQIALDAARGLEYIHEHTV-PVYIHRD
MtLYK3     DNGNLGQYLHGIGTE-----------PLPWSSRVQIALDSARGLEYIHEHTV-PVYIHRD
LjNFR5     ENGSLAEWLFSKSSGTPN--------SLTWSQRISIAVDVAVGLQYMHEHTY-PRIIHRD
MtNFP      ENGSLEEWLFSESSKTSN-----SVVSLTWSQRITIAMDVAIGLQYMHEHTY-PRIIHRD
            .*.:   :                  : :  *  :.   : .*  ::         * :
                                                                    HRD

               VIb      VII
LjRINRK1   LKSSNILFDKNMDPRISEYGLMVAE---DDS---IS-RKKSRDNRNEIA-------ATFK
MtRINRK1   FKSSNILFDKNMNPQISEYGLMVAE---NQGV--IS-HIRSRRNKNMSA------SATFR
AeRINRK1   LKSSNILFDNNMNPFISEYGLMIAE---NRYPHVLSHHGRNLKNKKITA-------SAFK
ApRINRK1   LKSSNILFDNSLNPFISEYGLMNAD---NRYPHFLSHHAKSLKNMNITS-------NAFK
LjRINRK2   LKSSNILFGKNMDPCISEYGLMVVE---DQAQSEIS-HRRRFKNKNIAT---SHAYRTFK
AeRINRK2   LKSSNILFGKHMDLCISEYGLMVIE---NRALSTLP-HNISSRNRIVTS---ANAYSTFK
ApRINRK2   LKSSNILFGKHMDLCISEYGLMVIE---NRAISTLP-YSKSSRNRVVTS---VYAYSTFK
AT2G26730  IKASNILLHPNQDTCVSDYGLNQLF---SNS------SPPNRLAGYHAPEVLETRKVTFK
AtRDK1     IKPNNILLNAENEPIITDLGLDRLM---TPARESHT-TGPTSSSPYQPPEWSTSLKPNPK
AtBIR2     ICSSVILIDEDFDARIIDSGLARLMVPSDNNESSFM-TGDLGEFGYVAPEYSTTMLASLK
AtBAK1     VKAANILLDEEFEAVVGDFGLAKLM---DYKDTHVT-TAVRGTIGHIAPEYLSTGKSSEK
LjSYMRK    IKSSNILLDHSMCAKVADFGFSKYAP--QEGDSYVS-LEVRGTAGYLDPEYYKTQQLSEK
MtDMI2     VKSSNILLDQSMCAKVADFGFSKYAP--QEGDSYVS-LEVRGTAGYLDPEYYKTQQLSEK
LjNFR1     VKSANILIDKNLRGKVADFGLTKLI---EVGNSTLQ-TRLVGTFGYMPPGYAQYGDISPK
MtLYK3     VKSANILIDKNLRGKVADFGLTKLI---EVGNSTLH-TRLVGTFGYMPPEYAQYGDVSPK
LjNFR5     ITTSNILLDSTFKAKIANFAMARTS----------------------------TNPMMPK
MtNFP      ITTSNILLGSNFKAKIANFGMARTS----------------------------TNSMMPK
           . .  **:       : : .:                                      :
                            DFG                           APE

               IX
LjRINRK1   ADVYAFGVMLLELLTGK-------VVKNDGF--DLVQWVD-------SVVRE---EWTVE
MtRINRK1   ADIYAFGVILLELLTGK-------VVKNDGF--DLVKWVN-------SVISE---EWTAE
AeRINRK1   ADTYAFGVILLELLTGK-------VVKNDGF--DLAKWVN-------SVVRE---EWTIE
ApRINRK1   ADTYDFGVILLELLTGK-------VVKNDGF--DLADWVN-------SVVRE---EWTFE
LjRINRK2   VDTYAYGVILLQLLTGK-------IVQNNGL--NLAEWVS-------SVIRE---EWTAE
AeRINRK2   VDIYAYGVILLELLTGK-------VVQNQGF--DLVKWVS-------SVVRE---EWSAE
ApRINRK2   IDIYAYGVVLLELITGK-------VVQNQGF--DLVKWVN-------SVVKE---EWSVE
AT2G26730  SDVYSFGVLLLELLTGKSPNQ--ASLGEEGI--DLPRWVL-------SVVRE---EWTAE
AtRDK1     WDVYSFGVILLELLTSK----V-FSVDH-----DIDQFSNLSD----SAAEEN--GRFLR
AtBIR2     GDVYGLGVVLLELATGLK------AVGGEGFKGSLVDWVK-------QLESS---GRIAE
AtBAK1     TDVFGYGVMLLELITGQRAFDLARLANDDDV--MLLDWVK-------GLLKE---KKLEA
LjSYMRK    SDVFSFGVVLLEIVSGREPLN--IKRPRTEW--SLVEWAT-------PYIRG---SKVDE
MtDMI2     SDVFSFGVVLLEIVSGREPLN--IKRPRIEW--SLVEWAK-------PYIRA---SKVDE
LjNFR1     IDVYAFGVVLFELISAKNAVL------KTGE--LVAESKGLVALFEEALNKSDPCDALRK
MtLYK3     IDVYAFGVVLYELITAKNAVL------KTGE--SVAESKGLVQLFEEALHRMDPLEGLRK
LjNFR5     IDVFAFGVLLIELLTGRKAM----TTKENGE--VVMLWKDMWEIFDIEENRE---ERIRK
MtNFP      IDVFAFGVVLIELLTGKKAM----TTKENGE--VVILWKDFWKIFDLEGNRE---ERLRK
            * :  **:* :: :.                   :
```

**Supplementary Figure S30.** Sequence alignment of RINRK and related kinases with typical and atypical kinase domains. (Supports Figure 6H). The sequence alignment, which was performed using MAFFT V7, compares the kinase domains of AeRINRK and its orthologues (ApRINRK, LjRINRK, MtRINRK and At2g26730) with those of the atypical kinases BIR2 and RDK1 from *Arabidopsis thaliana*, the symbiotic kinases NFR1, NFR5, NFP, LYK3, SYMRK, and DMI2 from legules, and the typical receptor kinase AtBAK1. Key catalytic residues (glycine-rich loop, VALK motif and RD, DFG, and APE motifs) within critical motifs located in specific subunits of the kinase domain (denoted by Roman numerals) are marked by boxes. Adapted from Li et al. (2019).

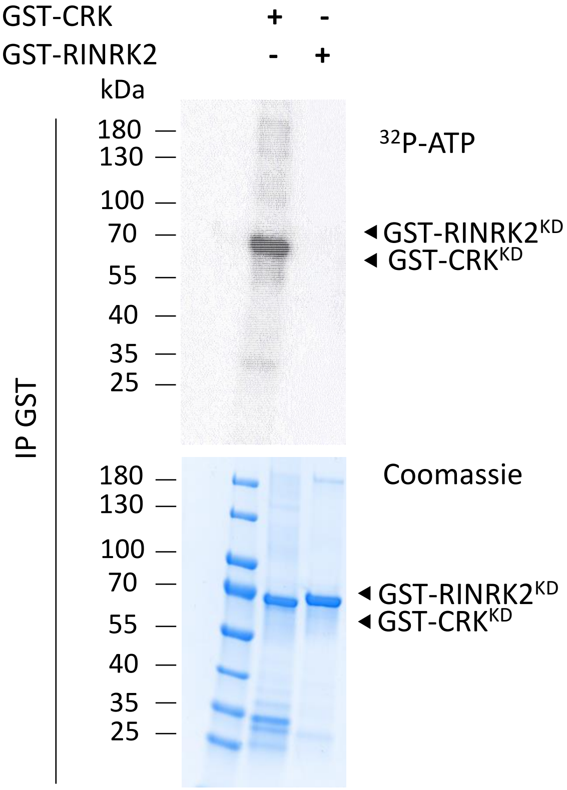


**Supplementary Figure S31.** AeRINRK2 and AeCRK kinase activities *in vitro.* (Supports Figure 6). Autoradiography showing the potent kinase activity of AeCRK and the absence of detected auto-phosphorylation activity of AeRINRK2. The kinase domains (KD) fused to a GST tag were produced in *Escherichia coli* and immunopurified using glutathione-agarose beads. *In vitro* kinase activity was assessed using radiolabeled ATP ($^{32}$P-ATP). Coomassie staining shows the high degree of purification of the proteins and served as the loading control. One of the two replicates showing similar results is shown.

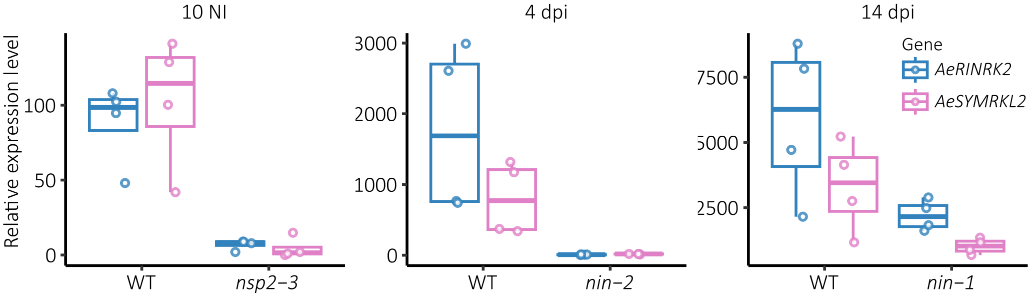


**Supplementary Figure S32.** Impact of *AeNSP2* and *AeNIN* on *AeSYMRKL2* and *AeRINRK2* expression. (Supports Figure 8A,B). RNA-Seq data on nodulation-induced gene expression in *A. evenia* wild-type (WT) and *nsp2-3*, *nin-1* and *nin-2* mutant lines were obtained from non-inoculated (NI) and inoculated (I) conditions at 4 and 14 days post-inoculation (dpi) with the photosynthetic *Bradyrhizobium* ORS278 strain. Four biological replicates were analysed per condition.

| | *pAeRINRK2:GUS* | | | | | | | | *pAeSYMRKL2:GUS* | | | | | | | |
|---|---|---|---|---|---|---|---|---|---|---|---|---|---|---|---|---|
| HA-AeNSP1 | - | + | - | - | - | - | - | - | - | + | - | - | - | - | - | - |
| HA-AeNSP2 | - | + | + | - | - | - | - | - | - | + | + | - | - | - | - | - |
| HA-MtNSP1 | - | - | - | + | - | - | - | - | - | - | - | + | - | - | - | - |
| HA-MtNSP2 | - | - | - | + | + | - | - | - | - | - | - | + | + | - | - | - |
| HA-AeNIN | - | - | - | - | - | + | - | - | - | - | - | - | - | + | - | - |
| HA-MtNIN | - | - | - | - | - | - | + | - | - | - | - | - | - | - | + | - |
| HA-MtNINΔ | - | - | - | - | - | - | - | + | - | - | - | - | - | - | - | + |

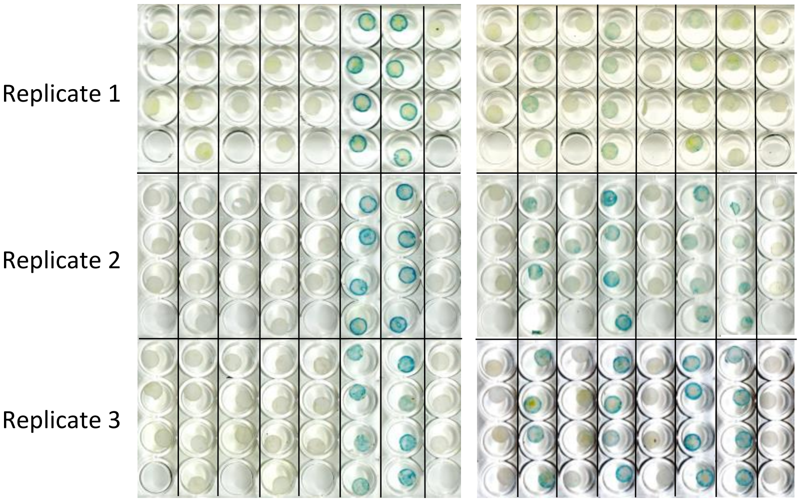



**Supplementary Figure S33.** Transactivation assay of *pAeRINRK2:GUS* and *pAeSymRKL2:GUS.* (Supports Figure 9C). The transactivation of *AeRINRK2* and *AeSYMRKL2* expression was assessed using HA-tagged NSP2 in combination with NSP1 or individually with NSP2 or NIN from *A. evenia* and *M. truncatula.* Leaves agroinfiltrated with the corresponding promoter-GUS fusion alone and HA-tagged MtNINΔ (with a deletion of the DNA-binding domain) were used as negative controls. Experiments were conducted in three biological replicates. GUS activity (blue) was revealed after histochemical staining of leaf discs for 3-6 hours.

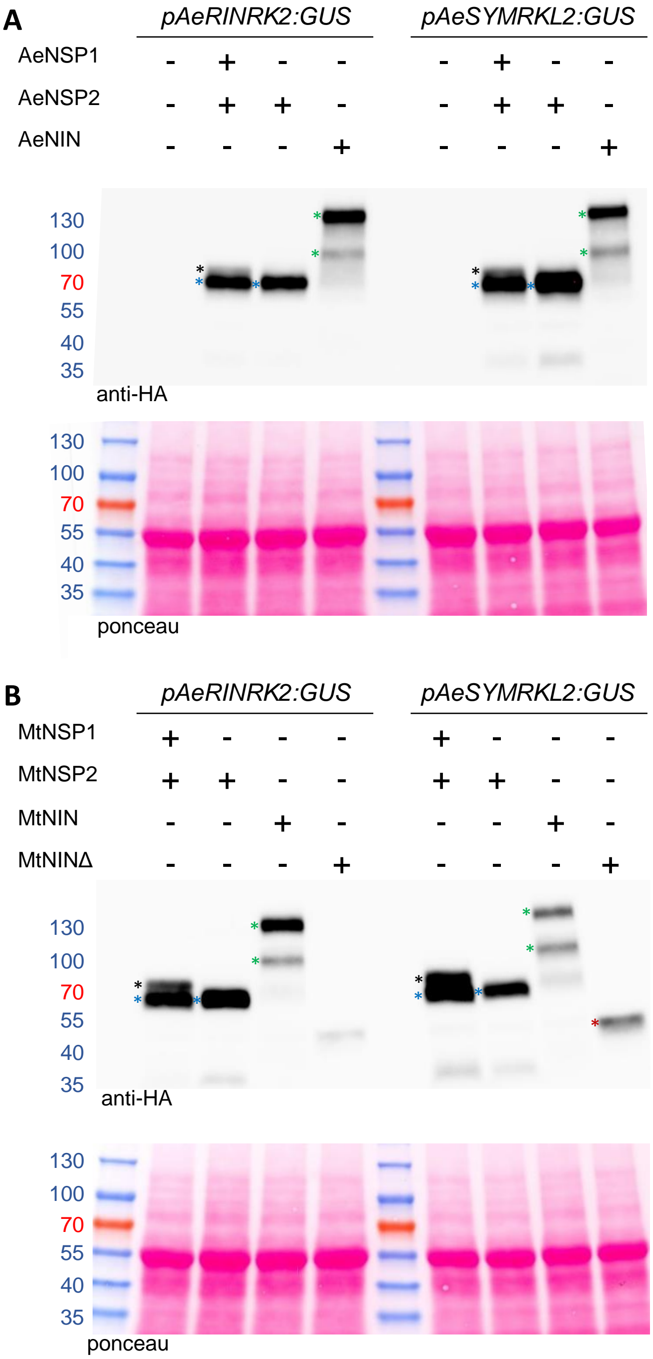


**Supplementary Figure S34.** Western blot showing the accumulation of 3x HA-tagged proteins in *N. benthamiana* cells infiltrated with *A. tumefaciens*. (Supports Figure 9C). Transactivation studies using the *pAeRINRK2:GUS* and *pAeSYMRKL2:GUS* fusions were performed in *N. benthamiana* leaves infiltrated with *A. tumefaciens* strains carrying the respective *promoter:GUS* fusions alone (-) or co-infiltrated with strains carrying 3x HA-tagged *A. evenia* (*Ae*) transcription factors (**A**) *or M. truncatula* (*Mt*) transcription factors (**B**). Pooled protein extracts from two plants from two independent experiments were used for Western blot analysis, using anti-HA antibodies (anti-HA, upper panels in **A** and **B**). The lower panels in **A** and **B** show protein loading and the molecular marker by Ponceau staining. The protein bands of AeNSP1 or MtNSP1 (black asterisks), AeNPS2 or MtNSP2 (blue asterisks), AeNIN/MtNIN (green asterisks) and MtNINΔ (red asterisk) are indicated. Molecular weight sizes (kDa) are shown on the left. See Supplementary Fig. 33 for the corresponding transactivation experiments.

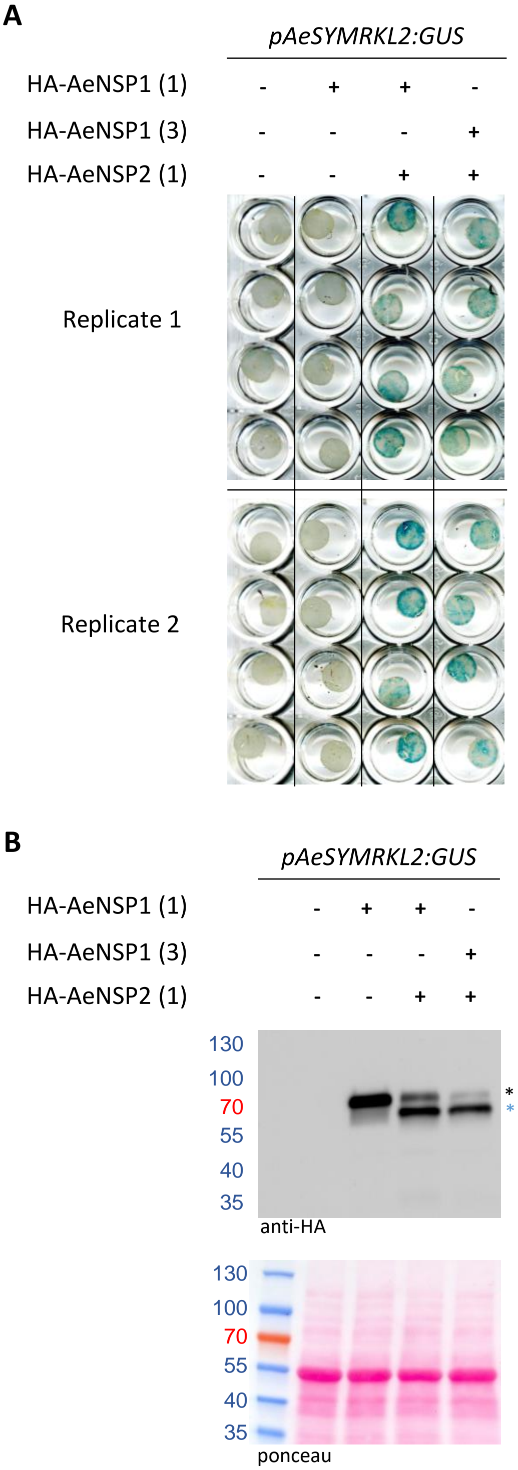


**Supplementary Figure S35.** AeNSP1 alone does not transcriptionally activate *pAeSYMRKL2:GUS.* Transactivation of *pAeSYMRKL2* was assed in *N. benthamiana* leaves infiltrated with *A. tumefaciens* strains carrying *pAeSYMRKL2:GUS* alone, used as negative control, or co-infiltrated with strains expressing HA-tagged NSP1 alone or in combination with NSP2 from *A. evenia.* Co-infiltration was conducted at a 1:1 ratio between the HA-AeNSP1 (1) and HA-AeNSP2 (1) strains, or at a 3:1 ratio for the strains HA-AeNSP1 (3) and HA-AeNSP2 (1). Results are from two independent biological replicates. **A** Transactivation of *pAeSYMRKL2:GUS* was revealed by histochemical GUS staining of leaf discs after ~3 h incubation times. **B** Western blot showing the accumulation of 3x HA-tagged NSP1 or NSP2 proteins in *N. benthamiana.* Pooled protein extracts from two independent plants per sample were used for Western blot analysis, using anti-HA antibodies (anti-HA, upper panel). The lower panel shows protein loading and molecular markers visualized by Ponceau staining. Protein bands corresponding to AeNSP1 (black asterisk) and MtNSP2 (blue asterisk) are indicated. Molecular weight sizes (kDa) are shown on the left.
