## Supplementary Tables for "Comparative transcriptomics in *Aeschynomene* legumes suggests a distinct rhizobial infection underlying Nod-independent symbiosis"

**Supplementary Table S1.** Information on the *Aeschynomene* species used in this study.

| Species | Line | Numbers of chromosomes* | Ploidy level | Genome size (1C)** | Origin | Seedbank |
|---|---|---|---|---|---|---|
| *A. evenia* | CIAT 22838 | 2n=20 | 2x | 400 Mb | Malawi | CIAT |
| *A. patula* | CPI 052332 | 2n=20 | 2x | 280 Mb | Madagascar | AusPGRIS |

*: Chomosome counting data from ref. Brottier *et al*. (2018).

**: The genome size was calculated using the conversion factor 1 pg DNA = 978 Mb on DNA content measurements obtained by flow cytometry in ref. Brottier *et al*. (2018).

**Supplementary Table S2.** PacBio Hi-Fi, Omni-C, and Nanopore sequencing data for *Aeschynomene* species.

| **PacBio HIFI sequencing data** | | | |
|---|---|---|---|
| Species | Coverage | Reads (M) | Bases (G) |
| *A. evenia* | 294 x | 662353 | 11577040183 |
| *A. patula* | 134 x | 2154760 | 37639414390 |

| **Omni-C sequencing data** | | | |
|---|---|---|---|
| Species | Coverage | Reads (M) | Bases (G) |
| *A. evenia* | 188 x | 5010281314 | 75154397100 |
| *A. patula* | 268 x | 3833221710 | 57498556500 |

**Supplementary Table S3.** Genome assembly statistics for *Aeschynomene* species.

| | *A. evenia* | *A. patula* |
|---|---|---|
| *k*-mer analysis | 332 Mb | 254 Mb |
| **Genome statistics** | **haplotype 1/haplotype 2** | **haplotype 1/haplotype 2** |
| Total assembly size (bp) | 371440078/350477083 | 372891769/363757403 |
| Longest scaffold (bp) | 41331272/41300325 | 29821583/31127661 |
| Number of contigs | 223/121 | 735/455 |
| N50 contig length (bp) | 31001699/20131573 | 14813992/22251361 |
| L50 contig count | 6/7 | 9/7 |
| Number of scaffolds | 54/27 | 149/130 |
| N50 scaffold length (bp) | 36817871/36698716 | 23131139/23174160 |
| L50 scaffold count | 7/5 | 5/5 |

**Supplementary Table S4.** Pseudomolecules length data statistics for *Aeschynomene* species.

| *A. evenia* | | | *A. patula* | | |
|---|---|---|---|---|---|
| Pseudomolecule | Size (bp) | Scaffolds* | Pseudomolecule | Size (bp) | Scaffolds* |
| Aeve01 | 38162586 | 1 | Apat01 | 24460726 | 1 |
| Aeve02 | 31269172 | 1 | Apat02 | 18985930 | 1 |
| Aeve03 | 35001683 | 1 | Apat03 | 22251361 | 1 |
| Aeve04 | 37820792 | 1 | Apat04 | 31127661 | 1 |
| Aeve05 | 40986581 | 1 | Apat05 | 27558596 | 1 |
| Aeve06 | 41331272 | 1 | Apat06 | 30664440 | 1 |
| Aeve07 | 31001699 | 1 | Apat07 | 22852858 | 1 |
| Aeve08 | 34054151 | 1 | Apat08 | 17291446 | 1 |
| Aeve09 | 36817871 | 1 | Apat09 | 23174160 | 1 |
| Aeve10 | 25628436 | 1 | Apat10 | 18795403 | 1 |
| Unknown | 6139900 | 42 | Unknown | 8744594 | 120 |
| Total | 358214143 | | Total | 245907175 | |

* Scaffolds generated by Omni-C data

**Supplementary Table S5.** Gene prediction statistics for *Aeschynomene* species.

| *Aeschynomene* species | Total genes count | Average gene length (bp) | Average CDS length (bp) | Average exons per gene | Average exon length (bp) | Average intron length (bp) |
|---|---|---|---|---|---|---|
| *A. evenia* | 31065 | 2909.36 | 1174 | 4.84 | 246.49 | 446.55 |
| *A. patula* | 28703 | 2676.77 | 1203 | 5.05 | 241.70 | 359.34 |

**Supplementary Table S6.** Statistics of protein-coding genes *in Aeschynomene* species.

| | ***A. evenia*** | | ***A. patula*** | |
|---|---|---|---|---|
| Database | Number | Percent (%) | Number | Percent (%) |
| Swissprot | 0 | 0,0 | 0 | 0,0 |
| InterPro | 28691 | 92.66 | 26114 | 91.21 |
| GO | 18385 | 59.38 | 18543 | 64.77 |
| KEGG | 15144 | 48,9 | 15148 | 52.91 |
| Annotated | 28691 | 92.66 | 26136 | 91.29 |
| Un-annotated | 2273 | 7,34 | 2494 | 8,71 |

**Supplementary Table S7.** Statistics of identified non-coding RNAs in Aeschynomene **species.**

| | | ***A. evenia*** | | | |
|---|---|---|---|---|---|
| Type | | Copy | Average length (bp) | Total length (bp) | % of genome |
| tRNA | | 723 | 73.9 | 53401 | 0.014% |
| rRNA | rRNA | 8097 | 518.5 | 4198354 | 1.130% |
| | 18S | 434 | 1798.2 | 780428 | 0.210% |
| | 28S | 437 | 5945.1 | 2597989 | 0.699% |
| | 5.8S | 7226 | 113.47 | 819936 | 0.220% |
| | | ***A. patula*** | | | |
| Type | | Copy | Average length (bp) | Total length (bp) | % of genome |
| tRNA | | 565 | 73.5 | 41535 | 0.011% |
| rRNA | rRNA | 4073 | 1373.9 | 5595903 | 1.500% |
| | 18S | 944 | 1799.85 | 1699059 | 0.455% |
| | 28S | 955 | 3821.28 | 3649325 | 0.978% |
| | 5.8S | 2174 | 113.854 | 247519 | 0.066% |

**Supplementary Table S8.** Organization of repetitive sequences in *Aeschynomene* genomes.

| | ***A. evenia*** | | | |
| --- | --- | --- | --- | --- |
| Super families of Transposable Elements | Occupied length (bp) | In total repeat (%) | In genome (%) | Repeat number |
| Class I (Retroelements) | 47454016 | 22,22 | 11,86 | 44780 |
| LINEs | 1893774 | 0,89 | 0,47 | 4001 |
| SINEs | 171234 | 0,08 | 0,04 | 172 |
| LTR-Gypsy | 43700922 | 20,46 | 10,93 | 38162 |
| LTR-Copia | 1688086 | 0,79 | 0,42 | 2445 |
| Class II (DNA transposons) | 18623229 | 8,7 | 4,64 | 41228 |
| Unclassified | 108164441 | 50,65 | 27,04 | 314356 |
| Satellites | 87765 | 0,04 | 0,02 | 138 |
| Low complexity | 880587 | 0,41 | 0,22 | 17658 |
| Simple repeats | 4591437 | 2,15 | 1,15 | 110470 |
| | 227255491 | 106,39 | 56,79 | 573410 |
| | ***A. patula*** | | | |
| Super families of Transposable Elements | Occupied length (bp) | In total repeat (%) | In genome (%) | Repeat number |
| Class I (Retroelements) | 36281374 | 34,26 | 12,95 | 40766 |
| LINEs | 2177919 | 2,05 | 0,78 | 7188 |
| SINEs | 39806 | 0,04 | 0,01 | 73 |
| LTR-Gypsy | 28289287 | 26,72 | 10,1 | 25947 |
| LTR-Copia | 5774362 | 5,45 | 2,06 | 7558 |
| Class II (DNA transposons) | 1436540 | 1,36 | 0,5 | 2645 |
| Unclassified | 56476596 | 53,34 | 20,17 | 106417 |
| Satellites | 0 | 0 | 0 | 0 |
| Low complexity | 881024 | 0,83 | 0,31 | 17786 |
| Simple repeats | 3539273 | 3,34 | 1,26 | 86753 |
| | 134896181 | 127,39 | 48,14 | 295133 |

**Supplementary Table S9.** Legume species used for the OrthoFinder analysis in legumes.

| Species | Accession | Version | Web link |
| --- | --- | --- | --- |
| *Arachis hypogaea* | Tifrunner | v2 | https://data.legumeinfo.org/Arachis/hypogaea/annotations/Tifrunner.gnm2.ann2.PVFB/ |
| *Arachis duranensis* | V14167 | v1 | https://data.legumeinfo.org/Arachis/duranensis/annotations/V14167.gnm1.ann1.cxSM/ |
| *Arachis ipaiensis* | K30076 | v1 | https://data.legumeinfo.org/Arachis/ipaensis/annotations/K30076.gnm1.ann1.J37m/ |
| *Cajanus cajan* | ICPL87119 | v2 | https://data.legumeinfo.org/Cajanus/cajan/annotations/ICPL87119.gnm2.ann1.L3ZH/ |
| *Chamaecrista fasciculata* | Golden cassia MN87 | v1 | https://data.legumeinfo.org/Chamaecrista/fasciculata/annotations/ISC494698.gnm1.ann1.G7XW/ |
| *Cicer arietanum* | CDC Frontier | v3 | https://data.legumeinfo.org/Cicer/arietinum/annotations/CDCFrontier.gnm3.ann1.NPD7/ |
| *Dalbergia odorifera* | | v1 | http://gigadb.org/search/new?keyword=dalbergia+odorifera |
| *Faidherbia albida* | | v1 | http://gigadb.org/search/new?keyword=faidherbia+albida |
| *Glycine max* | Soybean Wm82 | v5 | https://data.legumeinfo.org/Glycine/max/annotations/Wm82.gnm5.ann1.J7HW/ |
| *Lupinus albus* | White lupin Amiga | v1.0 | https://data.legumeinfo.org/Lupinus/albus/annotations/Amiga.gnm1.ann1.3GKS/ |
| *Lupinus angustifolius* | Narrowleafed lupin Tanjil | v2 | https://lupinexpress.org/data-resources-2/download/ |
| *Lotus japonicus* | Gifu | v1,2 | https://lotus.au.dk/data/download |
| *Mimosa pudica* | Mimpud_MpudA1P6 | v1 | Fichier fasta protéine fourni par Delphine |
| *Medicago truncatula* | Barrel medic MtrunA17r5.0 | r5.0 | https://www.ncbi.nlm.nih.gov/datasets/genome/GCF_003473485.1/ |
| *Phaseolus vulgaris* | Common bean G19833 | v2 | https://data.legumeinfo.org/Phaseolus/vulgaris/annotations/G19833.gnm2.ann1.PB8d/ |
| *Vigna angularis* | Cowpea Gyeongwon | v3 | https://data.legumeinfo.org/Vigna/angularis/annotations/Gyeongwon.gnm3.ann1.3Nz5/ |

**Supplementary Table S10.** Statistics of the OrthoFinder analysis in legumes.

| Species | Genes number | Genes in orthologous groups | Unclustered genes | % genes in orthogroups | Total orthologous groups |
| --- | --- | --- | --- | --- | --- |
| *Aeschynomene evenia* | 30920 | 29650 | 1270 | 95,9 | 16758 |
| *Aeschynomene patula* | 28566 | 27316 | 1250 | 95,6 | 16697 |
| *Arachis hypogaea* | 36450 | 34667 | 1783 | 95,1 | 19588 |
| *Arachis duranensis* | 67005 | 63374 | 3631 | 94,6 | 22274 |
| *Arachis ipaiensis* | 41518 | 39642 | 1876 | 95,5 | 20826 |
| *Cajanus cajan* | 29482 | 28036 | 1446 | 95,1 | 16874 |
| *Chamaecrista fasciculata* | 32832 | 31404 | 1428 | 95,7 | 15330 |
| *Cicer arietanum* | 30021 | 28489 | 1532 | 94,9 | 15416 |
| *Dalbergia odorifera* | 30202 | 27461 | 2741 | 90,9 | 16976 |
| *Faidherbia albida* | 28979 | 27029 | 1950 | 93,3 | 16727 |
| *Glycine max* | 56044 | 50582 | 5462 | 90,3 | 18137 |
| *Lupinus albus* | 29514 | 27843 | 1671 | 94,3 | 15691 |
| *Lupinus angustifolius* | 38258 | 34960 | 3298 | 91,4 | 17501 |
| *Lotus japonicus* | 33846 | 33470 | 376 | 98,9 | 15602 |
| *Mimosa pudica* | 44593 | 38996 | 5597 | 87,4 | 18621 |
| *Medicago truncatula* | 67458 | 61214 | 6244 | 90,7 | 21155 |
| *Phaseolus vulgaris* | 27197 | 26566 | 631 | 97,7 | 16283 |
| *Vigna angularis* | 26657 | 25307 | 1350 | 94,9 | 16071 |

**Supplementary TableS 11.** Summary statistics of RNA-Seq for the nodulation kinetics in *A. evenia* and *A. patula*.

| Species | Samples | Total reads | Total length | Total mapped | % hit |
|---|---|---|---|---|---|
| *A. evenia* | Ae-0dpi-1 | 36229354 | 5434403100 | 29755930 | 82.55% |
| | Ae-0dpi-2 | 42035208 | 6305281200 | 34318994 | 82.25% |
| | Ae-0dpi-3 | 47573816 | 7136072400 | 40979306 | 86.60% |
| | Ae-0dpi-4 | 73637240 | 11045586000 | 58823564 | 80.61% |
| | Ae-2dpi-1 | 59184166 | 8877624900 | 48950421 | 83.03% |
| | Ae-2dpi-2 | 54846290 | 8226943500 | 45172118 | 82.89% |
| | Ae-2dpi-3 | 42549324 | 6382398600 | 36584933 | 86.39% |
| | Ae-2dpi-4 | 68211090 | 10231663500 | 49846500 | 73.36% |
| | Ae-3dpi-1 | 39979842 | 5996976300 | 15021440 | 37.76% |
| | Ae-3dpi-2 | 40152774 | 6022916100 | 33770923 | 84.60% |
| | Ae-3dpi-3 | 37907200 | 5686080000 | 33547689 | 88.89% |
| | Ae-3dpi-4 | 73646938 | 11047040700 | 62529383 | 85.39% |
| | Ae-4dpi-1 | 41154572 | 6173185800 | 34664820 | 84.58% |
| | Ae-4dpi-2 | 42905832 | 6435874800 | 35276909 | 82.69% |
| | Ae-4dpi-3 | 46553816 | 6983072400 | 34261842 | 73.78% |
| | Ae-4dpi-4 | 63274074 | 9491111100 | 54125056 | 85.87% |
| | Ae-5dpi-1 | 53499024 | 8024853600 | 45979243 | 86.38% |
| | Ae-5dpi-2 | 40366062 | 6054909300 | 34249166 | 85.29% |
| | Ae-5dpi-3 | 31989400 | 4798410000 | 27054035 | 85.03% |
| | Ae-5dpi-4 | 53168894 | 7975334100 | 41045622 | 77.72% |
| | Ae-7dpi-1 | 59139228 | 8870884200 | 54288241 | 91.99% |
| | Ae-7dpi-2 | 48828684 | 7324302600 | 40280950 | 82.94% |
| | Ae-7dpi-3 | 34997074 | 5249561100 | 28105194 | 80.81% |
| | Ae-7dpi-4 | 56369144 | 8455371600 | 46305469 | 82.84% |
| | Ae-14dpi-1 | 52522788 | 7878418200 | 46393247 | 88.74% |
| | Ae-14dpi-2 | 49934112 | 7490116800 | 43996393 | 88.47% |
| | Ae-14dpi-3 | 36425330 | 5463799500 | 30026719 | 83.00% |
| | Ae-14dpi-4 | 59809988 | 8971498200 | 48823025 | 82.37% |
| *A. patula* | Apat-0dpi-1 | 47461340 | 7119201000 | 37332669 | 79.21% |
| | Apat-0dpi-2 | 48595900 | 7289385000 | 38967226 | 80.46% |
| | Apat-0dpi-3 | 37418476 | 5612771400 | 34360926 | 92.12% |
| | Apat-0dpi-4 | 32957024 | 4943553600 | 28403352 | 86.71% |
| | Apat-2dpi-1 | 48410818 | 7261622700 | 39060206 | 84.53% |
| | Apat-2dpi-2 | 47391272 | 7108690800 | 38156201 | 83.99% |
| | Apat-2dpi-3 | 36983094 | 5547464100 | 29114551 | 92.66% |
| | Apat-2dpi-4 | 47344084 | 7101612600 | 40958096 | 72.63% |
| | Apat-3dpi-1 | 39588778 | 5938316700 | 33104482 | 81.35% |
| | Apat-3dpi-2 | 44749752 | 6712462800 | 37459993 | 81.00% |
| | Apat-3dpi-3 | 39201424 | 5880213600 | 31812133 | 79.24% |
| | Apat-3dpi-4 | 83972264 | 12595839600 | 77005444 | 87.02% |
| | Apat-4dpi-1 | 70954344 | 10643151600 | 61259217 | 84.13% |
| | Apat-4dpi-2 | 43400834 | 6510125100 | 37037693 | 84.23% |
| | Apat-4dpi-3 | 36233814 | 5435072100 | 29595598 | 81.39% |
| | Apat-4dpi-4 | 51917768 | 7787665200 | 10524218 | 92.03% |
| | Apat-5dpi-1 | 50705052 | 7605757800 | 44358933 | 86.86% |
| | Apat-5dpi-2 | 37631892 | 5644783800 | 31755211 | 85.69% |
| | Apat-5dpi-3 | 45717942 | 6857691300 | 38167055 | 82.05% |
| | Apat-5dpi-4 | 61707006 | 9256050900 | 50572973 | 20.34% |
| | Apat-7dpi-1 | 38203692 | 5730553800 | 34133024 | 87.71% |
| | Apat-7dpi-2 | 45990020 | 6898503000 | 40746303 | 84.77% |
| | Apat-7dpi-3 | 34697318 | 5204597700 | 27880362 | 83.97% |
| | Apat-7dpi-4 | 69543102 | 10431465300 | 55841912 | 82.35% |
| | Apat-14dpi-1 | 46753874 | 7013081100 | 39381335 | 89.63% |
| | Apat-14dpi-2 | 47499210 | 7124881500 | 39707472 | 88.98% |
| | Apat-14dpi-3 | 48295036 | 7244255400 | 44641196 | 81.12% |
| | Apat-14dpi-4 | 69119174 | 10367876100 | 49913284 | 80.84% |

**Supplementary Table S12.** Summary statistics of gene clusters obtained with Capushe for the nodulation kinetics in *Aeschynomene* species.

| Species | Cluster | n genes | Category |
| --- | --- | --- | --- |
| *A. evenia* | 1 | 124 | Down |
| | 2 | 593 | Down |
| | 3 | 79 | Up |
| | 4 | 34 | Up |
| | 5 | 12 | Up |
| | 6 | 76 | Up |
| | 7 | 505 | Up |
| | 8 | 23003 | - |
| *A. patula* | 1 | 35 | Down |
| | 2 | 391 | Down |
| | 3 | 1836 | Down |
| | 4 | 32 | Up |
| | 5 | 5 | Up |
| | 6 | 37 | Up |
| | 7 | 26 | Up |
| | 8 | 59 | Up |
| | 9 | 82 | Up |
| | 10 | 150 | Up |
| | 11 | 332 | Up |
| | 12 | 1146 | Up |
| | 13 | 20317 | - |

**Supplementary Table S13.** *Aeschynomene evenia* nodulation mutants used in this study.

| Gene | Mutant | Allele | Mutation effect | | Genetic determinism | | Mutation sequencing on F2 mutant plants | Reference |
| --- | --- | --- | --- | --- | --- | --- | --- | --- |
| | | | **Nucleotide change** | **Amino-acid change** | **F2 WT:mutant** | **(*, P> 0.05)** | | |
| *AeNIN* (Aeseve07g00080) | A21 | *nin-1* | $A_{2105}$ to T | $Gln_{702}$ to Leu | F2 443:143 | 3:1* | 98%* | Quilbé 2022 |
| | E26i | *nin-2* | $C_{1919}$ to T | $Q_{352}$ to STOP | F2 191:55 | 3:1* | 20/20** | Quilbé 2022 |
| *AeNSP2* (Aeseve08g10250) | M30 | *nsp2-3* | $G_{1545}$ to A | $W_{515}$ to STOP | F2 553:84 | 7:1* | 100%* | Quilbé 2021 |
| *AeRINRK2* (Aeseve01g17720) | D41 | *rinrk2* | $G_{1167}$ to A | $W_{389}$ to STOP | F2 437:87 | 7:1* | 100%* | This study |
| *AeSYMRKL2* (Aeseve05g34620) | AB3 | *symrkl2* | $G_{239}$ to A | $W_{80}$ to STOP | F2 392:70 | 7:1* | 100%* | This study |

Note: Mutations were searched and identified on F2 Nod- plants either (*) by Mapping-by-Sequencing or (**) by PCR amplication and sequencing.

**Supplementary Table S14.** Summary statistics of RNA-Seq for *nsp2* and *nin* mutants in ***A. evenia***.

| Experiment | Line | Samples | Total reads | Total length | Total mapped | % hit |
| --- | --- | --- | --- | --- | --- | --- |
| *NSP2*-dependent transcriptome | WT | Ae-WT-T10-1 | 65112234 | 9766835100 | 61617484 | 94.98% |
| | | Ae-WT-T10-2 | 25466952 | 3820042800 | 24406762 | 96.16% |
| | | Ae-WT-T10-3 | 47893210 | 7183981500 | 45573840 | 95.64% |
| | | Ae-WT-T10-4 | 35194510 | 5279176500 | 32436773 | 92.94% |
| | *nsp2-3* | Ae-M30-T10-1 | 34196316 | 5129447400 | 32614208 | 95.78% |
| | | Ae-M30-T10-2 | 66316968 | 9947545200 | 62905823 | 95.25% |
| | | Ae-M30-T10-3 | 80649208 | 12097381200 | 76157926 | 94.94% |
| | | Ae-M30-T10-4 | 54484378 | 8172656700 | 52054996 | 95.87% |
| *NIN*-dependent transcriptome | WT | Ae-WT-0dpi-1 | 35971100 | 5395665000 | 34107403 | 95.23% |
| | | Ae-WT-0dpi-2 | 31791960 | 4768794000 | 30297252 | 95.66% |
| | | Ae-WT-0dpi-3 | 81872172 | 12280825800 | 78206858 | 95.84% |
| | | Ae-WT-0dpi-4 | 58891396 | 8833709400 | 55581675 | 94.87% |
| | | Ae-WT-4dpi-1 | 43825548 | 6573832200 | 41615591 | 95.40% |
| | | Ae-WT-4dpi-2 | 28861272 | 4329190800 | 27744086 | 96.45% |
| | | Ae-WT-4dpi-3 | 67298082 | 10094712300 | 63531065 | 94.90% |
| | | Ae-WT-4dpi-4 | 76343028 | 11451454200 | 69755053 | 91.84% |
| | | Ae-WT-14dpi-1 | 60491162 | 9073674300 | 57942309 | 96.13% |
| | | Ae-WT-14dpi-2 | 67027624 | 10054143600 | 63722475 | 95.53% |
| | | Ae-WT-14dpi-3 | 33603992 | 5040598800 | 31764718 | 95.01% |
| | | Ae-WT-14dpi-4 | 60847228 | 9127084200 | 57803400 | 95.49% |
| | *nin-2* | Ae-E26i-4dpi-1 | 51739456 | 7760918400 | 48296975 | 93.92% |
| | | Ae-E26i-4dpi-2 | 89097366 | 13364604900 | 83955448 | 94.74% |
| | | Ae-E26i-4dpi-3 | 45214788 | 6782218200 | 42038747 | 93.67% |
| | | Ae-E26i-4dpi-4 | 72375058 | 10856258700 | 68390892 | 94.96% |
| | *nin-3* | Ae-A21-14dpi-1 | 47367912 | 7105186800 | 44637908 | 94.83% |
| | | Ae-A21-14dpi-2 | 105985432 | 15897814800 | 99077634 | 94.09% |
| | | Ae-A21-14dpi-3 | 56158372 | 8423755800 | 54324230 | 96.99% |
| | | Ae-A21-14dpi-4 | 68665472 | 10299820800 | 64148455 | 94.13% |

**Supplementary Table S15.** Summary statistics of RNA-Seq for nitrate effect in ***A. evenia*** and *A. patula*.

| Species | Samples | Total reads | Total length | Total mapped | % hit |
| --- | --- | --- | --- | --- | --- |
| *A. evenia* | Ae-0mM-1 | 61579618 | 9236942700 | 54792762 | 89.61% |
| | Ae-0mM-2 | 70652900 | 10597935000 | 63340143 | 90.19% |
| | Ae-0mM-3 | 60063326 | 9009498900 | 51881945 | 87.27% |
| | Ae-0mM-4 | 54309612 | 8146441800 | 47558666 | 88.43% |
| | Ae-05mM-1 | 54149904 | 8122485600 | 46567253 | 86.93% |
| | Ae-05mM-2 | 66231078 | 9934661700 | 60254086 | 91.51% |
| | Ae-05mM-3 | 57511140 | 8626671000 | 49819436 | 87.64% |
| | Ae-05mM-4 | 55778650 | 8366797500 | 49431515 | 89.50% |
| | Ae-5mM-1 | 49842902 | 7476435300 | 43992083 | 89.09% |
| | Ae-5mM-2 | 54868528 | 8230279200 | 46304392 | 85.06% |
| | Ae-5mM-3 | 59265854 | 8889878100 | 54693059 | 92.76% |
| | Ae-5mM-4 | 65746304 | 9861945600 | 55197795 | 85.02% |
| *A. patula* | Apat-0mM-1 | 63898086 | 9584712900 | 60326363 | 94.68% |
| | Apat-0mM-2 | 51417206 | 7712580900 | 43956492 | 86.50% |
| | Apat-0mM-3 | 59772884 | 8965932600 | 52192393 | 88.13% |
| | Apat-0mM-4 | 63460230 | 9519034500 | 59914160 | 94.68% |
| | Apat-05mM-1 | 63038678 | 9455801700 | 56477453 | 90.31% |
| | Apat-05mM-2 | 53841842 | 8076276300 | 45293084 | 85.51% |
| | Apat-05mM-3 | 73875048 | 11081257200 | 68664361 | 93.41% |
| | Apat-05mM-4 | 54339166 | 8150874900 | 50807433 | 93.93% |
| | Apat-5mM-1 | 64458252 | 9668737800 | 60950580 | 94.81% |
| | Apat-5mM-2 | 60351790 | 9052768500 | 52147104 | 87.24% |
| | Apat-5mM-3 | 52288370 | 7843255500 | 46936262 | 90.45% |
| | Apat-5mM-4 | 43968724 | 6595308600 | 35639355 | 82.52% |

**Supplementary Table S16.** Primer sequences used for PCR amplification and cloning.

| Purpose | Approach | Primer name | Sequence (5'-3') |
| --- | --- | --- | --- |
| *AeSYMRKL2* promoter | GeneCust synthesis | Supplementary File 3 | |
| *AeRINRK2* promoter | GeneCust synthesis | Supplementary File 3 | |
| *AeSYMRKL2* CDS (Stop codon) | GeneCust synthesis | Supplementary File 3 | |
| *AeRINRK2* CDS (Stop codon) | GeneCust synthesis | Supplementary File 1 | |
| *SP-3HA-AeSYMRKL2* CDS (Stop codon) | GeneCust synthesis | Supplementary File 3 | |
| *AeSYMRKL2* CDS (no Stop codon) | GoldenGate | BSAI-SYMRKL2noSTOP-F | AAGGTCTCCCAAAATGGCAAGCCCTCCAAGAAA |
| | | BSAI-SYMRKL2noSTOP-R | ACGGTCTCGCACCTCCATAGCATAGGTAGTGTA |
| *AeRINRK2* CDS (no Stop codon) | GoldenGate | BSAI-RINRKnoSTOP-F | AAGGTCTCCCAAAATGAGTTCTGCAGAAATGGTTCTA |
| | | BSAI-RINRKnoSTOP-R | ACGGTCTCGCACCAACTCTGTCTCCTGAATCAA |
| *AeRINRK2* kinase | GoldenGate | BamHI-RINRKkin-F | GGATCCAGGAAATGCAAGAAATCC |
| | | Notl-RINRKkin-R | GCGGCCGCCTAAACTCTGTCTCCTGAATC |
| *ApSYMRKL2* promoter | GoldenGate | AB_Prom_AaSYMRKL2-F | GCGGTCTCGAAATCTGTTAAGATTTCTAGTTGT |
| | | AB_Prom_AaSYMRKL2-R | ACGGTCTCCTTTGTGGAAAGAACAGCAACAAAA |
| *ApRINRK2* promoter | GoldenGate | AB_Prom_AaRINRK2-F | ACGGTCTCGAAATGGTTTTGAAAACTAGTGTGACATGTGG |
| | | AB_Prom_AaRINRK2-R | ACGGTCTCCTTTGAGATTGTTTAGTTTTGATGAG |
| *AeNIN* CDS | Gateway | AeNIN_F | CACCATGGAATACGGTGGTGGTGC |
| | | AeNIN_R | TTAGGATGGGGGGCAGGTGG |
| | | AeNIN-Tq_R2 | TTAGGCCTTGGTTCGTCTCTTGT |
| *AeNSP1* CDS | Gateway | AeNSP1_F | CACCATGACCATGGAACCAAATCCAACACC |
| | | AeNSP1_R | CTAAAGCCGAGAAGCTAATGCTGAGC |
| *AeNSP2* CDS | Gateway | AeNSP2_F | CACCATGACAACGAGTTTATTCAGTTCA |
| | | AeNSP2_R | TCAGTGAAGAGCAGTAGGGTCGG |
