## Supplementary Notes for "Comparative transcriptomics in *Aeschynomene* legumes suggests a distinct rhizobial infection underlying Nod-independent symbiosis"

### **Supplementary Note S1.** Plant nodulation and nitrate treatment.

#### Flow cytometry analyses

Roots and nodules were harvested at 21 dpi from wild-type and mutant *Aeschynomene* plants. Free-living bradyrhizobia were cultivated on YM solid medium. For each condition, technical triplicates were prepared.

To assess bacterial ploidy, one to three nodules were collected and ground in 500 µl of Bacteroids Extraction Buffer. The preparation was filtered through a 50 µm nylon membrane and then heat-shocked at 70°C for 10 minutes. To assess nodule cell ploidy, ten nodules were collected and ground in 500 µl Gif Nuclei-isolation Buffer. The preparation was filtered through a 50 µm nylon membrane.

Finally, all sample types were labelled with 50 µg/ml of propidium iodide (PI) for 20 minutes at at 4°C, after which they were analysed using a Cytoflex S (Beckman-Coulter). Ploidy was calculated by taking the geometric mean of the PI fluorescence from each peak, and dividing it by the geometric mean of either the 1C peak in the case of bacteroids or the 2C peak in the case of plant cells.

### **Supplementary Note S2.** Genome estimation, assembly and scaffolding.

#### Chloroplast and mitochondrial genomes

The chloroplast genome was reconstructed by aligning HiFi reads with Minimap2 v2.24 (Li et al. 2018) after which the circularity was manually corrected. The sequence was then polished using Pilon v1.23 (Walker et al. 2014), and processed using Samtools v1.16.1 (Danacek et al. 2021). Mitochondrial sequences were identified by aligning *Arachis hypogaea* mitochondrial proteins and CDS using Miniprot v0.5 (Li et al. 2023) and Minimap2 v2.24 (Li et al. 2018).

### **Supplementary Note S3.** Species tree reconstruction and Orthogroup inference.

#### Species tree reconstruction

To position the two *Aeschynomene* species within a legume species tree, orthologous protein sequences of 7843 genes were extracted from the ODB12 Fabales database using BUSCO v5.8.3 (Manni et al. 2021). All single-copy and multi-copy sequences were then extracted from each species. To increase species occupancy across the dataset, only BUSCO genes identified in > 70% of the species were retained. The data set was enriched with single-copy markers by retaining only genes that were present as single-copy in at least 80% of the species. The sequences were then aligned using MAFFT v705 (Katoh et al. 2013) with the default parameters. The alignments were trimmed using trimAl v1.4.1(Capella et. 2009) to remove columns with more than 75% missing data (-gt 0.25). To reduce the impact of gene tree errors, genes with an alignment length < 200 bp after trimming were removed.

A maximum likelihood phylogenetic tree was estimated for each of the remaining 1324 markers using IQ-Tree v2.2.2.6 (Minh et al. 2020) with the standard substitution model selection. To remove potential spurious homologs and pseudogenes, TreeShrink v1.3.9 (Mai et al. 2018) was used to detect abnormally long branches with a false positive rate of 0.05 (-q 0.05), and these were then excluded from the trees. Finally, a multigene coalescent species tree was inferred from the filtered gene trees using Astral-Pro3 v1.19.3.5 (Zhang et al. 2025; Tabatabaee et al.2023).

### **Supplementary Note S4.** RNA sequencing and data analysis.

#### Gene network inference

Gene regulatory network inference was performed based on data coming from the four datasets (nodulation kinetics, nitrogen dosage, *nsp2* mutant, and *nin* mutants). To allow for comparable expression levels across the datasets, the raw data were used and re-normalized altogether using the TMMwsp normalization strategy of the R/Bioconductor package edgeR (Chen et al. 2025), according to a quality control strategy based on PCA visualization. Then, the expressions were log-transformed and the 4 datasets were prepared for network inference:

- Dataset 1: *nsp2* mutant and WT samples from the *nsp2* experiment, WT samples from the nitrogen experiment (all at time step 0), and WT samples of the *nin* experiment (all at time step 0),
- Dataset 2: *nin-3* mutant and WT samples of the *nin* experiment at time step 4,
- Dataset 3: *nin-1* mutant and WT samples of the *nin* experiment at time step 14,
- Dataset 4: *nin* mutants and WT samples of the *nin* experiment at time step 14 but with *nin* expression at time step 4.

The genes targeted by *NSP2* and *NIN* were inferred separately. More precisely, for each of the four datasets, the R/Bioconductor package GENIE3 (based on random forest) (Huynh et al. 2010) was used. This method was chosen as it has previously been shown to perform well with batch gene expression datasets (Marbach et al. 2012). Dataset 1 is based on the difference between *nsp2* mutant and WT samples at time step 0, and was used to infer the regulatory network of *NSP2* with all genes except *NSP2* being considered potential targets by the method, and *NSP2* considered as the sole predictor. Dataset 2, Dataset 3, and Dataset 4 build, respectively, on the contrast between *nin* mutants and WT samples at time steps 4 and 14, as well as the expected kinetic induced by *NIN* expression at time step 4 on the expression of its potential targets at time step 14. These three datasets were analysed separately using GENIE3, with all genes except *NIN* as potential targets and *NIN* at the sole predictor.

Finally, an edge was inferred between *NSP2* (resp. *NIN*) and a target gene if the importance score of the predictor-target pair (as given by GENIE3) was greater than a certain threshold. More precisely, target genes were defined as those whose importance score when paired with *NSP2* or *NIN* ranked within the top 25% of all scores. For *NSP2*, this selection is based on the results of Dataset 1, whereas for *NIN*, the mean score across the other 3 datasets is used.

### **Supplementary Note S5.** Cloning and plasmid constructions.

#### Constructs obtained and used in this study

For the complementation studies of the *symrkl2* and *rinrk2* mutants, the *AeSYMRKL2* and *AeRINKR2* coding sequences (CDS), along with their 2022 pb and 1213 pb upstream promoter regions were synthesized and cloned into the pUC57-BSAI-free vector by GeneCust (www.genecust.com). The promoter of each gene and it’s corresponding CDS were then assembled into the pCambia2200-DsRed

CR1 vector using Golden Gate cloning. In this vector, the DsRed Gene serves as a fluorescent marker to facilitate plant transformation.

To validate the GPI anchor of AeSYMRKL2, the signal peptide (amino acids 1 to 25, identified using SignalP) was fused to a triple hemagglutinin tag (3HA), followed by a GGG linker and the remaining of the *AeSYMRKL2* CD. This sequence was synthesised by GeneCust, and cloned in the pUC57-BSAI-free vector. The sequence was flanked by Golden Gate recognition sites which were used to clone the construct into the binary vector pCAMBIA2200 CR2 downstream of the p*LjUbi* promoter, using Golden Gate assembly.

To analyse the subcellular localisation of proteins *in Nicotiana benthamiana* leaves, the open reading fraome (ORFs) of *AeSYMRKL2* and *AeRINRK2* were amplified, excluding the STOP codon, and initially cloned into the pMiniT 2.0 intermediate vector. These CDSs, along with the *MtLRRII.1* control CDS, were subsequently assembled into the pCAMBIA2200 CR2 vector downstream of the p*LjUbi* promoter and fused to a *YFP* tag via Golden Gate cloning. Additionally, the p*LjUbi:MtNFPmCherry* construct was generated as a control. The p*LjUb*i promoter, the *MtLRRII.1* CDS, the *MtNFP* CDS and protein tag modules were sourced from a construct library previously developped (Fliegmann et al. 2016).

For *in vitro* kinase activity experiments, the predicted kinase domain of AeRINRK2 (R279-V636) was synthetized with BamHI-NotI flanked sequences and cloned into the Puc57 plasmid by GeneCust (www.genecust.com) (Supplementary File S3). Then, it was cloned into a modified pCDFDuet-1 vector (Novagen), as previously described for the cloning of AeCRK kinase (Quilbé et al., 2022a).

For *in planta* kinase activity experiments, *AeRINRK2* was fused to the *YFP* tag in the pCambia2200 vector. *AeCRK* and its kinase inactive variant, AeCRKG359E, were used as positive and negative controls, respectively, as previously described (Quilbé et al. 2022; Horta Araújo et al. 2025).

To investigate the expression of *AeSYMRKL2*, *AeRINRK2*, *ApSYMRKL2* and *ApRINRK2* in the hairy root system, multiple constructs were generated. The *ApSYMRKL2* and *ApRINKR2* promoters (1318 bp and 870 bp upstream of the start codon, respectively), were amplified by PCR from *A. patula* genomic DNA (gDNA). The amplified fragments were cloned into the pMiniT 2.0 vector (NEB PCR Cloning Kit, New England Biolabs). All promoter sequences were then fused to the GUS reporter gene using Golden Gate assembly with the pCambia2200-DsRed CR1 vector.

The empty vector pCambia2200-DsRed CR1, was used as a control for transformation and tissue-specific expression assays.

p35S:NSP1, p35S:NSP2, p35S:NIN, and p35S:NINΔ fusion constructs used in *N. benthamiana* transient assays were obtained after Gateway LR clonase recombination of respective transcription factor sequences from pENTR™ / D-TOPO™ Gateway donor vectors (Invitrogen) into the PAM-PAT p35S:3xHA-gateway destination vector similar as to previously described (Cerri et al. 2012).

### **Supplementary Note S6.** Analysis of complementation and promoter-GUS of *Aeschynomene* transformed hairy roots.

#### Hairy root transformation of *Aeschynomene* species with *Agrobacterium rhizogenes*

The hairy root transformation of *A. evenia* was performed using the established protocol (Quilbé et al. 2021), whereby the radicles of two-day-old seedlings are sectioned and the wounded region is placed directly in contact with *A. rhizogenes* Arqual harbouring the desired plasmid.

The transformation protocol used for *A. evenia* is not not effective for *A. patula*. However, we successfully adapted the stab inoculation method initially developed for *Vicia hirsuta* (Quandt et al. 1993) for this latter species. Two-day-old *A. patula* seedlings were placed on solid Murashige and

Skoog (MS) (Murashige and Skoog basal salt mixture; Duchefa (NL) medium and wounded four times on the hypocotyl with a sterile needle (0,6x25mm). The punctured seedlings were then incubated in a suspension of *A. rhizogenes* ($OD_{600} = 0.8$). After four hours of co-culture, the seedlings were transferred onto solid MS medium for two days in the dark at 20 °C.

After the initial *A. rhizogenes* infection period, the *A. evenia* and *A. patula* seedlings were transferred twice over a two-week period onto solid MS medium supplemented with 300 µg/mL cefotaxime. Plants carrying transgenic hairy roots were then transferred to covered glass tubes containing liquid buffered nodulation medium supplemented with 1 mM $KNO_3$. Seven days after transfer, plants were inoculated with the appropriate *Bradyrhizobium* strain, following standard procedures, and were monitored for nodule formation.

### **Supplementary Note S7.** Transactivation assays.

#### Western blot analyses

As previously described (Guillory et al., 2024), *N. benthamiana* leaf discs were ground using a MM400 crusher (Retsch) and resuspended in Laemmli 2X sample buffer. Proteins were separated by SDS-PAGE wih a 4–15% Mini-PROTEAN precast gel (Bio-Rad, USA) and subsequently transfered onto a nitrocellulose membrane (Bio-Rad) using a Trans-Blot Turbo semi-dry transfer system (Bio-Rad) according to the manufacturer’s instructions. The membranes were stained with Ponceau Red, after which they were incubated for 1 h at room temperature (RT) in a blocking solution of 1 × TBS (Tris base, NaCl) containing 0.1% Tween-20 and 5% fat-free milk to prevent non-specific binding.

The membranes were then incubated for 1 hour at RT with the following primary antibodies: αHA-HRP (Roche, 12013819001, diluted 1:5,000), α$H^+$-ATPase (Girardin et al. 2019) (diluted 1:20,000), and subsequently after washing the membrane for one hour at RT with the secondary antibody αRabbit-HRP (Millipore, 12-348, diluted 1:20,000). After incubation, the membrane was washed with 1x TBS whereafter HRP activity was measured using the Clarity Western ECL substrate (Bio-Rad) and visualized using the ChemiDoc imager (Bio-Rad). This procedure allows the bioluminscent detection of HA-tagged NSP1, NSP2, NIN and NINΔ proteins.
